# G×E-REML: Modelling quantitative gene-environment interactions with multiple moderators in unrelated individuals

**DOI:** 10.64898/2026.12.15.774150

**Authors:** Eric A.W. Slob, Ronald de Vlaming, Sjoerd van Alten, Rasool Tahmasbi, Matthew C. Keller, Cornelius A. Rietveld

## Abstract

Gene-environment (G×E) interactions arise when genetic influences on a trait depend on the environmental context. Quantitative G×E research focuses specifically on environmental heterogeneity in additive genetic variance, either in absolute terms or relative to total phenotypic variance (heritability). However, estimating quantitative G×E models using genome-wide SNP data from unrelated individuals is computationally challenging because of nonlinear constraints. We introduce G×E-REML, a computationally efficient framework combining Haseman-Elston regression with restricted maximum likelihood through a One-Step Efficient estimation procedure, avoiding costly likelihood iterations. The framework jointly models genetic and environmental variance moderation, enabling nested tests of equal heritability across environments. Importantly, G×E-REML simultaneously accommodates multiple, potentially interacting moderators, allowing the assessment of their joint and independent contributions to genetic and environmental variance heterogeneity. Using data from the LifeLines Cohort Study, we test the Scarr-Rowe hypothesis for cognitive ability measures and examine age-related variation in the heritability of BMI.

## Introduction

The magnitude and composition of genetic influences on human traits can vary across environmental conditions.^1,2^ Two conceptually distinct forms of such gene-environment (G×E) interaction are particularly important. Qualitative G×E occurs when the relative effects of genetic variants differ across environments, so that the genetic correlation for the same trait across environmental contexts is below unity. Quantitative G×E, by contrast, occurs when genetic differences are amplified or attenuated across environments, such that the magnitude of additive genetic variance changes with the environment. Under pure quantitative G×E, environmental influences rescale genetic effects uniformly across the genome. The distinction is important because many prominent hypotheses in the behavioural sciences concern the magnitude rather than the composition of genetic differences. The Scarr-Rowe hypothesis, for example, asks whether socioeconomic circumstances amplify or suppress genetic variation in cognitive ability.^3,4^ Distinguishing between these forms of G×E also matters for policy: qualitative G×E may, in principle, motivate interventions targeted at individuals with particular genetic propensities, whereas quantitative G×E speaks more directly to whether broadly applied environmental interventions amplify or attenuate genetic differences across the population.

Both forms of G×E have long been studied using twins and other close relatives. Classical family-based models infer genetic effects from differences in expected genetic relatedness between relatives, and extensions of these models allow genetic covariance or variance components to differ across environments. In particular, biometric moderation models allow additive-genetic and environmental variance components to change continuously with a measured moderator.^2,5^ This approach has generated a large literature on quantitative G×E in cognitive ability, psychopathology, substance use and other behavioural traits. The study by Turkheimer *et al*.,^3^ which reported substantially lower additive genetic variance in cognitive ability among children from lower-socioeconomic-status families, is perhaps its best-known application. Subsequent studies have produced heterogeneous results, including findings of socioeconomic moderation of environmental rather than genetic variance,^6^ an absence of heritability moderation^7^, and substantial differences across countries.^4^

The increasing availability of genome-wide genetic data makes GREML a particularly powerful approach to studying G×E. Whereas family-based models infer latent genetic variance from patterns of resemblance among relatives, genomic restricted maximum likelihood (GREML) uses measured genome-wide genetic similarity to estimate the phenotypic variance tagged by SNPs in samples of nominally unrelated individuals.^8,9^ The two designs therefore estimate related but distinct genetic variance components and rely on different identifying assumptions. In particular, analysing nominally unrelated individuals substantially reduces the overlap between genetic relatedness and shared family environments that complicates inference in family-based designs.

Measured genomic similarity also offers flexibility that classical twin and family models lack: the genomic-relatedness matrix (GRM) can be constructed from selected subsets of variants, defined, for example, by genomic region^10^, allele frequency^11^ or functional annotation^12^. In G×E models, this flexibility allows researchers to investigate environmental moderation of genetic variance tagged by particular sets of variants, extending the analysis beyond an aggregate genetic component. The growing availability of whole-genome sequencing further expands this scope by enabling GRMs to incorporate rare variants that are poorly captured by conventional genotyping arrays, which can account for substantial additional genetic variance.^13,14^

Extensions of GREML and related mixed-model approaches have increasingly incorporated G×E. Robinson *et al*.^15^, for example, estimated genetic variance and genetic correlations across groups defined by age and lifestyle factors, although such stratification involves arbitrary thresholds and may reduce statistical power compared with continuous moderation models. Moreover, differences in heritability across groups do not, by themselves, reveal whether genetic or environmental variance drives these differences. Subsequent reaction-norm models allowed genome-wide genetic variance to vary continuously with measured covariates and explicitly addressed genotype-covariate correlation.^16^ Other approaches include GxEMM, which provides a general mixed-model framework for context-specific polygenic effects^17^, and Bayesian whole-genome regression approaches such as LEMMA.^18^ More recently, PIGEON introduced a variance-component framework for polygenic G×E estimation using GWAS and genome-wide interaction summary statistics.^19^

Despite these advances, important challenges remain. Methods based on GWAS summary statistics can leverage large external samples, but their applicability depends on the availability of suitable summary statistics for the environmental exposures of interest. Such exposures are often specific to a particular cohort, developmental period or institutional setting, and their definitions and measurement may not align across studies. Individual-level approaches, including GREML-based G×E models, offer greater flexibility in this respect, as they can directly incorporate the environmental measures available in the study sample without requiring corresponding external interaction summary statistics. However, this flexibility comes with its own challenges, particularly when researchers wish to examine how genetic variance changes as a function of multiple, potentially interacting environmental moderators.

Reaction-norm models provide a general framework for studying such variance moderation by introducing random genetic intercepts and slopes.^16^ This allows both the magnitude of genetic variance and the genetic correlation across environments to vary, thereby accommodating quantitative G×E, involving changes in the magnitude of genetic effects, as well as qualitative G×E, involving changes in their relative contributions across environments. However, this generality comes at the cost of a rapidly expanding covariance structure. The number of variance and covariance parameters increases quadratically with the number of moderators, and interactions between moderators further compound this complexity (exponentially, if all interactions are modelled). Yet, in many behavioural-genetic applications, the primary interest lies specifically in quantitative G×E. That is, in how the magnitude of additive genetic variance changes across one or more measured environments. For this purpose, the flexibility of an unrestricted reaction-norm model may be unnecessary, while its computational demands can become prohibitive.

Here, we introduce G×E-REML, a parsimonious and computationally efficient framework specifically designed to estimate quantitative G×E with multiple, potentially interacting moderators. Rather than allowing the underlying genetic effects to vary freely across environments, G×E-REML models a common genetic effect that is rescaled as a function of measured moderators. It can thus be viewed as a rank-one restriction of a reaction-norm model, in which the random genetic intercept and slopes are constrained to be proportional to the same underlying genetic effect. This scale-based representation builds on earlier work by Tahmasbi *et al*.^20^ in which they proposed a framework for modelling variance moderation using maximum likelihood estimation. G×E-REML extends this approach to multiple, potentially interacting moderators, directly parameterizing both genetic and environmental variance within a unified framework. The rank-one restriction substantially reduces the number of parameters required to characterize genetic variance moderation, even when multiple moderators and their interactions are considered.

The ability to accommodate multiple moderators is important not only for studying more complex environmental influences, but also for addressing potential confounding in variance-moderation analyses. As established in the literature on regression-based interactions, including covariates as main effects does not eliminate their confounding influence on estimated interaction effects.^21,22^ A similar concern arises in variance-component models: if a covariate is correlated with the environmental moderator of interest and independently influences genetic or environmental variance, its effect may be incorrectly attributed to the moderator. Adjusting for such covariates in the mean model alone does not address this problem. By allowing additional covariates, such as age, sex and genetic ancestry principal components, to enter the genetic and environmental variance functions, G×E-REML enables researchers to estimate variance moderation conditional on other measured sources of heterogeneity.

Although Tahmasbi *et al*.^20^ considered only a single moderator, their reliance on conventional constrained maximum-likelihood estimation was already computationally demanding, limiting the practicality of the approach for routine applications. Extending this estimation strategy to multiple, potentially interacting moderators would further exacerbate these computational challenges. To overcome this limitation, G×E-REML combines Haseman-Elston regression with maximum likelihood estimation through a One-Step Efficient estimation framework. This approach substantially reduces computational demands while maintaining a valid covariance structure. Together, its parsimonious representation of variance moderation, ability to accommodate multiple moderators, and computationally efficient estimation procedure provide a practical framework for investigating quantitative G×E while accounting for other measured determinants of genetic and environmental variance.

Figure 1 summarizes the intuition behind G×E-REML: each individual’s genetic and environmental scales are linear functions of multiple moderators, with separate coefficients allowing each moderator to contribute differently to the two scales. Squaring these scales yields the corresponding genetic and environmental variances, allowing variances to change nonlinearly with the moderators. Genetic covariances between individuals depend on their genomic relatedness and the product of their genetic scales. Environmental residuals are assumed to be uncorrelated across individuals, although their variances can differ as a function of the moderators. Each individual’s total phenotypic variance is the sum of their genetic and environmental variance components.

**Figure 1.**
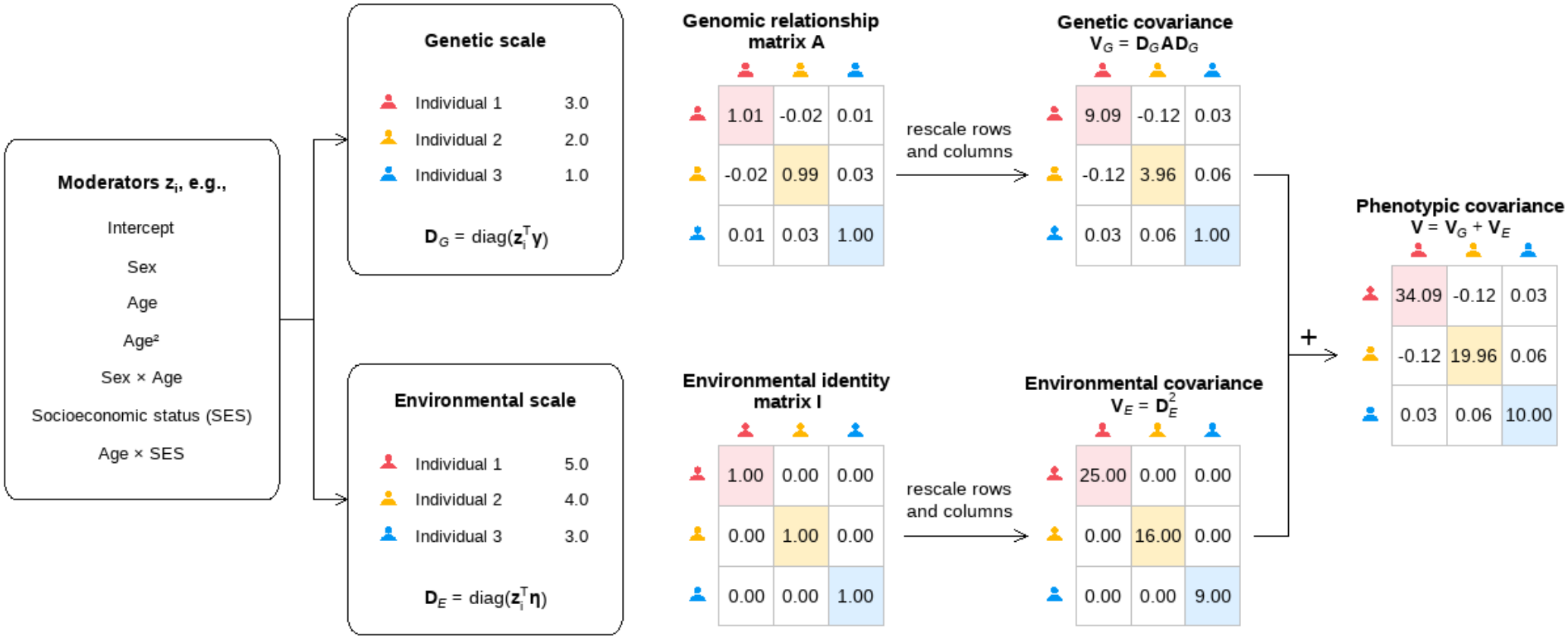
The G×E-REML model with multiple moderators. For each individual, a vector of moderator terms **z**_*i*_, which may include distinct, nonlinear, and interacting moderators, and effects **γ** (resp. **η**) determines an individual’s score on the genetic (resp. environmental) scale. The genetic scale rescales the rows and columns of the Genomic Relationship Matrix (GRM) **A**, producing **V**_*G*_ = **D**_*G*_**AD**_*G*_, whereas the environmental scale produces 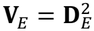. Their sum, **V** = **V**_*G*_ + **V**_*E*_, is the model-implied phenotypic covariance matrix. The numbers provide a stylized example for three individuals.

We apply G×E-REML in the Lifelines Cohort Study^23^, examining cognitive ability through two complementary measures^24^: directly assessed cognitive performance and educational attainment (EA), an indirect proxy that also reflects non-cognitive influences. In line with the original Scarr-Rowe hypothesis^25,26,27^, we first examine whether genetic influences on these measures vary with parental socioeconomic background. We then broaden the analysis to investigate quantitative G×E across multiple moderators, considering both cognitive measures alongside body mass index (BMI).

## Results

Using simulations, Appendix B.5 shows that the estimation procedure developed for G×E-REML (i) recovers the underlying variance parameters with negligible bias, (ii) adequately controls type-I error at sufficiently large sample sizes, and (iii) achieves high statistical power to detect the moderation effects considered. Although the simulated moderation effects are relatively pronounced, the additional simulations in Appendix B.6 demonstrate that the One-Step Efficient estimator closely approximates fully iterated REML estimation results, both in terms of parameter estimates and likelihood values. These results show that the substantial computational gains of G×E-REML come at little cost to statistical efficiency.

To demonstrate the empirical scope of G×E-REML, we apply the method to genome-wide SNP data from the Lifelines Cohort Study. Although we use a standard genomic-relatedness matrix (GRM) that assumes homoscedastic per-SNP heritability, G×E-REML can also accommodate GRMs constructed under alternative assumptions about the distribution of genetic variance across SNPs, such as those underlying the LDAK model.^28,29^ We do not explore these alternatives here. For each application, we can estimate five models that impose different restrictions on the moderation of the genetic and environmental variance components (Table 1).

**Table 1.**
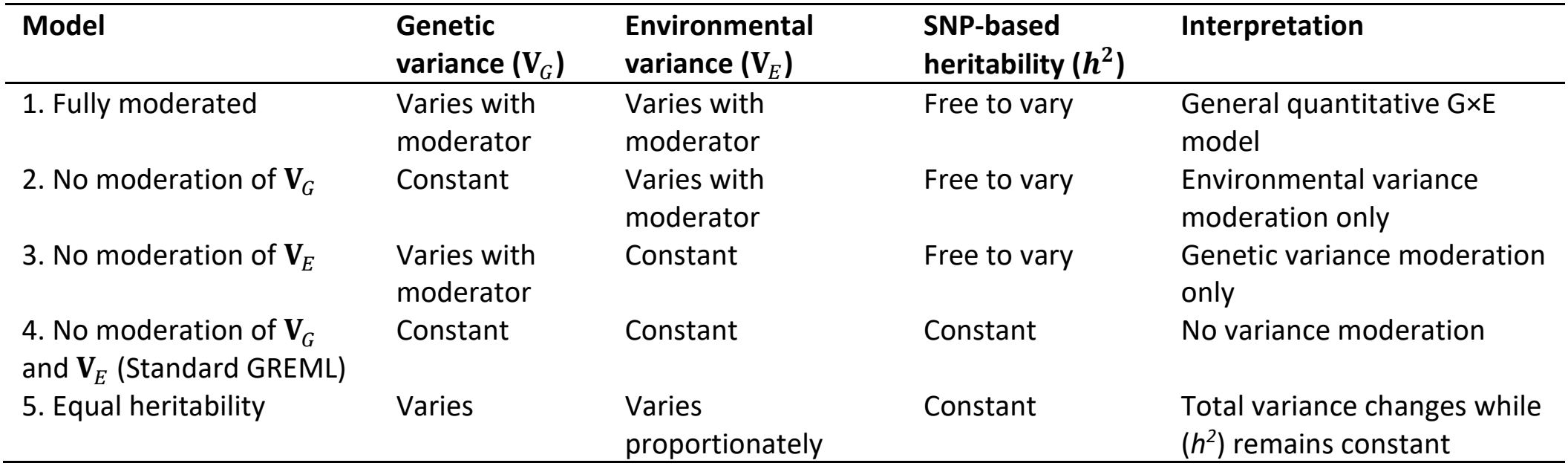
G×E-REML model specifications. The five models impose different restrictions on moderation of genetic variance (**V**_*G*_) and environmental variance (**V**_*E*_), ranging from the fully moderated model to standard GREML with constant variance components. The equal-heritability model allows both components to vary proportionately while constraining SNP heritability to remain constant.

| **Model** | **Genetic variance (V**<sub>*G*</sub>**)** | **Environmental variance (V**<sub>*E*</sub>**)** | **SNP-based heritability (*h*<sup>2</sup>)** | **Interpretation** |
|---|---|---|---|---|
| 1. Fully moderated | Varies with moderator | Varies with moderator | Free to vary | General quantitative G×E model |
| 2. No moderation of **V**<sub>*G*</sub> | Constant | Varies with moderator | Free to vary | Environmental variance moderation only |
| 3. No moderation of **V**<sub>*E*</sub> | Varies with moderator | Constant | Free to vary | Genetic variance moderation only |
| 4. No moderation of **V**<sub>*G*</sub> and **V**<sub>*E*</sub> (Standard GREML) | Constant | Constant | Constant | No variance moderation |
| 5. Equal heritability | Varies | Varies proportionately | Constant | Total variance changes while (*h*<sup>*2*</sup>) remains constant |

The fully moderated Model 1 allows both **V**_*G*_ and **V**_*E*_ to vary with the moderator. Models 2 and 3 constrain moderation of one variance component at a time, while Model 4 constrains both and therefore corresponds to the standard GREML model without quantitative G×E.^8^ Model 5 allows genetic and environmental variance to change, but constrains these changes to be proportional so that SNP heritability remains constant. The nested structure (Models 2-5 w.r.t. Model 1; Model 4 also w.r.t. Models 2-3 and 5) of these specifications allows us to distinguish moderation of genetic variance, environmental variance, total phenotypic variance, and heritability.

To showcase the flexibility of G×E-REML, we present a series of applications that progressively explore different forms of genetic and environmental variance moderation, revisiting questions from the literature. These applications examine cognitive ability, measured through both directly assessed cognitive performance and educational attainment (EA), and body mass index (BMI), providing a step-by-step illustration of the framework’s capabilities. Table 2 reports parameter estimates for each fitted model, heritability estimates at different moderator levels, and likelihood ratio tests (LRTs) comparing each model with restricted specifications that hold constant across moderator levels genetic variance alone (Model 2), or environmental variance alone (Model 3), or both genetic and environmental variances (Model 4), or heritability (Model 5). Figure 2 illustrates how the genetic and environmental variance components, and their shares of total phenotypic variance, vary across levels of the focal moderator in each application.

**Table 2.** Parameter estimates, heritability and tests of variance moderation across four applications of G×E-REML. Results are reported for the additive specification: **a**, cognitive performance by parental socioeconomic status (SES); **b**, educational attainment (EA) by parental SES; **c**, EA by year of birth and sex (and their interaction); and **d**, body mass index (BMI) by age, including both linear and quadratic age terms. Parental SES is measured by average parental years of education. SNP-based heritability is reported at selected moderator values. Likelihood ratio tests (LRTs) compare each fitted model with restricted specifications that hold constant across moderator levels genetic variance alone (Model 2), or environmental variance alone (Model 3), or both genetic and environmental variances (Model 4), or heritability (Model 5). Corresponding variance patterns are shown in Figure 2. Table S7 in Appendix C reports the estimated SNP heritabilities without moderation (Model 4).

| **a.** Cognitive performance |  |  | **b.** Educational attainment |  |  |
|---|---|---|---|---|---|
| *Moderation* | *γ (SE)* | *η (SE)* | *Moderation* | *γ (SE)* | *η (SE)* |
| Parental education | −0.481 | 0.140 | Parental education | −0.152 | −0.248 |
|  | (1.070) | (0.452) |  | (0.098) | (0.040) |
| *h<sup>2</sup> (SE) by parental education* |  |  | *h<sup>2</sup> (SE) by parental education* |  |  |
| 6 | 0.191 (0.110) |  | 6 | 0.171 (0.070) |  |
| 8.5 | 0.170 (0.064) |  | 8.5 | 0.160 (0.047) |  |
| 11 | 0.151 (0.035) |  | 11 | 0.146 (0.030) |  |
| 13.5 | 0.132 (0.049) |  | 13.5 | 0.129 (0.043) |  |
| 16 | 0.114 (0.081) |  | 16 | 0.107 (0.082) |  |
| *LRT* | χ<sup>2</sup> (df) | *P* | *LRT* | χ<sup>2</sup> (df) | *P* |
| Constant *V<sub>G</sub>* | 0.03 (1) | 0.869 | Constant *V<sub>G</sub>* | 6.15 (1) | 0.013 |
| Constant *V<sub>E</sub>* | 0.01 (1) | 0.915 | Constant *V<sub>E</sub>* | 88.57 (1) | <0.001 |
| No moderation | 0.20 (2) | 0.907 | No moderation | 446.86 (2) | <0.001 |
| Equal *h*<sup>2</sup> | 0.02 (1) | 0.875 | Equal *h*<sup>2</sup> | 1.67 (1) | 0.196 |
| *N* | 10,324 |  | *N* | 12,064 |  |
| **c.** Educational attainment |  |  | **d.** BMI |  |  |
| *Moderation* | *γ (SE)* | *η (SE)* | *Moderation* | *γ (SE)* | *η (SE)* |
| Birth year | −0.061 | −0.156 | Age | 1.811 | 0.466 |
|  | (0.103) | (0.054) |  | (0.553) | (0.327) |
| Male | −0.041 | 0.110 | (Age − 45)<sup>2</sup> | −2.271 | −0.352 |
|  | (0.081) | (0.039) |  | (0.520) | (0.291) |
| Birth year × male | 0.052 | −0.033 |  |  |  |
|  | (0.106) | (0.051) |  |  |  |
| *h<sup>2</sup> (SE) by birth year* |  |  | *h<sup>2</sup> (SE) by age* |  |  |
|  | *Women* | *Men* | 18 | 0.252 (0.103) |  |
| 1942 | 0.205 (0.081) | 0.112 (0.069) | 30 | 0.330 (0.039) |  |
| 1953 | 0.210 (0.055) | 0.132 (0.052) | 42 | 0.309 (0.029) |  |
| 1965 | 0.216 (0.034) | 0.159 (0.039) | 54 | 0.200 (0.031) |  |
| 1977 | 0.224 (0.053) | 0.193 (0.062) | 66 | 0.036 (0.023) |  |
| 1988 | 0.232 (0.097) | 0.231 (0.113) |  |  |  |
| *LRT* | χ<sup>2</sup> (df) | *P* | *LRT* | χ<sup>2</sup> (df) | *P* |
| Constant *V<sub>G</sub>* | 0.62 (3) | 0.891 | Constant *V<sub>G</sub>* | 22.96 (2) | <0.001 |
| Constant *V<sub>E</sub>* | 27.73 (3) | <0.001 | Constant *V<sub>E</sub>* | 6.48 (2) | 0.039 |
| No moderation | 237.77 (6) | <0.001 | No moderation | 86.96 (4) | <0.001 |
| Equal *h*<sup>2</sup> | 1.26 (3) | 0.738 | Equal *h*<sup>2</sup> | 18.90 (2) | <0.001 |
| *N* | 16,414 |  | *N* | 16,552 |  |

*Notes:* SE = standard error; LRT = likelihood-ratio test; df = degrees of freedom; *N* = sample size.

**Figure 2.**
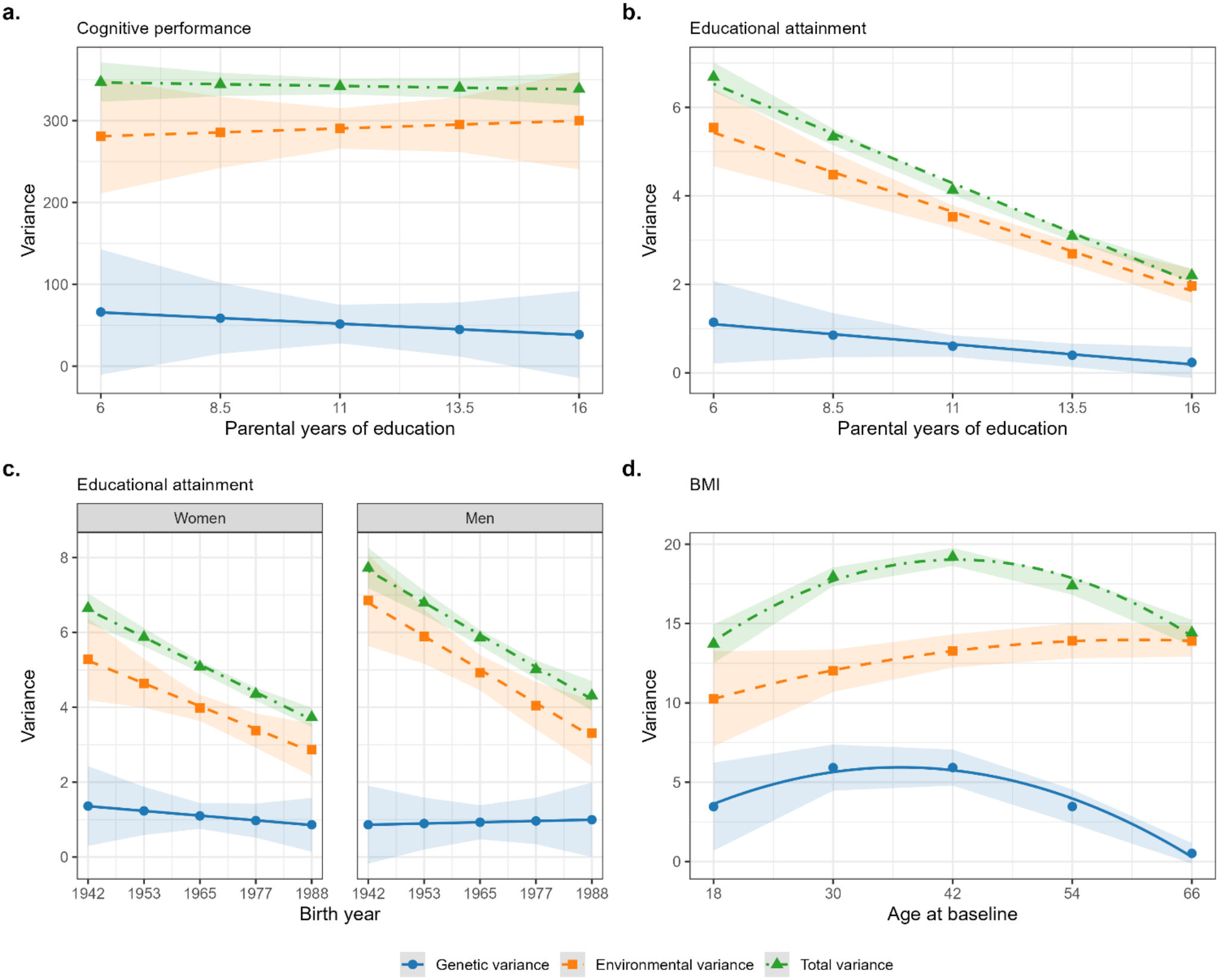
Genetic, environmental and total phenotypic variance across four applications of G×E-REML. Panels show estimated variances under the additive specification: **a**, cognitive performance by parental socioeconomic status (SES); **b**, educational attainment (EA) by parental SES; **c**, EA by year of birth and sex (and their interaction); and **d**, body mass index (BMI) by age, including both linear and quadratic age terms. Parental SES is measured by average parental years of education. Total phenotypic variance is the sum of the genetic and environmental variance components. Corresponding SNP-based heritability estimates are reported in Table 2.

We begin by testing the Scarr-Rowe hypothesis using the two measures of cognitive ability. Specifically, we examine whether genetic variance increases with parental socioeconomic status (SES), measured by average parental years of education.^3,27^ Neither measure provides support for the Scarr-Rowe hypothesis. For directly assessed cognitive performance, the estimated genetic variance decreases with parental education, but there is no statistically significant evidence of genetic moderation (*P* = 0.869; Figure 2, panel A). For EA, we reject the null hypothesis of no genetic or environmental variance moderation (*P* < 0.001), primarily reflecting environmental variance moderation, although genetic moderation was also statistically significant (*P* = 0.013; Figure 2, panel B). The genetic variance moderation was offset by a proportional change in environmental variance moderation, such that *h*^*2*^ was not significantly moderated (*P* = 0.196). The observed pattern that the genetic share of phenotypic variance decreases with parental SES is more consistent with the compensatory advantage hypothesis, instead of the Scarr-Rowe hypothesis. This compensatory advantage hypothesis proposes that advantaged parents can buffer the consequences of characteristics or circumstances that would otherwise hinder their children’s educational attainment.^30^ Such compensation could weaken the relationship between genetic propensities and educational outcomes among children from higher-SES families. Our findings are consistent with this interpretation, although variance moderation alone does not establish the underlying compensatory mechanisms.

We next examine whether the heritability of educational attainment varies jointly with sex and year of birth (and their interaction), illustrating G×E-REML’s ability to accommodate multiple moderators (Figure 2, panel C). We find substantial variance moderation, particularly by year of birth among men (*P* < 0.001). This pattern is primarily driven by changes in environmental variance, with no evidence of genetic variance moderation (*P* = 0.891). As environmental variance declines across successive birth cohorts, estimated heritability increases substantially, from 0.112 for men born in 1942 to 0.231 for men born in 1988. Because later-born participants were younger at assessment, this pattern may also reflect age differences. The joint test provides no evidence that heritability varies with sex or year of birth (Table 2, panel C; *P* = 0.738). Finally, we examine whether genetic contributions to variation in BMI differ across age. By including both age and age squared as moderators, this application illustrates G×E-REML’s ability to accommodate non-linear moderation. Estimated heritability follows an inverted U-shaped pattern, peaking at age 33 and declining thereafter. At age 66, the heritability of BMI (0.036) is approximately one tenth of that at age 30 (0.33). Environmental variance, by contrast, increases approximately linearly with age. To assess whether these results were sensitive to the non-normality of BMI, we re-estimated the model using log-transformed BMI and obtained similar patterns of heritability moderation (Figure S6).

We conduct three sets of additional analyses to further examine the results in Figure 2a-d and illustrate different features of G×E-REML. First, we compare our continuous variance-moderation estimates with those obtained using a more traditional approach in behavioural genetics, in which genetic and environmental variances are estimated separately across groups defined by the moderator.^27^ We compare estimates from binned REML analyses with those from G×E-REML to assess whether similar moderation patterns emerge and to illustrate the advantages of modelling genetic and environmental variances directly as continuous functions of the moderator. The results show that the traditional binned REML approach yields notably less precise estimates (Figure 3). Moreover, point estimates sometimes differ substantially between the two approaches. This may partly reflect the sensitivity of the genetic and environmental variance estimates to the choice of bin boundaries, which complicates the interpretation of differences in heritability across bins. Nevertheless, for BMI at older ages, the estimates from binned REML appear to align more closely with those reported by Silventoinen *et al*.^31^

**Figure 3.**
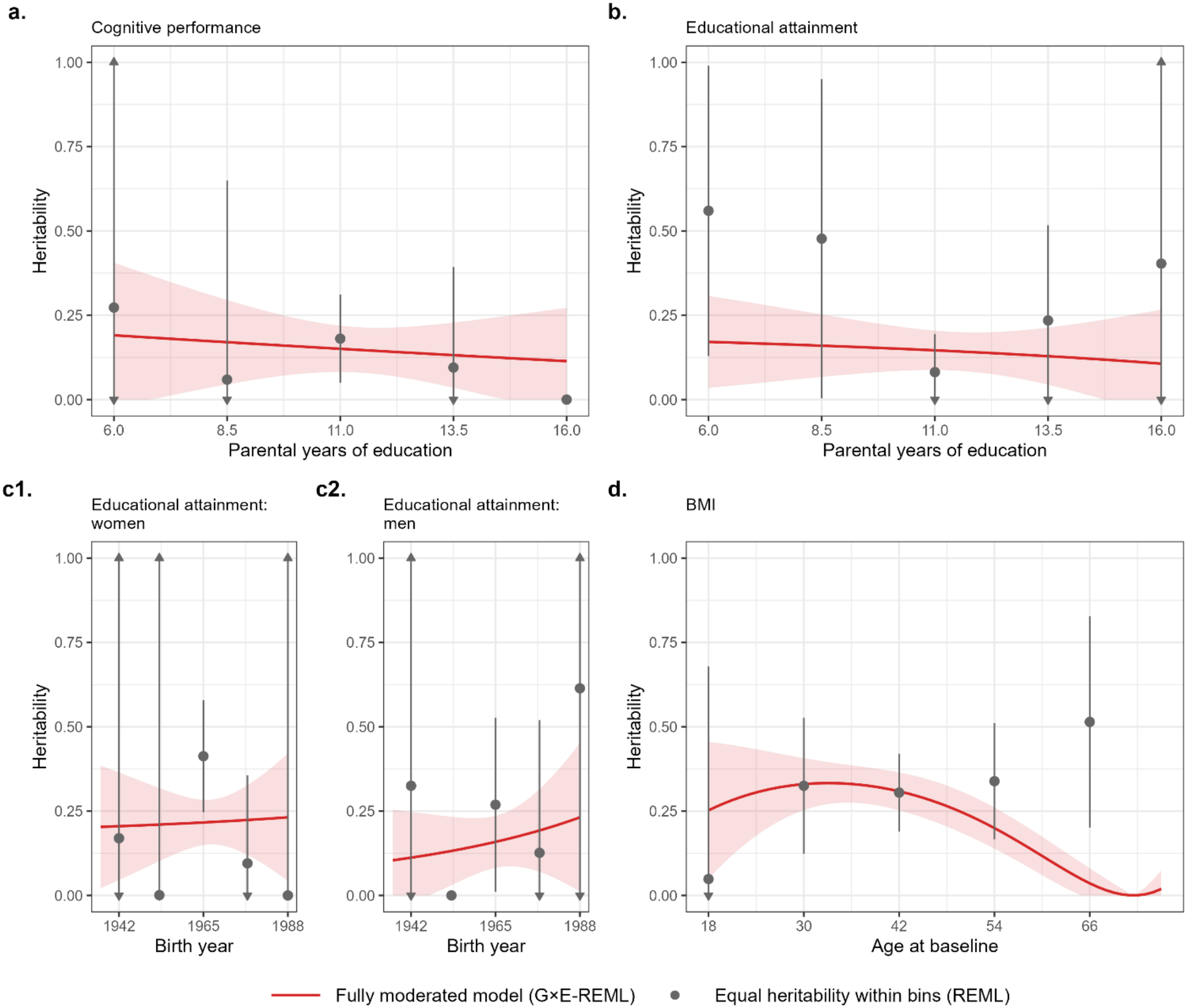
Heritability estimates from the fully moderated G×E-REML model and binned analyses. Red lines show SNP heritability implied by the fully moderated model (Model 1 in Table 2) across the range of the focal moderator, with pointwise 95% confidence bands obtained using the delta method. Grey points show SNP heritability estimated separately within five bins of the focal moderator using G×E-REML’s Model 4 (no moderation of *V*_*G*_ or *V*_*GE*_). The results of Model 4 are equivalent to those obtained in a “traditional” REML approach^8^ within a binned subsample. Each equal heritability estimate is plotted at the mean moderator value within each bin, with 95% confidence intervals. Confidence bands and intervals are truncated to the admissible range [0,1], with triangles indicating truncated endpoints. Any negative heritability estimates (which may arise from the numerical optimization procedure) were set to zero. **a**, Cognitive performance and **b**, educational attainment (EA) by parental years of education; **c**, EA by year of birth for women (**c1**) and men (**c2**); **d**, body mass index (BMI) by age.

Second, we extend our baseline specifications by allowing additional covariates (sex, age, and the first two genetic principal components, where applicable) to moderate both genetic and environmental variance alongside the focal moderator(s). These analyses further illustrate the practical value of G×E-REML’s ability to accommodate multiple moderators simultaneously. Importantly, they also address the methodological concern in variance-moderation analyses that covariates included in the mean model may themselves moderate genetic or environmental variance. If these covariates are correlated with the focal moderator, failing to account for their moderating effects may lead to the erroneous attribution of variance moderation to the focal moderator. This is analogous to the problem of insufficient covariate adjustment in regression-based interaction models.^21,22^ We find that the patterns in Figure 2a-d generally persist after including the additional moderators (Table 3 and Figure S7-10). Differences in the variance shares of cognitive performance across levels of parental education become more pronounced when age, sex, and the first two principal components (PCs) are included as additional potential moderators. For EA, the direction of moderation of the variance components remains consistent with the results in Table 2, although the implied heritability no longer declines with parental education. The moderation patterns for EA by year of birth and sex, and for BMI by a quadratic function of age, remain largely unchanged when these additional moderators are included.

**Table 3.** G×E-REML results with additional moderators. Results are reported for the additive specification (as in Table 2), based on the model with the most extensive set of moderators for each application (see Figure S7-10 for their step-wise inclusion): age, sex and the first two genetic principal components (PC1, PC2) in **a** and **b**; PC1 and PC2 in **c**; sex, PC1 and PC2 in **d**. Heritability is evaluated with all other moderators at their mean (in **c** for women and men separately). Each LRT tests the corresponding restriction jointly across all moderators.

| **a.** Cognitive performance |  |  | **b.** Educational attainment |  |  |
|---|---|---|---|---|---|
| *Moderation* | *γ (SE)* | *η (SE)* | *Moderation* | *γ (SE)* | *η (SE)* |
| Parental education | −1.503 | 0.582 | Parental education | −0.080 | −0.233 |
|  | (0.766) | (0.330) |  | (0.096) | (0.042) |
| Age | 0.695 | −0.128 | Age | 0.055 | 0.079 |
|  | (0.820) | (0.314) |  | (0.096) | (0.041) |
| Male | 1.123 | −0.106 | Male | 0.052 | 0.091 |
|  | (0.789) | (0.362) |  | (0.094) | (0.040) |
| PC1 | 0.737 | −0.200 | PC1 | −0.115 | 0.043 |
|  | (0.724) | (0.315) |  | (0.088) | (0.038) |
| PC2 | 0.323 | −0.179 | PC2 | −0.015 | −0.022 |
|  | (0.736) | (0.320) |  | (0.094) | (0.039) |
| *h<sup>2</sup> (SE) by parental education* |  |  | *h<sup>2</sup> (SE) by parental education* |  |  |
| 6 | 0.291 (0.094) |  | 6 | 0.139 (0.065) |  |
| 8.5 | 0.217 (0.057) |  | 8.5 | 0.143 (0.045) |  |
| 11 | 0.150 (0.035) |  | 11 | 0.148 (0.030) |  |
| 13.5 | 0.093 (0.036) |  | 13.5 | 0.154 (0.047) |  |
| 16 | 0.049 (0.041) |  | 16 | 0.162 (0.094) |  |
| *LRT* | χ<sup>2</sup> (df) | *P* | *LRT* | χ<sup>2</sup> (df) | *P* |
| Constant *V<sub>G</sub>* | 4.03 (5) | 0.545 | Constant *V<sub>G</sub>* | 2.16 (5) | 0.827 |
| Constant *V<sub>E</sub>* | 3.14 (5) | 0.678 | Constant *V<sub>E</sub>* | 99.50 (5) | <0.001 |
| No moderation | 10.96 (10) | 0.360 | No moderation | 560.71 (10) | <0.001 |
| Equal *h*<sup>2</sup> | 3.84 (5) | 0.573 | Equal *h*<sup>2</sup> | −3.10 (5)† | 1.000 |
| *N* | 10,324 |  | *N* | 12,064 |  |
| **c.** Educational attainment |  |  | **d.** BMI |  |  |
| *Moderation* | *γ (SE)* | *η (SE)* | *Moderation* | *γ (SE)* | *η (SE)* |
| Birth year | −0.055 | −0.157 | Age | 1.603 | 0.418 |
|  | (0.083) | (0.044) |  | (0.535) | (0.320) |
| Male | −0.042 | 0.113 | Age<sup>2</sup> | −2.014 | −0.299 |
|  | (0.066) | (0.032) |  | (0.505) | (0.285) |
| Birth year × male | 0.042 | −0.028 | Male | −0.226 | −0.523 |
|  | (0.088) | (0.042) |  | (0.092) | (0.054) |
| PC1 | −0.246 | 0.069 | PC1 | −0.128 | −0.060 |
|  | (0.057) | (0.030) |  | (0.090) | (0.052) |
| PC2 | −0.028 | −0.023 | PC2 | −0.045 | −0.035 |
|  | (0.065) | (0.033) |  | (0.093) | (0.054) |
| *h<sup>2</sup> (SE) by birth year* |  |  | *h<sup>2</sup> (SE) by age* |  |  |
|  | *Women* | *Men* | 18 | 0.263 (0.101) |  |
| 1942 | 0.204 (0.068) | 0.117 (0.061) | 30 | 0.330 (0.039) |  |
| 1953 | 0.211 (0.047) | 0.135 (0.045) | 42 | 0.308 (0.028) |  |
| 1965 | 0.220 (0.031) | 0.160 (0.034) | 54 | 0.208 (0.031) |  |
| 1977 | 0.230 (0.045) | 0.190 (0.053) | 66 | 0.052 (0.027) |  |
| 1988 | 0.241 (0.080) | 0.224 (0.094) |  |  |  |
| *LRT* | χ<sup>2</sup> (df) | *P* | *LRT* | χ<sup>2</sup> (df) | *P* |
| Constant *V<sub>G</sub>* | 11.41 (5) | 0.044 | Constant *V<sub>G</sub>* | 21.25 (5) | <0.001 |
| Constant *V<sub>E</sub>* | 36.96 (5) | <0.001 | Constant *V<sub>E</sub>* | 70.78 (5) | <0.001 |
| No moderation | 263.84 (10) | <0.001 | No moderation | 745.85 (10) | <0.001 |
| Equal *h*<sup>2</sup> | 11.13 (5) | 0.049 | Equal *h*<sup>2</sup> | 13.56 (5) | 0.019 |
| *N* | 16,414 |  | *N* | 16,552 |  |

*Notes:* SE = standard error; LRT = likelihood-ratio test; df = degrees of freedom; *N* = sample size. Models 2 and 5 are nested within Model 1 and should therefore yield likelihood values no greater than that of Model 1; Exceptions to this ordering (†) may arise from the numerical optimization procedure and can typically be resolved by using the fully iterated REML estimation option available in the G×E-REML software.

Third, we estimate a multiplicative specification of G×E-REML. This alternative specification guarantees strictly positive scale factors over the full moderator range and can therefore be preferable when a linear scale function approaches or crosses zero (Methods). The two specifications differ in the functional form they impose on the variance components: the additive specification models absolute changes in their scale factors, whereas the multiplicative specification models proportional changes. These differences in functional form may affect the estimated relative rates of change in genetic and environmental variance and, consequently, the implied moderation of heritability. Although the main moderation patterns remain broadly similar, the direction of the estimated heritability moderation by parental education for educational attainment reverses under the multiplicative specification (Table S8 and Figure S11), consistent with the pattern observed when including additional potential moderators. Moreover, a comparison of the log-likelihood values (Table S9) indicates that the multiplicative specification provides a better fit to the educational attainment data than the additive specification (the log-likelihood values can be compared directly because both models have the same number of parameters; otherwise, information criteria such as AIC or BIC can be used). Neither specification, however, provides statistically significant evidence of heritability moderation by parental education. This sensitivity underscores the importance of assessing the robustness of estimated moderation patterns to alternative functional forms, particularly when the moderators have asymmetric or discrete distributions.

## Discussion

We introduced G×E-REML as a computationally efficient framework for estimating quantitative G×E in unrelated individuals using genome-wide SNP data. The simulations provided in Appendix B show that the estimation procedure recovers the underlying variance parameters with negligible bias and controls type-I error appropriately. Depending on the extent of moderation, G×E-REML analyses can have adequate statistical power in sample sizes typical of contemporary genotyped samples. Appendix B.7 provides a procedure that can be used to assess statistical power in specific empirical settings. The simulations also show why explicitly modelling variance moderation matters. When genetic or environmental variance changes across a moderator, imposing the standard GREML assumption of constant variance components can distort estimates of SNP heritability. G×E-REML therefore extends the conventional GREML framework by allowing the constancy of genetic variance, environmental variance, and heritability to be tested rather than assumed. The method also accommodates multiple, potentially interacting moderators and is available as an open-source Python-based command-line tool.

An important feature of G×E-REML is that it separates changes in genetic and environmental variance from changes in heritability. Heritability is a ratio and may therefore change because of genetic variance changes, environmental variance changes, or both. Conversely, substantial moderation of both variance components can occur while heritability remains approximately constant if they change proportionately. The five-model framework afforded by the command-line tool and used in our empirical applications makes these possibilities directly testable by comparing a fully moderated model against four restricted models that constrain genetic moderation, environmental moderation, moderation of both these variance components, or moderation of heritability. This distinction is well established in classical biometric moderation models, which allow genetic and environmental variance components to vary separately across environments^2^, and is also central to influential tests of the Scarr-Rowe hypothesis.^3,27^ G×E-REML brings this variance-component perspective to SNP-based GREML in unrelated individuals and provides explicit tests of whether observed moderation reflects changes in genetic variance, environmental variance, or proportional changes in both that leave heritability constant.

Our empirical analyses of cognitive performance and educational attainment illustrate this point. Although the additive specification yields similar estimated patterns of heritability across levels of parental education for the two traits, the underlying patterns of genetic and environmental variance moderation differ markedly (Figure 2). This illustrates how a focus on heritability alone can obscure differences in the moderation of its constituent variance components. For educational attainment, the direction of the estimated heritability moderation is also sensitive to the inclusion of additional moderators and the functional form imposed on the variance components: heritability decreases with parental education under the baseline additive specification but increases when additional moderators are included and under the multiplicative specification. Notably, the directions of genetic and environmental variance moderation remain consistent across these specifications, but differences in their estimated relative rates of change give rise to opposite patterns of heritability moderation. This further illustrates the value of disentangling genetic and environmental variance moderation, as substantive conclusions about the moderation of the underlying variance components may be robust even when the implied pattern of heritability is not. Importantly, none of the specifications yields statistically significant evidence of heritability moderation by parental education. Our findings therefore provide no compelling evidence in favour of either the classical Scarr-Rowe hypothesis or the opposing compensatory advantage hypothesis.^30^ This is broadly consistent with the meta-analysis by Tucker-Drob and Bates^4^, who found evidence of stronger genetic influences on cognitive ability under socioeconomic advantage in US samples but little evidence of such moderation in Western European and Australian samples. More generally, our analyses highlight the importance of assessing the robustness of moderation patterns to both the inclusion of additional moderators and alternative functional forms.

A related literature has tested Scarr-Rowe-type hypotheses by interacting polygenic indices (PGIs) with socioeconomic circumstances. These studies have likewise produced mixed results. Positive PGI-by-SES interactions consistent with greater genetic expressivity under socioeconomic advantage have been reported in US samples^32^, whereas a recent study using Netherlands Twin Register data found little support for the Scarr-Rowe hypothesis across educational outcomes: interactions between family SES and PGIs for cognitive and non-cognitive skills were predominantly non-positive.^24^ While this study finds some support in favour of the compensatory advantage hypothesis, PGI-based evidence, however, is not directly equivalent to evidence on moderation of genetic variance. A PGI aggregates SNP effects estimated in a discovery GWAS, which typically estimates marginal genetic effects averaged over the environments represented in that sample. If phenotypic variance and SNP effects themselves vary with the environment, a PGI constructed from such marginal effects need not capture the relevant interaction effects and its interaction with an environment may depend on the environmental composition of the discovery GWAS.^33,34^

Moving beyond analyses of a single moderator, our educational attainment application also considers moderation by birth cohort and sex (and their interaction) jointly. We find no evidence that genetic variance differs across birth cohorts, whereas environmental variance significantly declines in more recent cohorts; sex additionally moderates the environmental variance component. These findings demonstrate that environmental variance can vary across birth cohorts even in the absence of detectable moderation of genetic variance. In principle, such moderation of environmental variance alone can give rise to differences in heritability across cohorts. They also demonstrate why constancy of either variance component across environments should be tested rather than assumed. This distinction is relevant to interpreting previous research on cohort differences in the heritability of educational attainment, which reports contrasting trends.^35,36^ Explicitly modelling both variance components helps establish whether such differences reflect changes in genetic variance, environmental variance, or both.

Similarly, our BMI application highlights the importance of jointly modelling genetic and environmental variance when examining age differences in heritability. Environmental variance increases approximately linearly with age, whereas genetic variance follows a non-linear pattern captured by including both age and age squared as moderators. Together, these changes yield an inverted U-shaped relationship between age and SNP-based heritability, which peaks at approximately age 33. This analysis complements previous research on age-dependent genetic contributions to BMI^15,31,37^ by explicitly distinguishing the genetic and environmental variance patterns underlying differences in heritability.

Taken together, our empirical applications illustrate that moderation of genetic and environmental variance need not coincide and that evidence of variance moderation need not translate into statistically significant evidence of heritability moderation. These findings underscore the value of explicitly modelling the constituent variance components rather than focusing exclusively on their ratio. In interpreting these variance components, however, it is important to recognize that G×E-REML addresses a specific aspect of the broader spectrum of gene-environment interplay. First, although the framework accommodates genetically influenced moderators, it does not explicitly disentangle gene-environment correlation from gene-environment interaction.^2,16^ The estimated moderation patterns characterize how variance components differ across observed environments but do not necessarily identify the causal effects of these environments. Second, G×E-REML is specifically designed to capture quantitative G×E, allowing the magnitude of genetic effects to vary across environments while assuming proportionality of SNP effects. To the extent that individual SNP effects vary non-proportionately across environments (qualitative G×E)^2,38^, genetic variation not captured by the imposed genetic covariance structure may partly be absorbed into the residual variance component. Qualitative G×E may also occur without changes in genetic variance and thus remain undetected by tests of quantitative G×E. Within this scope, G×E-REML provides a computationally efficient framework for characterizing variance moderation across multiple, potentially interacting moderators, complementing approaches that address other dimensions of gene–environment interplay.

Building on this framework, several methodological extensions could further broaden the scope of G×E-REML. Jointly modelling the phenotype and genetically influenced moderators, as in multivariate reaction norm models^16^, could help disentangle gene-environment correlation from variance moderation. Relaxing the proportionality assumption underlying the current genetic covariance structure could additionally allow genetic correlations across environments to depart from unity, thereby accommodating qualitative alongside quantitative G×E.^2,38^ An important methodological challenge for both extensions is to retain the computational tractability of G×E-REML, particularly when multiple moderators are considered simultaneously. Indeed, the relatively parsimonious covariance structure of G×E-REML is central to its ability to accommodate multiple, potentially interacting moderators in large genotyped samples. A further direction for future research is to extend G×E-REML to bivariate and, more generally, multivariate outcomes. A bivariate extension could allow not only the genetic and environmental variances of both traits, but also their genetic and environmental covariance to depend on one or more moderators. For example, the genetic correlation between cognitive ability and educational attainment may differ across institutional environments if policies such as compulsory schooling alter the extent to which genetically influenced differences in cognitive ability translate into educational outcomes. Multivariate GREML methods already provide computationally efficient and internally consistent estimation of genetic covariance structures across many phenotypes.^39,40^ Combining this multivariate perspective with the variance-moderation structure of G×E-REML would allow researchers to examine how environments shape not only trait-specific genetic and environmental variance but also the extent of shared genetic and environmental influences across traits.

## Methods

### Data

Lifelines is a multi-disciplinary prospective population-based cohort study examining in a three-generation design the health and health-related behaviours of 167,729 persons living in the North of the Netherlands. It employs a broad range of investigative procedures in assessing the biomedical, socio-demographic, behavioural, physical and psychological factors which contribute to the health and disease of the general population, with a special focus on multi-morbidity and complex genetics.^23^ General practitioners in the region recruited prospective participants between 2006 and 2013. Participants were invited to an assessment centre to complete a baseline questionnaire, provide blood samples and undergo physical and biomarker assessments. A subset of participants was genotyped using DNA extracted from these blood samples, with either the Illumina Global Screening Array (*N* = 15,400) or the Illumina CytoSNP array (*N* = 64,488). Follow-up assessments take place approximately every five years and include additional questionnaires and repeated measurements. The general Lifelines protocol was approved by the UMCG Medical ethical committee under number 2007/152. Our analyses use data from the first assessment wave and, for analyses involving parental years of education, the third assessment wave, when this variable was first collected.

To construct the Genetic Relationship Matrix (GRM), we used approximately 1.1 million HapMap3+ SNPs that were reliably measured on both arrays (MAF > 0.01, HWE *p*-value > 5×10^−6^, SNP missingness < 0.01). We constructed a genomic relationship matrix (GRM) using GCTA v1.95.1^9^. For each empirical application, we first restricted the GRM to participants with complete data on the phenotype, moderator(s) and covariates. We then excluded individuals to ensure that no pair of retained participants had a genomic relatedness greater than 0.025, yielding an analysis sample of nominally unrelated individuals. For each of the four analyses, we calculated the first ten principal components from the resulting GRM using GCTA’s --pca option and included them as additional covariates. Before estimation, we standardize all covariates and moderators to mean zero and unit variance within the final analysis sample for each application.

#### Application 1: Cognitive performance × parental education

As our first measure of cognitive ability, we use the number of unique patterns generated by participants in the Ruff Figural Fluency Test, administered in wave 3.^41^ In questionnaire 3a, participants also reported the highest educational qualification attained by each parent. We convert these qualifications into years of education following ISCED 2011 guidelines. Parental years of education is calculated as the mean of maternal and paternal years of education when both are available, or using the available parent’s education when only one is reported. Additional covariates include age, age squared, an indicator for male sex and an indicator for genotyping array. The final analysis sample comprises 10,324 nominally unrelated participants aged 18–65 years at wave 3.

#### Application 2: Educational attainment × parental education

Educational attainment in years is our second measure of cognitive ability. In questionnaire 3a, Lifelines participants reported their highest completed educational qualification, which we again converted into years of education following ISCED 2011 guidelines. When this information was missing, we used the first available report from questionnaires 3b, 2b, 2a or 1a, in that order, provided that the participant was at least 25 years old when reporting the qualification. Parental years of education serve as the moderator and is defined as described above for Application 1. Additional covariates include age at baseline, an indicator for male sex and an indicator for genotyping array. The final analysis sample comprises 12,064 nominally unrelated participants (no age restriction imposed).

#### Application 3: Educational attainment × birthyear × sex

We use the highest completed educational qualification reported at wave 1 and convert it into years of education using the ISCED 2011 coding mentioned before. We restrict the sample to participants aged 25 years or older at wave 1. When educational qualifications are missing at baseline, we use information from subsequent waves where available. Additional covariates include year of birth, an indicator for male sex, their interaction and an indicator for genotyping array. The final analysis sample comprises 16,414 nominally unrelated participants.

#### Application 4: BMI × age

We use body mass index (BMI) at the first assessment wave, calculated from measured weight and height, as the phenotype. We include baseline age and age squared as moderators to capture non-linear variance moderation.

Additional covariates include age, age squared, an indicator for male sex and an indicator for genotyping array. The final analysis sample comprises 16,552 nominally unrelated participants aged 18-75 years at baseline.

The distributions, descriptive statistics, and estimated overall SNP heritabilities (without considering moderation) of the outcomes we consider in the four applications are shown in Figure S5, Table S6 and Table S7.

### Statistical framework

We first consider the familiar case of a single moderator and then extend it to multiple moderators. Let

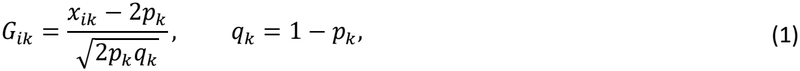

denote the standardized genotype, where *x*_*ik*_ ∈ {0,1,2} is the genotype of individual *i* for SNP *k* and *p*_*k*_ is the allele frequency of SNP *k*. Let **G** be the *N* × *m* matrix of standardized genotypes and **A** = *m*^−1^**GG**^⊤^ the genomic relationship matrix (GRM). The standardized additive genetic value of individual *i* is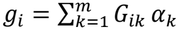, where the SNP effects are mutually independent with *α*_*k*_ *∼ N*(0,1/*m*).

With one standardized environmental moderator *M*_*i*_, the quantitative G×E model can be written as

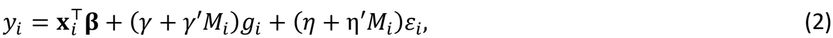

where **x**_*i*_ contains an intercept, the main effect of *M*_*i*_, and any other fixed-effect covariates, and *ε*_*i*_ *∼ N*(0,1) is independent of the SNP effects. The parameters *γ* and *η* describe the genetic and residual-environmental standard deviations when *M*_*i*_ = 0, whereas *γ*′ and *η*′ describe how these standard deviations change with the moderator. Consequently,

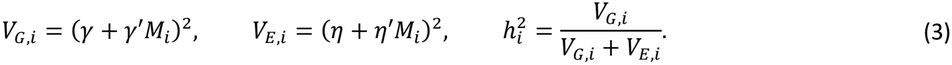

This formulation implies that if *γ*′ ≠ 0 genetic differences are amplified or attenuated across the moderator, while *η*′ ≠ 0 means that residual variation changes across the moderator. Although moderation is linear on the standard-deviation scale, the corresponding variance functions are curved because the scale terms are squared. This is the same basic parameterization used in biometric moderation models for twins (Purcell, 2002), but here *g*_*i*_ is inferred from genome-wide SNP similarity among unrelated individuals. Tahmasbi *et al*.^20^ introduced this model for unrelated individuals with SNP data in a study available only as a preprint, using a single moderator and maximum likelihood estimation. Here, we extend it to multiple, potentially interacting moderators and develop an estimation procedure that is fast enough for routine use.

The extension to multiple moderators is obtained by replacing each single-moderator scale function with a linear index. Let an intercept and *M* − 1 moderator terms be included in **z**_*i*_ = (1, *z*_*i*2_, …, *z*_*iM*_)^⊤^ and let **Z** stack these vectors across individuals. The columns of **Z** can contain distinct moderators, such as age and socioeconomic status (SES), as well as nonlinear terms or products, such as age squared or age-by-SES. We then write

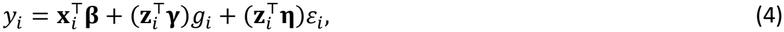

where **γ** and **η** are *M* × 1 vectors. Their first elements are the baseline genetic and environmental scale parameters; the remaining elements describe the contribution of each moderator term to the corresponding scale, conditional on the other terms. The one-moderator model is the special case **γ** = (*γ, γ*′)^⊤^ and **η** = (*η, η*′)^⊤^. For the general model, 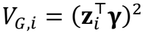 and 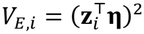. Thus, several moderators jointly determine an individual’s genetic and environmental variance, while product terms in **Z** allow the moderation attributable to one environment to depend on another. In matrix form,

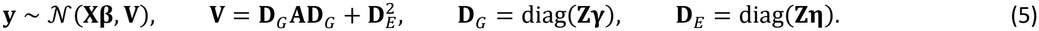

It follows that the genetic covariance between individuals *i* and *j* is 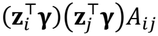, whereas the residual component contributes only to the diagonal. This also clarifies the constraint that distinguishes G**×**E-REML from simply entering several moderator-weighted GRMs in conventional GREML software (e.g., GCTA^9^). Expanding **D**_*G*_**AD**_*G*_ produces coefficients such as *γ*_*q*_*γ*_*r*_: these coefficients are products of the same underlying scale parameters and cannot be estimated independently. G**×**E-REML estimates **γ** directly and therefore preserves the covariance structure implied by quantitative G×E. For the environmental covariance, the same logic applies, except that residual effects are uncorrelated across individuals. Hence, 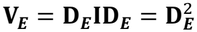 (with **I** as identity matrix), so that only the diagonal elements are non-zero. For individual *i*, the residual variance is 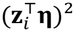. Expanding this expression produces terms of the form *η*_*q*_*η*_*r*_, with coefficients again being products of the same underlying scale parameters not possible to estimate independently. G**×**E-REML estimates **η** directly and thus preserves the covariance structure implied by quantitative G×E.

The five specifications in Table 1 are restrictions on these two scale functions. Model 1 leaves **γ** and **η** unrestricted. Model 2 sets all non-intercept elements of **γ** to zero, so genetic variance is constant but environmental variance may change. Model 3 applies the analogous restriction to **η**. Model 4 imposes both restrictions and reduces to standard GREML^8^, with constant genetic variance, environmental variance, and SNP-based heritability. Model 5 allows both variances to change while keeping heritability constant. This requires the two scale functions to be proportional, **η** = *s***γ** for a freely estimated scalar *s*, so that 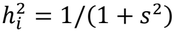 for every individual. With one moderator, this gives the familiar restriction *η*′ = *ηγ*′/*γ*; with multiple moderators, it requires the genetic and environmental scale coefficients to be proportional across every moderator term and imposes *M* − 1 restrictions.

Moderator terms included in **Z** are typically also included in **X**, so their associations with the phenotypic mean are separated from their moderation of the variance components. Moderators may be correlated, in which case their coefficients have the same ceteris paribus interpretation as coefficients in multiple regression. Strong multicollinearity can nevertheless reduce precision and, under perfect collinearity, prevents separate identification. We therefore recommend standardizing continuous moderators and using a parsimonious set of polynomial and interaction terms. The preferred specification can be evaluated using likelihood-ratio tests for nested restrictions (Models 2-5 w.r.t. Model 1; Model 4 also w.r.t. Models 2-3 and 5) and information criteria such as AIC or BIC for non-nested comparisons. Beyond these predefined model restrictions, likelihood-ratio tests can also be used to evaluate more targeted hypotheses, for example by constraining selected moderation parameters to zero to test whether a particular moderator affects genetic variance, environmental variance, or either variance component.

### Estimation

Direct REML estimation of Equation 2 (Model 1) is computationally demanding because every likelihood iteration requires the inversion and log-determinant of an *N* × *N* covariance matrix, an *O*(*N*^3^) operation. G×E-REML therefore uses a One-Step Efficient (OSE) estimation framework.^42^ In the first stage, a baseline Haseman–Elston (HEB) regression fits the standard, unmoderated covariance model 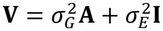 after partialing out the fixed effects. These estimates initialize the intercept elements of **γ** and **η**, while the remaining moderation coefficients are initially set to zero. Starting from these values, a complete Haseman–Elston (HEC) regression estimates the moderated model by nonlinear least squares, choosing **θ** so that the observed residualized cross-product **K**^⊤^**yy**^⊤^**K** approximates its model-implied counterpart **K**^⊤^**V**(**θ**)**K**, where **K** is an orthonormal basis for the left null space of **X**. Appendix A describes a computationally efficient optimization procedure that avoids explicit calculation of **K** (and the demanding calculation of **K**^⊤^**VK**). Gauss–Newton updates use analytical derivatives of **V**, with a simple line search to stabilize the iterations. The restrictions defining Models 2–4 are imposed during these updates, while Model 5 is handled through the proportional reparameterization **η** = *s***γ**.

The HE calculations exploit trace and Hadamard-product identities and orthonormal bases for the column space and left null space of **X**. Consequently, the gradient and approximate Hessian of the HEC objective can be evaluated in *O*(*N*^2^) time per iteration when the numbers of moderators and covariates are modest and fixed. HEC provides consistent, but not fully efficient, parameter estimates. Once it has converged, these estimates are used as the starting values for a single Newton step based on the REML gradient and average-information (AI) matrix. Under standard regularity conditions, this produces an OSE estimator that is asymptotically equivalent to fully iterated REML, while incurring the *O*(*N*^3^) cost of covariance-matrix inversion and log-determinant calculation only once per model. In simulations comparing HEC, OSE, and fully iterated average information REML (AI-REML), all three estimators appear to be approximately unbiased. HEC estimates show greater variability, whereas the sampling distributions of the OSE and fully iterated AI-REML estimates are nearly indistinguishable (Appendix B.6). After the OSE update, we recompute the AI matrix at the updated parameter estimates and use its inverse to obtain the estimated parameter variance–covariance matrix and corresponding standard errors. We use the REML log-likelihoods to test nested model restrictions via likelihood-ratio tests. Constrained updates are projected onto the relevant parameter space so that the final estimates continue to satisfy the imposed restrictions. Full derivations and implementation details are provided in Appendix A.

All models are implemented in the freely available Python-based command-line tool G×E-REML. Appendix B presents simulations demonstrating that G×E-REML (i) recovers the underlying variance parameters with negligible bias, (ii) appropriately controls the type I error rate, and (iii) achieves high statistical power to detect the moderation effects considered in a sample of 8,000 individuals. Appendix B.7 derives an approximation to the sampling variance of the moderation parameters, and hence to the power to detect G×E for specific empirical settings. Moreover, Appendix B.5 shows that a G×E-REML analysis in a sample of 8,000 individuals takes 40 seconds on a typical four-core laptop with 16GB of RAM. Using a machine with more memory, we fitted Model 1 to simulated data for 40,172 individuals in approximately 3.5 hours, using 123.1 GB of RAM. Tahmasbi *et al*.^20^ reported a runtime of 21.5 hours and memory usage of 167.4 GB for the same sample size. Although runtime comparisons depend on hardware, these results demonstrate the computational feasibility of our approach in larger samples.

We also derived and implemented a multiplicative (log-linear) parameterization in which the genetic and environmental scale functions are exponential functions of the moderators, i.e., where 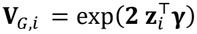 and 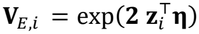. This alternative specification guarantees strictly positive scale factors over the full moderator range and can therefore be preferable when a linear scale function approaches or crosses zero. It also implies stronger curvature in the variance function and consequently gives relatively greater identifying information on the estimated curvature of the variance function to observations in the tails of the moderator distribution. The additive and multiplicative parameterizations therefore provide complementary ways of modelling quantitative G×E, with their relative suitability depending on the distributions of the phenotype and the moderators. This parameterization is further described in Appendix A. As the additive parameterization follows naturally from the statistical framework, the empirical analyses presented in the main text are based on it. Results obtained using the multiplicative parameterization are available in Appendix C.

## Data availability

Individual-level genotype and phenotype data are available by application via https://www.lifelines-biobank.com/. The authors declare that the results supporting the findings of this study are available within the paper and its supplementary files.

## Code availability

G×E-REML is available at https://github.com/eawslob/GxE-REML as a ready-to-use command-line tool. The GitHub page comes with a full tutorial on the usage of this tool. A G×E-REML analysis with two (correlated) moderators and their interaction, observed in a sample of 16,414 unrelated individuals (i.e. the dimensionality of the Educational attainment by year of birth and sex analysis reported in the main text), takes around 30 minutes on a four-core laptop with 32GB of RAM.

## Acknowledgements

The Lifelines initiative has been made possible by subsidy from the Dutch Ministry of Health, Welfare and Sport, the Dutch Ministry of Economic Affairs, the University Medical Center Groningen (UMCG), Groningen University and the Provinces in the North of the Netherlands (Drenthe, Friesland, Groningen). CAR gratefully acknowledges support from the European Research Council (946647 GEPSI) and from the Dutch Research Council (VI.VIDI.231E.001). SvA gratefully acknowledges support from the European Union’s Horizon 2020 research and innovation programme under the Marie Skłodowska-Curie grant agreement (ESSGN 101073237), the National Institute on Aging of the National Institutes of Health (R01AG078522, and R01AG079554), and the Dutch Research Council (VI.VIDI.231E.001). MCK acknowledges support from the National Institutes of Health (MH100141). The funders had no role in study design, data collection and analysis, decision to publish or preparation of the manuscript.

## Author contributions

EAWS, RdV, RT, and MCK developed the model. EAWS, RdV, SvA, and RT wrote code and performed the simulations. SvA and CAR designed and performed the empirical applications. EAWS, RdV, SvA, and CAR analyzed the empirical results. EAWS and SvA visualized the results. CAR and RT led the preparation of the manuscript and supplementary files. All authors contributed to the editing of the manuscript and supplementary files.

## Competing interests

The authors declare no competing interests.

## Additional information

### Supplementary information

The Appendix contains supplementary information.

## Notes

### Competing Interest Statement

The authors have declared no competing interest.

