## Appendix for "G×E-REML: Modelling quantitative gene-environment interactions with multiple moderators in unrelated individuals"

### *Supplementary Information*


Eric A. W. Slob, Ronald de Vlaming, Sjoerd J. D. van Alten, Rasool Tahmasbi, Matthew C. Keller, and Cornelius A. Rietveld


December 15, 2026

### Contents



- **A Methodology and Software Tool** **3**
  - A.1 Statistical Framework 3
    - A.1.1 Generalisation to Multiple Moderators 4
    - A.1.2 Multiplicative Specification 4
    - A.1.3 Interpretation and Multicollinearity 5
    - A.1.4 Constrained Models of Particular Interest 5
  - A.2 Estimation 8
    - A.2.1 Haseman–Elston Regression 9
    - A.2.2 One-Step Efficient Estimation 21
    - A.2.3 Inferences 27
    - A.2.4 Average Partial Effects 28
  - A.3 Prediction Tools 32
    - A.3.1 Profile Prediction 32
    - A.3.2 Best Linear Unbiased Prediction 34
  - A.4 Simulation Tools 35
    - A.4.1 General Setup 35
    - A.4.2 Simulating Genetic Data (Option 1) 37
    - A.4.3 Simulating Moderators (Options 1 and 2) 38
    - A.4.4 Simulating Phenotypes under Options 1 and 2 38
    - A.4.5 Simulating Phenotypes under Option 3 42
- **B Simulation Study** **42**
  - B.1 Simulation Design 42
  - B.2 General Model 43
  - B.3 Moderators 43
  - B.4 Simulation Scenarios 43
    - B.4.1 Simulation A: Baseline (No G×E) 43
    - B.4.2 Simulation B: G×E with Only Genetic Moderation 44
    - B.4.3 Simulation C: Proportional G×E with Equal Heritability 44
    - B.4.4 Simulation D: Full G×E with Varying Heritability 44
  - B.5 Simulation Results 45
  - B.6 Empirical Accuracy of the One-Step Efficient Estimator 51
  - B.7 Power Calculation 55
    - B.7.1 Setting and Assumptions 55
    - B.7.2 Expected Information 55
    - B.7.3 Lemmas 56
    - B.7.4 Approximate Information Matrix 57
    - B.7.5 Single Moderator 60
    - B.7.6 Power and Required Sample Size 61
    - B.7.7 Comparison of theoretical and empirical variance 63
- **C Supplementary Empirical Results** **65**
  - C.1 Descriptive Statistics 65
  - C.2 Additional Results 67

### A Methodology and Software Tool

This section is organised as follows:

**A.1 Statistical Framework**. In this subsection, we formulate the G×E-REML model with multiple moderators and we present constraints on parameters of the model for scenarios of interest (e.g. equal $h^2$ across environments).

**A.2 Estimation.** Here, we formulate the optimisation procedure that we use to obtain consistent and statistically efficient estimates of the parameters of the G×E-REML model in a computationally efficient manner. In addition, we present key statistics that are calculated by the `gxereml` tool (e.g. average partial effects and their standard errors).

**A.3 Prediction.** This subsection outlines how predictions of breeding values and error terms can be obtained from the G×E-REML model. It additionally present the prediction of genetic variance etc. for a given moderator profile.

**A.4 Simulation.** To gauge the validity of estimates and inferences offered by the `gxereml` tool, the tool is complemented by a suite of simulation options which are presented in this subsection.

Throughout, we use the terms heritability, SNP heritability, and SNP-based heritability interchangeably. At all times, these terms should be interpreted as SNP-based heritability. For brevity, we denote this quantity by $h^2$.

Moreover, fixed-effect control variables and moderators are treated as exogenous. All results, should be interpreted as being conditional on those variables (e.g. when mentioning the phenotypic variance of a particular individual, this implicitly means said variance conditional on that individual's values for the control variables and moderators). For notational brevity, we are not making this conditioning explicit.

#### A.1 Statistical Framework

Consider the linear mixed model (LMM) that can be written as (Yang et al., 2010; Tahmasbi et al., 2017):

$$\mathbf{y} \sim \mathcal{N}\left(\mathbf{X}\boldsymbol{\beta}, \mathbf{V}\right), \text{ where} \tag{1}$$

$$\mathbf{V} = \mathbf{D}_G \mathbf{A} \mathbf{D}_G + \mathbf{D}_E^2, \tag{2}$$

with $\mathbf{y}$ being the $N \times 1$ phenotype vector, $\mathbf{X}$ the $N \times K$ matrix of fixed-effect covariates with corresponding $K \times 1$ vector of fixed effects $\boldsymbol{\beta}$. $\mathbf{V}$ is the $N \times N$ variance matrix, with $\mathbf{A}$ being the $N \times N$ Genetic Relationship Matrix (GRM), and $\mathbf{D}_G$ as well as $\mathbf{D}_E$ diagonal matrices.

In the design by Tahmasbi et al. (2017), genetic (resp. environmental) variance is moderated at the individual level, based on some moderator $\mathbf{m}$, which is also included in the set of fixed-effect covariates. More specifically, letting $m_i$ denote the value of individual $i$ for the moderator and $(\mathbf{B})_{ij}$ the element in row $i$ and column $j$ of matrix $\mathbf{B}$, they set $(\mathbf{D}_G)_{ii} = a + a'm_i$ and $(\mathbf{D}_E)_{ii} = e + e'm_i$. Consequently, the genetic variance for individual $i$ is then given by $(a + a'm_i)^2$, and the individual-specific environmental variance is defined analogously.

##### A.1.1 Generalisation to Multiple Moderators

We generalise this approach to multiple moderators by instead setting:

$$\left(\mathbf{D}_G\right)_{ii} = \mathbf{z}_i^\top \boldsymbol{\gamma} \;\text{ and }\; \left(\mathbf{D}_E\right)_{ii} = \mathbf{z}_i^\top \boldsymbol{\eta},$$

where $\mathbf{z}_i$ is a set of $M$ moderators (including an intercept). Typically, those moderators are a subset of the $K$ fixed-effect covariates (implying that $M \leq K$). In this model, $\boldsymbol{\gamma}$ (resp. $\boldsymbol{\eta}$) is the vector of their contributions to genetic (environmental) variance. We call this the *additive specification* (AS) for genetic and environmental skedasticity.

##### A.1.2 Multiplicative Specification

There are two theoretical downsides to the AS. First, depending on the moderator values, it may cause negative phenotypic correlations between individuals with a positive genomic relatedness value. For example, for the model with a single moderator, $a + a'm_i$ may be negative for one individual and positive for the other, in which case their respective genetic predispositions become negatively correlated under the AS when they have positive genetic similarity (according to the GRM). Second, given estimates $\widehat{a}$ and $\widehat{a}'$, an alternative model which flips the sign of both these coefficients will yield an identical fit.

These issues can be addressed by the following multiplicative specification:

$$\left(\mathbf{D}_G\right)_{ii} = \exp\left(\mathbf{z}_i^\top \boldsymbol{\gamma}\right) \;\text{ and }\; \left(\mathbf{D}_E\right)_{ii} = \exp\left(\mathbf{z}_i^\top \boldsymbol{\eta}\right),$$

in which the individual-specific genetic (resp. environmental) variance is given by $\exp\left(2\mathbf{z}_i^\top \boldsymbol{\gamma}\right)$ (resp. $\exp\left(2\mathbf{z}_i^\top \boldsymbol{\eta}\right)$). This specification ensures that $\left(\mathbf{D}_G\right)_{ii} > 0$ and $\left(\mathbf{D}_E\right)_{ii} > 0$ for all real-valued parameters and moderators. We call this the *multiplicative specification* (MS).

The AS and MS are, nevertheless, likely to yield similar results for three reasons:

1. **Sign flips are unlikely.** Consider the AS for a single moderator, where the genetic variance for individual $i$ is given by $(a + a'm_i)^2$. In typical cases, the baseline genetic variance due to intercept $a$ will be a considerably larger quantity than $a'm_i$ (moderation is, after all, a second-order effect). Thus, for typical traits, sign flips are unlikely. This reasoning generalises to multiple moderators.

2. **Appropriate numerical methods are not likely to cycle between equivalent estimates.** The fact that flipping the sign of $a$ and $a'$ yields an identical fit is little impediment; our optimisation algorithm initialises $a$ at a suitable positive value and $a'$ at zero, and iterates from there to a local optimum. Once our algorithm finds such an optimum, the fact that there exists an equivalent optimum (in terms of fit) is of little practical relevance. Moreover, that equivalent optimum yields the same individual-specific genetic variance. This reasoning extends to multiple moderators and environmental variance.

3. **Linearisation.** For reasonable values of parameters and moderators, the MS can be linearised. For example, for a model with a single moderator, the genetic variance under the MS can be approximated as:

$$\begin{aligned} \left(e^{a + a'm_i}\right)^2 &\approx \left(e^a(1 + a'm_i)\right)^2 \\ &= \left(\widetilde{a} + \widetilde{a}'m_i\right)^2, \end{aligned}$$

where $\widetilde{a} = e^a$ and $\widetilde{a}' = e^a a'$, which is equivalent to the individual-specific genetic variance. The closer $a'm_i$ is to zero, the more accurate this approximation is. Therefore, if the moderator causes only small variations in genetic variance around the population average, the MS and AS will yield similar individual-specific genetic variances and, hence, also produce similar average partial effects. This reasoning extends to multiple moderators and the environmental variance.

Even though the MS may seem mathematically more elegant, it is not strictly preferred over the AS, especially since the AS permits a boundary case which the MS cannot capture, *viz*. an individual-specific genetic variance equal to zero.

The AS and MS are similar to *skedastic functions*, which are used to model heteroskedasticity in various regression models in the econometrics literature. The only difference is as follows: whereas skedastic functions typically specify the relationship between regressors and the variance in the error term, we specify the relationship between the moderators (i.e. a subset of the fixed-effect regressors) and the individual-specific genetic and environmental standard deviation, rather than the variance.

##### A.1.3 Interpretation and Multicollinearity

Analogous to a multiple linear regression model, G×E-REML considers genetic and environmental variance to be driven by a linear combination of moderators. This means the estimated effects of said moderators are *ceteris paribus* (all else equal). Thus, by jointly including correlated moderators that affect both the genetic and environmental variance, we can separate each moderator's unique contribution to the variance components from the contribution it shares with the other moderators.

Although this is an attractive feature of this model, it also creates considerable risk of multicollinearity. The coefficients are identified from second-order, rather than first-order information, requiring considerably larger sample sizes for accurate estimation. More concretely, when moderators are strongly correlated to an extent that would pose little problem for multiple linear regression using ordinary least squares, this can easily lead to poor identification and numerical stability issues for G×E-REML. Thus, we urge users to carefully balance versatility versus model parsimony when considering multiple moderators.

##### A.1.4 Constrained Models of Particular Interest

Without loss of generality, we assume the first moderator is a vector of ones (i.e. it reflects the intercept). Consequently, when writing $\boldsymbol{\gamma}$ and $\boldsymbol{\eta}$ in element-wise form as follows:

$$\boldsymbol{\gamma} = \begin{pmatrix} \gamma_1 \\ \vdots \\ \gamma_M \end{pmatrix} \quad \text{and} \quad \boldsymbol{\eta} = \begin{pmatrix} \eta_1 \\ \vdots \\ \eta_M \end{pmatrix},$$

parameter $\gamma_1$ (resp. $\eta_1$) captures the baseline genetic (environmental) variance for an individual for whom the value of all other moderators equals zero. More concretely, under the AS, with all moderators (except for the intercept) equal to zero, the genetic (resp. environmental) variance is given by $\gamma_1^2$ (resp. $\eta_1^2$). Similarly, under the MS, the genetic (environmental) variance is given by $e^{2\gamma_1}$ (resp. $e^{2\eta_1}$).

In the complete model with $M$ moderators, we can stack $\boldsymbol{\gamma}$ and $\boldsymbol{\eta}$ into a single $2M$-dimensional vector of parameters $\boldsymbol{\theta}$ as follows:

$$\boldsymbol{\theta} = \left( \begin{array}{c} \boldsymbol{\gamma} \\ \hline \boldsymbol{\eta} \end{array} \right),$$

where under both the AS and MS, $\boldsymbol{\theta} \in \mathbb{R}^{2M}$.

For both specifications, we want to be able to estimate five types of models, where Model 1 is *unconstrained* in terms of $\boldsymbol{\gamma}$ and $\boldsymbol{\eta}$ (see Table 1 in the main text) and Models 2–5 are *constrained* in terms of $\boldsymbol{\gamma}$ and/or $\boldsymbol{\eta}$. For those constrained models, the respective constraints are as follows:

2. **No genetic moderation:** Here, $\gamma_j = 0$ for $j = 2, \ldots, M$, which implies the $P = 2M$ free parameters and $M - 1$ linear constraints.

3. **No environmental moderation:** Here, $\eta_j = 0$ for $j = 2, \ldots, M$, which again implies $P = 2M$ free parameters and $M - 1$ linear constraints.

4. **No moderation:** Here, $\eta_j = \gamma_j = 0$ for $j = 2, \ldots, M$, which implies $P = 2M$ free parameters and $2M - 2$ linear constraints. This model is equivalent to the classical univariate GCTA model.

5. **Equal $h^2$ across environments:** Here, parameter vector $\boldsymbol{\eta}$ is replaced by a single parameter $s$, where we define $\mathbf{D}_E = s\mathbf{D}_G$ which implies the $(M + 1)$-dimensional vector of free parameters of interest is instead given:

$$\boldsymbol{\theta} = \left( \begin{array}{c} \boldsymbol{\gamma} \\ \hline s \end{array} \right) \in \mathbb{R}^{M+1}.$$

As indicated, Models 2–4 can be implemented by specifying linear constraints. More generally, we may wish to directly impose $R$ linear constraints on the parameters, which are of the form $\mathbf{W}\boldsymbol{\theta} - \mathbf{v} = \mathbf{0}$, where $\mathbf{W}$ is an $R \times P$ matrix and $\mathbf{v}$ an $R \times 1$ vector. This approach requires the introduction of $R$-dimensional vector of Lagrange multipliers $\boldsymbol{\lambda}$, where we add $(\mathbf{W}\boldsymbol{\theta} - \mathbf{v})^\top \boldsymbol{\lambda}$ to our criterion function.

Model estimation requires partial derivatives of $\mathbf{V}$ w.r.t. its parameters. These partial derivatives are summarised for the AS and MS under the various types of constraints in Table S1. For this table, we define $\mathbf{D}_j$ as a diagonal matrix where the $i$-th diagonal element equals the value of individual $i$ for moderator $j$ and $\widetilde{\mathbf{A}} = \mathbf{A} + s^2\mathbf{I}$, where $\mathbf{I}$ denotes a conformable identity matrix.

| **Model type:** Dimensions | Parameter $\theta$ | $\partial \mathbf{V}/\partial\theta$ under AS | $\partial \mathbf{V}/\partial\theta$ under MS |
| --- | --- | --- | --- |
| **1. Unconstrained:** | $\gamma_j$ for $j = 1, \ldots, M$: | $\mathbf{D}_j\mathbf{A}\mathbf{D}_G + \mathbf{D}_G\mathbf{A}\mathbf{D}_j$ | $\mathbf{D}_j\mathbf{D}_G\mathbf{A}\mathbf{D}_G + \mathbf{D}_G\mathbf{A}\mathbf{D}_G\mathbf{D}_j$ |
| $P = 2M$; $R = 0$ | $\eta_j$ for $j = 1, \ldots, M$: | $2\mathbf{D}_j\mathbf{D}_E$ | $2\mathbf{D}_j\mathbf{D}_E^2$ |
| **2. No genetic moderation:** | *idem unconstrained* | | |
| $P = 2M$; $R = M - 1$ | $\gamma_j = 0$ *for* $j = 2, \ldots, M$ *enforced through* $R$ *LMs* | | |
| **3. No environmental moderation:** | *idem unconstrained* | | |
| $P = 2M$; $R = M - 1$ | $\eta_j = 0$ *for* $j = 2, \ldots, M$ *enforced through* $R$ *LMs* | | |
| **4. No moderation:** | *idem unconstrained* | | |
| $P = 2M$; $R = 2M - 2$ | $\gamma_j = \eta_j = 0$ *for* $j = 2, \ldots, M$ *enforced through* $R$ *LMs* | | |
| **5. Equal $h^2$ across environments:** | $\gamma_j$ for $j = 1, \ldots, M$: | $\mathbf{D}_j\widetilde{\mathbf{A}}\mathbf{D}_G + \mathbf{D}_G\widetilde{\mathbf{A}}\mathbf{D}_j$ | $\mathbf{D}_j\mathbf{D}_G\widetilde{\mathbf{A}}\mathbf{D}_G + \mathbf{D}_G\widetilde{\mathbf{A}}\mathbf{D}_G\mathbf{D}_j$ |
| $P = M + 1$; $R = 0$ | $s$: | $2s\mathbf{D}_G^2$ | $2s\mathbf{D}_G^2$ |
| **Linear constraints** | *idem unconstrained* | | |
| $P = 2M$; $R \in \{1, 2, \ldots P\}$ | *linear constraints* $\boldsymbol{W\theta} - \boldsymbol{v} = \boldsymbol{0}$ *(where* $rank(\boldsymbol{W}) = R$*) enforced through* $R$ *LMs* | | |

Table S1: Partial derivatives of $\mathbf{V}$ as defined in Equation 2 with respect to parameters of interest under the additive specification (AS) and multiplicative specification (MS). For constrained models, the number of Lagrange multipliers (LMs) is stated if applicable.

**Proof of Equal Heritability.** Here, we offer a short proof of the fact that the parametrisation of Model 5 ensures equal heritability across individuals under both the AS and MS.

**Lemma 1.** *Under both the AS and MS, setting $\boldsymbol{D}_E = s\boldsymbol{D}_G$, where $s \in \mathbb{R}$, yields equal SNP-based heritability $h^2$ across all individuals for whom $(\boldsymbol{D}_G)_{ii} \neq 0$.*

*Proof.* We evaluate the SNP-based heritability for individual $i$:

$$
\begin{aligned}
h_i^2 &= \frac{\left(\mathbf{D}_G^2\right)_{ii}}{\left(\mathbf{D}_G^2\right)_{ii} + \left(\mathbf{D}_E^2\right)_{ii}} \\
&= \frac{\left(\mathbf{D}_G^2\right)_{ii}}{\left(\mathbf{D}_G^2\right)_{ii} + s^2 \left(\mathbf{D}_G^2\right)_{ii}} \\
&= \frac{1}{1 + s^2}.
\end{aligned}
$$

Hence, $h_i^2 = \frac{1}{1+s^2}$ across individuals with $(\mathbf{D}_G)_{ii} \neq 0$. $\square$

**Link to Earlier Work on Equal Heritability.** Under the AS, notice that equal-heritability model can be re-parametrised to parameter vectors $\boldsymbol{\gamma}$ and $\boldsymbol{\eta}$, without $h^2$ and/or $s$, by imposing the following constraint:

$$
\boldsymbol{\eta} - \frac{\eta_1}{\gamma_1} \boldsymbol{\gamma} = \mathbf{0}. \tag{3}
$$

In this set of $M$ equations, the first equation boils down to $0 = 0$; that is not a constraint at all. Hence, we have only $M - 1$ nonlinear independent constraints.

Importantly, notice that in case of just one moderator in addition to the intercept (i.e. $M = 2$), the constraint in Equation 3 can be written as

$$
\eta_2 = \frac{\eta_1}{\gamma_1} \gamma_2,
$$

which is equivalent to the constraint for Model 5 in the work by Tahmasbi et al. (2017), where they also seek to enforce fixed $h^2$ across individuals, regardless of the value of the single moderator that they consider.

#### A.2 Estimation

Estimation of the G×E-REML models follows four stages:

1. **Estimation baseline model:** We first estimate the baseline model without moderation, using an efficient version of Haseman–Elston regression. We refer to this approach as the Haseman–Elston baseline (HEB) regression.

2. **Estimation complete model:** Using HEB estimates as starting point, we estimate the moderation model using another Haseman–Elston regression, which is iterative in nature, since it constitutes a nonlinear least squares (NLS) problem. This approach we refer to as the Haseman–Elston complete (HEC) regression.

3. **Single Newton step:** Given the consistency of HEC estimates, we can obtain a One-Step Efficient (OSE) estimator by taking a single Newton step that optimises a quadratic approximation of the log-likelihood of our model around the HEC estimates, approximating the Hessian using the average information (AI) matrix.

4. **Inferences:** We evaluate the AI matrix of the log-likelihood at this OSE estimate, to obtain our estimator of the variance and, thereby, the standard errors of the OSE estimates of the effects of the moderators.

Steps 1 and 2 both require $\mathcal{O}\left(N^2\right)$ time per iteration, whereas Steps 3 and 4 both require $\mathcal{O}\left(N^3\right)$ time once. Importantly, our approach avoids a (potentially long) sequence of Newton steps, each taking $\mathcal{O}\left(N^3\right)$ time.

The remainder of this subsection is organised as follows:

**A.2.1 Haseman–Elston Regression:** First, we present our HE approach in general, as well as the HEB and HEC procedure, paying special attention to computational efficiency and the estimation of constrained models.

**A.2.2 One-Step Efficient Estimation:** We then present our OSE approach, again focusing on computational efficiency and estimation of constrained models.

**A.2.3 Inferences:** Next, we consider standard errors for estimated coefficients and likelihood-ratio tests (LRTs) for nested models.

**A.2.4 Average Partial Effects:** Finally, we derive expressions for average partial effects (APEs) of moderators and corresponding standard errors.

##### A.2.1 Haseman–Elston Regression

Correct application of HE regression to the G×E-REML model is not trivial. Effectively, the regression function is nonlinear in the parameters, and we, therefore, need to apply NLS. Obtaining NLS estimates requires an iterative procedure, that (1) requires appropriate starting values and (2) needs to be implemented efficiently, to offer any computational gain over regular REML estimation.

The starting values are obtained using another HE regression, that we refer to as the HE baseline (HEB) regression. Thus, we first obtain HEB estimates, and use those as starting values for the iterative procedure, which we refer to as the HE complete (HEC) regression, that gives us the final HE estimates.

We discuss the HEB regression in considerable detail, since this allows us to highlight the linear algebra that help us find efficient expressions in the iterative procedure needed to obtain HE estimates. But before we turn to HEB regression, we first briefly revisit HE regression in general.

**HE Regression in General.** HE regression makes no distributional assumptions about the error terms. Instead, it only states the following:

$$\mathbb{E}\left(\mathbf{y}\right) = \mathbf{X}\boldsymbol{\beta}, \text{ and } \mathbb{V}\text{ar}\left(\mathbf{y}\right) = \mathbf{V}.$$

Since the fixed-effect covariates $\mathbf{X}$ may explain some variation in $\mathbf{V}$ (e.g. if $\mathbf{X}$ includes principal components from the genetic data), we cannot just state that $\mathbf{Ry}$ still has variance matrix $\mathbf{V}$, where $\mathbf{R} = \mathbf{I} - \mathbf{X}\left(\mathbf{X}^\top\mathbf{X}\right)^{-1}\mathbf{X}^\top$ is the so-called residual-maker matrix. Instead, we consider an orthogonal basis of the left null space of $\mathbf{X}$. That is, we find a matrix $\mathbf{K}$ such that $\mathbf{K}^\top\mathbf{X} = \mathbf{0}$ and $\mathbf{K}^\top\mathbf{K} = \mathbf{I}_{N-r}$, where $r = \text{rank}(\mathbf{X})$. This matrix is readily obtained from the singular value decomposition (SVD) of $\mathbf{X}$, when written in the form $\mathbf{X} = \begin{pmatrix} \mathbf{P} & \mathbf{K} \end{pmatrix} \mathbf{D}\mathbf{Q}^\top$. Notice that for the decomposition in this form, we have two further properties that will become important later on, to reduce the time complexity of HE regression from cubic in $N$ to quadratic in $N$, *viz*. $\mathbf{P}^\top\mathbf{P} = \mathbf{I}_r$ and $\mathbf{K}\mathbf{K}^\top = \mathbf{I}_N - \mathbf{P}\mathbf{P}^\top$.

Given these considerations, it follows that

$$\mathbb{E}\left(\mathbf{K}^\top\mathbf{y}\right) = \mathbf{0} \text{ and } \mathbb{V}\text{ar}\left(\mathbf{K}^\top\mathbf{y}\right) = \mathbf{K}^\top\mathbf{V}\mathbf{K}.$$

Hence, because $\mathbb{E}\left(\mathbf{K}^\top\mathbf{y}\right)$ is zero, we have that

$$\begin{aligned}
\mathbb{E}\left(\mathbf{K}^\top\mathbf{y}\mathbf{y}^\top\mathbf{K}\right) &= \mathbb{V}\text{ar}\left(\mathbf{K}^\top\mathbf{y}\right) \\
&= \mathbf{K}^\top\mathbf{V}\mathbf{K}.
\end{aligned}$$

By vectorising this expression, we obtain

$$\begin{aligned}
\mathbb{E}\left(\text{vec}\left(\mathbf{K}^\top\mathbf{y}\mathbf{y}^\top\mathbf{K}\right)\right) &= \text{vec}\left(\mathbb{E}\left(\mathbf{K}^\top\mathbf{y}\mathbf{y}^\top\mathbf{K}\right)\right) \\
&= \text{vec}\left(\mathbf{K}^\top\mathbf{V}\mathbf{K}\right).
\end{aligned}$$

Thus, we can write this in regression form as follows:

$$\text{vec}\left(\mathbf{K}^\top\mathbf{y}\mathbf{y}^\top\mathbf{K}\right) = \text{vec}\left(\mathbf{K}^\top\mathbf{V}\mathbf{K}\right) + \text{residuals}, \tag{4}$$

where residuals are not residuals in the classical sense (i.e. they are not the difference between the outcome for the unit of observation and its predicted value); they merely reflect the mismatch between the outer product of $\mathbf{K}^\top\mathbf{y}$ and the theoretical variance matrix of $\mathbf{K}^\top\mathbf{y}$ in our model.

**HEB Regression.** In the HEB regression, we assume there is no moderation; there only is an additive genetic component $\sigma_A^2$ and an environmental component $\sigma_E^2$. That is, we can write:

$$\mathbf{V} = \sigma_A^2\mathbf{A} + \sigma_E^2\mathbf{I}_N.$$

Thus, the regression form simplifies to:

$$\begin{aligned}
\text{vec}\left(\mathbf{K}^\top\mathbf{y}\mathbf{y}^\top\mathbf{K}\right) &= \sigma_A^2\text{vec}\left(\mathbf{K}^\top\mathbf{A}\mathbf{K}\right) + \sigma_E^2\mathbf{K}^\top\mathbf{K} + \text{error} \\
&= \sigma_A^2\text{vec}\left(\mathbf{K}^\top\mathbf{A}\mathbf{K}\right) + \sigma_E^2\mathbf{I}_{N-r} + \text{error},
\end{aligned}$$

recalling the properties of $\mathbf{K}$. In this formulation, we see that this is simply a linear regression of $\text{vec}\left(\mathbf{K}^\top\mathbf{y}\mathbf{y}^\top\mathbf{K}\right)$ on $\text{vec}\left(\mathbf{K}^\top\mathbf{A}\mathbf{K}\right)$ and $\mathbf{I}_{N-r}$. Solving this using ordinary least squares (OLS), we obtain

$$\begin{aligned}
\begin{pmatrix} \widehat{\sigma}_A^2 \\ \widehat{\sigma}_E^2 \end{pmatrix} = &\begin{pmatrix}
\text{vec}\left(\mathbf{K}^\top\mathbf{A}\mathbf{K}\right)^\top \text{vec}\left(\mathbf{K}^\top\mathbf{A}\mathbf{K}\right) & \text{vec}\left(\mathbf{K}^\top\mathbf{A}\mathbf{K}\right)^\top \text{vec}\left(\mathbf{I}_{N-r}\right) \\
\text{vec}\left(\mathbf{K}^\top\mathbf{A}\mathbf{K}\right)^\top \text{vec}\left(\mathbf{I}_{N-r}\right) & \text{vec}\left(\mathbf{I}_{N-r}\right)^\top \text{vec}\left(\mathbf{I}_{N-r}\right)
\end{pmatrix}^{-1} \\
&\cdot \begin{pmatrix}
\text{vec}\left(\mathbf{K}^\top\mathbf{A}\mathbf{K}\right)^\top \text{vec}\left(\mathbf{K}^\top\mathbf{y}\mathbf{y}^\top\mathbf{K}\right) \\
\text{vec}\left(\mathbf{I}_{N-r}\right)^\top \text{vec}\left(\mathbf{K}^\top\mathbf{y}\mathbf{y}^\top\mathbf{K}\right)
\end{pmatrix}.
\end{aligned}$$

Before continuing, for identically shaped matrices $\mathbf{B}$ and $\mathbf{C}$, recognise that

$$
\begin{aligned}
\text{vec}\left(\mathbf{B}\right)^{\top} \text{vec}\left(\mathbf{C}\right) &= \boldsymbol{\iota}^{\top}\left(\mathbf{B} \circ \mathbf{C}\right)\boldsymbol{\iota} \\
&= \text{tr}\left(\mathbf{B}\mathbf{C}^{\top}\right).
\end{aligned}
$$

Moreover, if $\mathbf{B}$ and/or $\mathbf{C}$ are symmetric, then $\text{tr}\left(\mathbf{B}\mathbf{C}^{\top}\right) = \text{tr}\left(\mathbf{B}\mathbf{C}\right)$. Thus, in this context, we can rewrite the OLS estimator for HEB regression as follows:

$$
\begin{aligned}
\begin{pmatrix} \widehat{\sigma}_A^2 \\ \widehat{\sigma}_E^2 \end{pmatrix} &= \begin{pmatrix} \text{tr}\left(\mathbf{K}^{\top}\mathbf{A}\mathbf{K}\mathbf{K}^{\top}\mathbf{A}\mathbf{K}\right) & \text{tr}\left(\mathbf{K}^{\top}\mathbf{A}\mathbf{K}\right) \\ \text{tr}\left(\mathbf{K}^{\top}\mathbf{A}\mathbf{K}\right) & \text{tr}\left(\mathbf{I}_{N-r}\right) \end{pmatrix}^{-1} \\
&\quad \cdot \begin{pmatrix} \text{tr}\left(\mathbf{K}^{\top}\mathbf{A}\mathbf{K}\mathbf{K}^{\top}\mathbf{y}\mathbf{y}^{\top}\mathbf{K}\right) \\ \text{tr}\left(\mathbf{K}^{\top}\mathbf{y}\mathbf{y}^{\top}\mathbf{K}\right) \end{pmatrix}.
\end{aligned}
$$

At first glance, these are expression involving several matrix multiplications that require $\mathcal{O}\left(N^3\right)$ time each. But consider each of the five distinct elements, using the fact that $\mathbf{K}\mathbf{K}^{\top} = \mathbf{I}_N - \mathbf{P}\mathbf{P}^{\top}$. First,

$$
\begin{aligned}
\text{tr}\left(\mathbf{K}^{\top}\mathbf{A}\mathbf{K}\mathbf{K}^{\top}\mathbf{A}\mathbf{K}\right) &= \text{tr}\left(\mathbf{A}\mathbf{K}\mathbf{K}^{\top}\mathbf{A}\mathbf{K}\mathbf{K}^{\top}\right) \\
&= \text{tr}\left(\mathbf{A}\left(\mathbf{I}_N - \mathbf{P}\mathbf{P}^{\top}\right)\mathbf{A}\left(\mathbf{I}_N - \mathbf{P}\mathbf{P}^{\top}\right)\right) \\
&= \text{tr}\left(\mathbf{A}\mathbf{A}\right) - 2\text{tr}\left(\mathbf{A}\mathbf{P}\mathbf{P}^{\top}\mathbf{A}\right) + \text{tr}\left(\mathbf{P}^{\top}\mathbf{A}\mathbf{P}\mathbf{P}^{\top}\mathbf{A}\mathbf{P}\right) \\
&= \boldsymbol{\iota}^{\top}\left(\mathbf{A} \circ \mathbf{A}\right)\boldsymbol{\iota} - 2\boldsymbol{\iota}^{\top}\left(\left(\mathbf{A}\mathbf{P}\right) \circ \left(\mathbf{A}\mathbf{P}\right)\right)\boldsymbol{\iota} \\
&\quad + \boldsymbol{\iota}^{\top}\left(\left(\mathbf{P}^{\top}\mathbf{A}\mathbf{P}\right) \circ \left(\mathbf{P}^{\top}\mathbf{A}\mathbf{P}\right)\right)\boldsymbol{\iota}.
\end{aligned}
$$

In these expressions, $\mathbf{A}\mathbf{P}$ is obtained in $\mathcal{O}\left(rN^2\right)$ time. From $\mathbf{A}\mathbf{P}$, we obtain $\mathbf{P}^{\top}\mathbf{A}\mathbf{P}$ in $\mathcal{O}\left(r^2N\right)$ additional time. Moreover the three subsequent Hadamard products (denoted by ‘$\circ$’) are obtained in $\mathcal{O}\left(N^2\right)$, $\mathcal{O}\left(rN\right)$, and $\mathcal{O}\left(r^2\right)$ additional time. Assuming $r$ is $\mathcal{O}\left(1\right)$, calculation of $\text{tr}\left(\mathbf{K}^{\top}\mathbf{A}\mathbf{K}\mathbf{K}^{\top}\mathbf{A}\mathbf{K}\right)$ requires $\mathcal{O}\left(N^2\right)$ time.

For the second term, we have

$$
\begin{aligned}
\text{tr}\left(\mathbf{K}^{\top}\mathbf{A}\mathbf{K}\right) &= \text{tr}\left(\mathbf{A}\mathbf{K}\mathbf{K}^{\top}\right) \\
&= \text{tr}\left(\mathbf{A}\left(\mathbf{I}_N - \mathbf{P}\mathbf{P}^{\top}\right)\right) \\
&= \text{tr}\left(\mathbf{A}\right) - \text{tr}\left(\mathbf{P}^{\top}\mathbf{A}\mathbf{P}\right).
\end{aligned}
$$

Here, the first term is just the sum of diagonal elements of the GRM, which can be obtained in $\mathcal{O}\left(N\right)$ additional time. Similarly, since $\mathbf{P}^{\top}\mathbf{A}\mathbf{P}$ has already been calculated for the first term and can thus be obtained in $\mathcal{O}\left(r\right)$ time. Clearly, this term requires negligible CPU time. For the third term, we just have to recognise that $\text{tr}\left(\mathbf{I}_{N-r}\right) = N - r$.

For the fourth term, we have

$$
\begin{aligned}
\text{tr}\left(\mathbf{K}^{\top}\mathbf{A}\mathbf{K}\mathbf{K}^{\top}\mathbf{y}\mathbf{y}^{\top}\mathbf{K}\right) &= \text{tr}\left(\mathbf{y}^{\top}\mathbf{K}\mathbf{K}^{\top}\mathbf{A}\mathbf{K}\mathbf{K}^{\top}\mathbf{y}\right) \\
&= \mathbf{y}^{\top}\mathbf{K}\mathbf{K}^{\top}\mathbf{A}\mathbf{K}\mathbf{K}^{\top}\mathbf{y} \\
&= \mathbf{y}^{\top}\left(\mathbf{I}_N - \mathbf{P}\mathbf{P}^{\top}\right)\mathbf{A}\left(\mathbf{I}_N - \mathbf{P}\mathbf{P}^{\top}\right)\mathbf{y} \\
&= \mathbf{y}^{\top}\mathbf{A}\mathbf{y} - 2\mathbf{y}^{\top}\mathbf{A}\left(\mathbf{P}\left(\mathbf{P}^{\top}\mathbf{y}\right)\right) + \left(\left(\mathbf{y}^{\top}\mathbf{P}\right)\mathbf{P}^{\top}\right)\mathbf{A}\left(\mathbf{P}\left(\mathbf{P}^{\top}\mathbf{y}\right)\right),
\end{aligned}
$$

which can be calculated in $\mathcal{O}\left(N^2\right)$ time.

Finally, we for the fifth term we have

$$
\begin{aligned}
\text{tr}\left(\mathbf{K}^\top \mathbf{y}\mathbf{y}^\top \mathbf{K}\right) &= \text{tr}\left(\mathbf{y}^\top \mathbf{K}\mathbf{K}^\top \mathbf{y}\right) \\
&= \mathbf{y}^\top \left(\mathbf{I}_N - \mathbf{P}\mathbf{P}^\top\right) \mathbf{y} \\
&= \mathbf{y}^\top \mathbf{y} - \left(\mathbf{y}^\top \mathbf{P}\right)\left(\mathbf{P}^\top \mathbf{y}\right),
\end{aligned}
$$

which is calculated in $\mathcal{O}(N)$ additional time, given that $r$-dimensional vector $\mathbf{P}^\top \mathbf{y}$ was already calculated for the fourth term.

Transforming these five traces into estimates of $\sigma_A^2$ and $\sigma_E^2$ requires inverting only a two-by-two matrix, and a matrix-vector multiplication, where the matrix is two-by-two and the vector two-by-one. In other words, the final step is negligible.

Overall, given $\mathbf{y}$, $\mathbf{A}$, and the SVD of $\mathbf{X}$, the HEB estimates can thus be obtained in $\mathcal{O}(N^2)$ time (assuming that the number of fixed-effect covariates is a fairly small constant that does not grow with $N$).

**HEC Regression.** HE regression effectively has $n = (N - r)^2$ observations, which we can conveniently index as $i = 1, \ldots, n$. Since HEB regression does not constrain $\sigma_A^2$ or $\sigma_E^2$, positive estimates are not guaranteed. The HEC regression cannot parse such starting values, since it considers models that enforce nonnegative or even strictly positive variance components. Therefore, we update the value of $\widehat{\sigma}_A^2$ to $10^{-3}$ if it falls below that number, and we do the same for $\widehat{\sigma}_E^2$.

Under the AS, we now initialise $\boldsymbol{\gamma}$ and $\boldsymbol{\eta}$ as follows:

$$
\boldsymbol{\gamma}_{(0)} = \begin{pmatrix} \sqrt{\widehat{\sigma}_A^2} \\ 0 \\ \vdots \\ 0 \end{pmatrix} \text{ and } \boldsymbol{\eta}_{(0)} = \begin{pmatrix} \sqrt{\widehat{\sigma}_E^2} \\ 0 \\ \vdots \\ 0 \end{pmatrix},
$$

where the subscript (0) denotes this is before the first HEC iteration.

For the MS, we initialise the parameters as follows:

$$
\boldsymbol{\gamma}_{(0)} = \begin{pmatrix} \frac{1}{2}\log\left(\widehat{\sigma}_A^2\right) \\ 0 \\ \vdots \\ 0 \end{pmatrix} \text{ and } \boldsymbol{\eta}_{(0)} = \begin{pmatrix} \frac{1}{2}\log\left(\widehat{\sigma}_E^2\right) \\ 0 \\ \vdots \\ 0 \end{pmatrix}.
$$

Like HEB regression, the HEC regression uses Equation 4 as starting point. However, in the HEC regression, we assume $\mathbf{V}$ is a nonlinear function of $\boldsymbol{\theta}$. Defining $\mathbf{y}^* = \text{vec}\left(\mathbf{K}^\top \mathbf{y}\mathbf{y}^\top \mathbf{K}\right)$, $\mathbf{f}(\boldsymbol{\theta}) = \text{vec}\left(\mathbf{K}^\top \mathbf{V}(\boldsymbol{\theta})\mathbf{K}\right)$[1], and $\mathbf{u}$ as residuals, we can write the HEC regression equation as

$$
\mathbf{y}^* = \mathbf{f}(\boldsymbol{\theta}) + \mathbf{u},
$$

where the objective is to find $\boldsymbol{\theta}$ such that it minimises the sum of squared residuals. That is, we

[1] As exception, we here make the dependence of $\mathbf{V}$ on $\boldsymbol{\theta}$ explicit to clarify where the parameters appear in the regression function

seek

$$\widehat{\boldsymbol{\theta}} = \underset{\boldsymbol{\theta}}{\arg\min}\ \frac{1}{n}\mathrm{SSR}\left(\boldsymbol{\theta}\right),\ \text{where } \mathrm{SSR}\left(\boldsymbol{\theta}\right) = \left(\mathbf{y}^* - \mathbf{f}\left(\boldsymbol{\theta}\right)\right)^\top \left(\mathbf{y}^* - \mathbf{f}\left(\boldsymbol{\theta}\right)\right).$$

This minimisation problem constitutes a classical nonlinear least squares (NLS) problem, for which can define the following quadratic approximation around $\boldsymbol{\theta}_{(t)}$:

$$\begin{aligned}
\frac{1}{n}\mathrm{SSR}\left(\boldsymbol{\theta}\right) \approx\ & \frac{1}{n}\mathrm{SSR}\left(\boldsymbol{\theta}_{(t)}\right) + \nabla\frac{1}{n}\mathrm{SSR}\left(\boldsymbol{\theta}_{(t)}\right)\left(\boldsymbol{\theta} - \boldsymbol{\theta}_{(t)}\right) \\
& + \frac{1}{2}\left(\boldsymbol{\theta} - \boldsymbol{\theta}_{(t)}\right)^\top \nabla^2\frac{1}{n}\mathrm{SSR}\left(\boldsymbol{\theta}_{(t)}\right)\left(\boldsymbol{\theta} - \boldsymbol{\theta}_{(t)}\right).
\end{aligned}$$

This quadratic approximation is optimised by setting

$$\boldsymbol{\theta}_{(t+1)} = \boldsymbol{\theta}_{(t)} - \left(\frac{1}{n}\nabla^2\mathrm{SSR}\left(\boldsymbol{\theta}_{(t)}\right)\right)^{-1}\left(\frac{1}{n}\nabla\mathrm{SSR}\left(\boldsymbol{\theta}_{(t)}\right)\right),$$

where the subscript $(t+1)$ denotes that the equation is effectively an update, to get from current estimates $\boldsymbol{\theta}_{(t)}$ to new estimates $\boldsymbol{\theta}_{(t+1)}$ with the objective of decreasing the sum of squared residuals further. The division by $n$ is to ensure of both gradient and Hessian is to ensure numerical stability as $N \to \infty$.

Here, we have that

$$\frac{1}{n}\nabla\mathrm{SSR}\left(\boldsymbol{\theta}_{(t)}\right) = -\frac{2}{n}\mathbf{J}^\top\left(\mathbf{y}^* - \mathbf{f}\left(\boldsymbol{\theta}_{(t)}\right)\right),$$

where $\mathbf{J}$ the denotes the $N^2 \times P$ Jacobian of $\mathbf{f}$ and $P$ is the total number of parameters in the model (typically, $P = 2M$). More specifically, element $i, j$ of $\mathbf{J}$ corresponds to the partial derivative of the $i$-th output of $\mathbf{f}$ with respect to the $j$-th parameter.

In addition, for the second-order derivatives, we have

$$\frac{1}{n}\nabla^2\mathrm{SSR}\left(\boldsymbol{\theta}_{(t)}\right) = \frac{2}{n}\mathbf{J}^\top\mathbf{J} - \frac{2}{n}\sum_{i=1}^{n}\mathbf{H}_i u_i,$$

where $\mathbf{H}_i$ denotes the $P \times P$ Hessian of element $i$ of $\mathbf{f}$ and $u_i$ denotes the $i$-th residual.

Combining the pieces, we can write our updating equation as follows:

$$\boldsymbol{\theta}_{(t+1)} = \boldsymbol{\theta}_{(t)} + \left(\frac{1}{n}\mathbf{J}^\top\mathbf{J} - \frac{1}{n}\sum_{i=1}^{n}\mathbf{H}_i u_i\right)^{-1}\left(\frac{1}{n}\mathbf{J}^\top\left(\mathbf{y}^* - \mathbf{f}\left(\boldsymbol{\theta}_{(t)}\right)\right)\right).$$

In this expression, $\frac{1}{n}\sum_{i=1}^{n}\mathbf{H}_i u_i$ tends to zero asymptotically. This claim builds on the argument of Davidson and MacKinnon (2004, p. 236). By construction, the residuals have $\mathbb{E}\left(u_i\right) = 0$ for $i = 1, \ldots, n$ at $\boldsymbol{\theta}_0$ (i.e. the true value of $\boldsymbol{\theta}$). Moreover, $\mathbf{H}_i$ depends only on stochastic quantities that we implicitly conditioned on (e.g. the GRM and moderators). Hence at $\boldsymbol{\theta}_0$, we have $\mathbb{E}\left(\mathbf{H}_i u_i\right) = \mathbf{H}_i\mathbb{E}\left(u_i\right) = \mathbf{H}_i 0 = \mathbf{0}$. As a result, it follows that at $\boldsymbol{\theta}_0$

$$\mathbb{E}\left(\frac{1}{n}\sum_{i=1}^{n}\mathbf{H}_i u_i\right) = \mathbf{0}.$$

Therefore, to show that $\frac{1}{n}\sum_{i=1}^{n} \mathbf{H}_i u_i$ converges in probability to zero, it suffices to show that the variance of each of its elements tends to zero. Therefore, we first characterise the variance matrix of $\mathbf{u}$. Let $\breve{\mathbf{y}} = \mathbf{K}^\top \mathbf{y}$, where, as $\mathbf{K}^\top \mathbf{X} = \mathbf{0}$ and $\mathbf{K}^\top \mathbf{K} = \mathbf{I}$, $\breve{\mathbf{y}} \sim \mathcal{N}(\mathbf{0}, \boldsymbol{\Sigma})$ with $\boldsymbol{\Sigma} = \mathbf{K}^\top \mathbf{V} \mathbf{K}$ at $\boldsymbol{\theta}_0$. Since the vec operator stacks columns, element $i$ of $\mathbf{u} = \text{vec}\left(\mathbf{K}^\top \left(\mathbf{y}\mathbf{y}^\top - \mathbf{V}\right) \mathbf{K}\right)$ corresponds to row $k_i$ and column $l_i$ of $\breve{\mathbf{y}}\breve{\mathbf{y}}^\top - \boldsymbol{\Sigma}$, where $i = (l_i - 1)(N - r) + k_i$. Hence, $u_i = \breve{y}_{k_i}\breve{y}_{l_i} - \Sigma_{k_i l_i}$.

**Lemma 2.** *At $\boldsymbol{\theta}_0$, the variance matrix of $\boldsymbol{u}$ is given by*

$$\mathbb{V}ar(\boldsymbol{u}) = \mathbb{E}\left(\boldsymbol{u}\boldsymbol{u}^\top\right) = (\boldsymbol{I}_n + \boldsymbol{C})(\boldsymbol{\Sigma} \otimes \boldsymbol{\Sigma}), \tag{5}$$

*where $\boldsymbol{C}$ is the $n \times n$ commutation matrix, defined by $\boldsymbol{C}\, vec(\boldsymbol{E}) = vec\left(\boldsymbol{E}^\top\right)$ for any $(N - r) \times (N - r)$ matrix $\boldsymbol{E}$ (recall that $n = (N - r)^2$). Moreover, $\|\mathbb{V}ar(\boldsymbol{u})\|_2 \leq 2\|\boldsymbol{\Sigma}\|_2^2 \leq 2\|\boldsymbol{V}\|_2^2$, where $\|\cdot\|_2$ denotes the spectral norm.*

*Proof.* Since $\mathbb{E}(u_i) = 0$, applying Isserlis' theorem to the zero-mean normal vector $\breve{\mathbf{y}}$ yields

$$\begin{aligned}
\mathbb{E}(u_i u_j) &= \mathbb{E}\left(\breve{y}_{k_i}\breve{y}_{l_i}\breve{y}_{k_j}\breve{y}_{l_j}\right) - \Sigma_{k_i l_i}\Sigma_{k_j l_j} \\
&= \Sigma_{k_i l_i}\Sigma_{k_j l_j} + \Sigma_{k_i k_j}\Sigma_{l_i l_j} + \Sigma_{k_i l_j}\Sigma_{l_i k_j} - \Sigma_{k_i l_i}\Sigma_{k_j l_j} \\
&= \Sigma_{k_i k_j}\Sigma_{l_i l_j} + \Sigma_{k_i l_j}\Sigma_{l_i k_j}.
\end{aligned}$$

We now identify these two terms as element $i, j$ of two $n \times n$ matrices. The Kronecker product $\boldsymbol{\Sigma} \otimes \boldsymbol{\Sigma}$ consists of $(N - r) \times (N - r)$ blocks, where block $l, l'$ equals $\Sigma_{ll'}\boldsymbol{\Sigma}$. Under this column-stacking indexing above, the column index selects the block and the row index the position within that block, such that $(\boldsymbol{\Sigma} \otimes \boldsymbol{\Sigma})_{ij} = \Sigma_{l_i l_j}\Sigma_{k_i k_j}$, which is the first term of $\mathbb{E}(u_i u_j)$ above. Next, $\mathbf{C}$ maps the element in position $k, l$ to position $l, k$. Hence, row $i$ of $\mathbf{C}(\boldsymbol{\Sigma} \otimes \boldsymbol{\Sigma})$ equals row $i'$ of $\boldsymbol{\Sigma} \otimes \boldsymbol{\Sigma}$, where $(k_{i'}, l_{i'}) = (l_i, k_i)$, such that

$$\left(\mathbf{C}(\boldsymbol{\Sigma} \otimes \boldsymbol{\Sigma})\right)_{ij} = \Sigma_{l_{i'} l_j}\Sigma_{k_{i'} k_j} = \Sigma_{k_i l_j}\Sigma_{l_i k_j},$$

which is the second term of $\mathbb{E}(u_i u_j)$ above. Adding both parts yields Equation 5.

For the bound, let $\mu_1, \ldots, \mu_{N-r} \geq 0$ denote the eigenvalues of the symmetric positive semidefinite matrix $\boldsymbol{\Sigma}$, with corresponding eigenvectors $\mathbf{a}_1, \ldots, \mathbf{a}_{N-r}$, such that $\|\boldsymbol{\Sigma}\|_2 = \max_k \mu_k$. Since $(\boldsymbol{\Sigma} \otimes \boldsymbol{\Sigma})(\mathbf{a}_k \otimes \mathbf{a}_l) = (\boldsymbol{\Sigma}\mathbf{a}_k) \otimes (\boldsymbol{\Sigma}\mathbf{a}_l) = \mu_k \mu_l (\mathbf{a}_k \otimes \mathbf{a}_l)$, the eigenvalues of $\boldsymbol{\Sigma} \otimes \boldsymbol{\Sigma}$ are the products $\mu_k \mu_l$, and $\|\boldsymbol{\Sigma} \otimes \boldsymbol{\Sigma}\|_2 = \|\boldsymbol{\Sigma}\|_2^2$. Moreover, $\mathbf{C}$ is a permutation matrix and, hence, orthogonal, such that $\|\mathbf{C}\|_2 = 1$. Therefore,

$$\|\mathbb{V}\text{ar}(\mathbf{u})\|_2 \leq (\|\mathbf{I}_n\|_2 + \|\mathbf{C}\|_2)\|\boldsymbol{\Sigma} \otimes \boldsymbol{\Sigma}\|_2 = 2\|\boldsymbol{\Sigma}\|_2^2.$$

Finally, since $\mathbf{K}^\top \mathbf{K} = \mathbf{I}$ implies $\|\mathbf{K}\|_2 = 1$, we have that $\|\boldsymbol{\Sigma}\|_2 = \|\mathbf{K}^\top \mathbf{V} \mathbf{K}\|_2 \leq \|\mathbf{K}\|_2^2 \|\mathbf{V}\|_2 = \|\mathbf{V}\|_2$. $\square$

Now consider element $p, p'$ of $\frac{1}{n}\sum_{i=1}^{n} \mathbf{H}_i u_i$, and let $\mathbf{b}$ denote the $n \times 1$ vector with elements $b_i = (\mathbf{H}_i)_{p,p'}$, such that $\frac{1}{n}\sum_{i=1}^{n} (\mathbf{H}_i)_{p,p'}\, u_i = \frac{1}{n}\mathbf{b}^\top \mathbf{u}$. Since $\mathbf{H}_i$ depends only on quantities that we condition on, $\mathbf{b}$ can be treated as fixed. Let $\tau_H$ denote a positive constant such that

$$\tau_H \geq \max_{i \in \{1, \ldots, n\}} (\mathbf{H}_i)_{p,p'}^2,$$

from this, it follows that $\|\mathbf{b}\|^2 \leq n\tau_H$. Using Lemma 2, we can now find a bound on the variance of $\frac{1}{n}\sum_{i=1}^{n} \mathbf{H}_i u_i$ for element $p, p'$:

$$
\begin{aligned}
\mathbb{V}\text{ar}\left(\frac{1}{n}\sum_{i=1}^{n} \left(\mathbf{H}_i\right)_{p,p'} u_i\right) &= \frac{1}{n^2}\mathbf{b}^\top \mathbb{V}\text{ar}\left(\mathbf{u}\right)\mathbf{b} \\
&\leq \frac{1}{n^2}\left\|\mathbb{V}\text{ar}\left(\mathbf{u}\right)\right\|_2 \left\|\mathbf{b}\right\|^2 \\
&\leq \frac{1}{n^2}\, 2\|\mathbf{\Sigma}\|_2^2\, n\tau_H \\
&= \frac{2\tau_H\|\mathbf{\Sigma}\|_2^2}{\left(N-r\right)^2},
\end{aligned}
$$

where the first inequality follows from the fact that a quadratic form $\mathbf{b}^\top\mathbf{S}\mathbf{b}$ in a symmetric matrix $\mathbf{S}$ is bounded by $\|\mathbf{S}\|_2\|\mathbf{b}\|^2$.

This upper bound tends to zero as $N \to \infty$ (for $r$ fixed), provided that (*i*) $\tau_H$ remains bounded, which requires mild bounds on the elements of the Hessian of each element of $\mathbf{V}$ with respect to $\boldsymbol{\theta}$, and (*ii*) the largest eigenvalue of $\mathbf{\Sigma}$ grows more slowly than $N$, i.e. $\|\mathbf{\Sigma}\|_2 = o\left(N\right)$. Since $\|\mathbf{\Sigma}\|_2 \leq \|\mathbf{V}\|_2$, condition (*ii*) holds if the largest eigenvalue of $\mathbf{V}$ grows more slowly than $N$. Under the additive specification, for instance, $\|\mathbf{V}\|_2 \leq \max_i \left(\mathbf{D}_G\right)_{ii}^2 \|\mathbf{A}\|_2 + \max_i \left(\mathbf{D}_E\right)_{ii}^2$, such that condition (*ii*) is satisfied for bounded moderators, as long as the largest eigenvalue of the GRM grows more slowly than $N$, which is the case for unrelated individuals without pronounced population structure [2].

Since this argument applies to all elements of $\frac{1}{n}\sum_{i=1}^{n} \mathbf{H}_i u_i$, we conclude that $\frac{1}{n}\sum_{i=1}^{n} \mathbf{H}_i u_i \xrightarrow{p} \mathbf{0}$. We can, therefore, formulate the following considerably simpler updating equation (which does not involve second-order derivatives of the regression function):

$$
\boldsymbol{\theta}_{(t+1)} = \boldsymbol{\theta}_{(t)} + \left(\frac{1}{n}\mathbf{J}^\top\mathbf{J}\right)^{-1}\left(\frac{1}{n}\mathbf{J}^\top\left(\mathbf{y}^* - \mathbf{f}\left(\boldsymbol{\theta}_{(t)}\right)\right)\right),
$$

which constitutes a so-called Gauss–Newton regression.

We now have to find efficient expressions for the elements of $\mathbf{J}$ and $\mathbf{y}^* - \mathbf{f}\left(\boldsymbol{\theta}\right)$. Before we do so, first notice that these elements can be written as follows:

$$
\begin{aligned}
\left(\mathbf{J}\right)_{ij} &= \left(\text{vec}\left(\mathbf{K}^\top\frac{\partial \mathbf{V}}{\partial \theta_j}\mathbf{K}\right)\right)_i \text{ and} \\
\left(\mathbf{y}^* - \mathbf{f}\left(\boldsymbol{\theta}\right)\right)_i &= \left(\text{vec}\left(\mathbf{K}^\top\left(\mathbf{y}\mathbf{y}^\top - \mathbf{V}\right)\mathbf{K}\right)\right)_i.
\end{aligned}
$$

The subsequent part about the gradient and Hessian of the SSR is somewhat tedious, and merely serves as proof of the validity of the procedure that enables a speed-up from $\mathcal{O}\left(N^3\right)$ time per iteration to $\mathcal{O}\left(N^2\right)$ time.

[2] The reasoning also holds in case of considerable population structure, provided $\mathbf{X}$ is such that the largest eigenvalue of $\mathbf{\Sigma} = \mathbf{K}^\top\mathbf{V}\mathbf{K}$ grows more slowly than $N$. Under the additive specification, this can be achieved by including as fixed-effect covariates the leading principal components of the GRM (i.e. those with eigenvalues that grow at rate $N$) as well as their interactions with the moderators. The principal components alone are generally not sufficient, because the genetic standard deviations, and hence the leading eigenvectors of $\mathbf{V}$, depend on the moderators.

**Gradient of the SSR.** The $j$-th element of $\mathbf{J}^\top (\mathbf{y}^* - \mathbf{f}(\boldsymbol{\theta}))$ (i.e. corresponding to $\theta_j$) can be written as follows:

$$
\begin{aligned}
\left(\mathbf{J}^\top (\mathbf{y}^* - \mathbf{f}(\boldsymbol{\theta}))\right)_j &= \text{vec}\left(\mathbf{K}^\top \frac{\partial \mathbf{V}}{\partial \theta_j} \mathbf{K}\right)^\top \text{vec}\left(\mathbf{K}^\top \left(\mathbf{y}\mathbf{y}^\top - \mathbf{V}\right) \mathbf{K}\right) \\
&= \text{tr}\left(\mathbf{K}^\top \frac{\partial \mathbf{V}}{\partial \theta_j} \mathbf{K}\mathbf{K}^\top \left(\mathbf{y}\mathbf{y}^\top - \mathbf{V}\right) \mathbf{K}\right) \\
&= \text{tr}\left(\frac{\partial \mathbf{V}}{\partial \theta_j} \mathbf{K}\mathbf{K}^\top \left(\mathbf{y}\mathbf{y}^\top - \mathbf{V}\right) \mathbf{K}\mathbf{K}^\top\right) \\
&= \text{tr}\left(\frac{\partial \mathbf{V}}{\partial \theta_j} \mathbf{K}\mathbf{K}^\top \mathbf{y}\mathbf{y}^\top \mathbf{K}\mathbf{K}^\top\right) - \text{tr}\left(\frac{\partial \mathbf{V}}{\partial \theta_j} \mathbf{K}\mathbf{K}^\top \mathbf{V}\mathbf{K}\mathbf{K}^\top\right) \\
&= \mathbf{y}^\top \frac{\partial \mathbf{V}}{\partial \theta_j} \mathbf{y} - 2\mathbf{y}^\top \frac{\partial \mathbf{V}}{\partial \theta_j} \mathbf{P}\mathbf{P}^\top \mathbf{y} + \mathbf{y}^\top \mathbf{P}\mathbf{P}^\top \frac{\partial \mathbf{V}}{\partial \theta_j} \mathbf{P}\mathbf{P}^\top \mathbf{y} \\
&\quad - \boldsymbol{\iota}^\top \left(\frac{\partial \mathbf{V}}{\partial \theta_j} \circ \mathbf{V}\right) \boldsymbol{\iota} + 2\boldsymbol{\iota}^\top \left(\left(\frac{\partial \mathbf{V}}{\partial \theta_j} \mathbf{P}\right) \circ (\mathbf{V}\mathbf{P})\right) \boldsymbol{\iota} \\
&\quad - \boldsymbol{\iota}^\top \left(\left(\mathbf{P}^\top \frac{\partial \mathbf{V}}{\partial \theta_j} \mathbf{P}\right) \circ \left(\mathbf{P}^\top \mathbf{V}\mathbf{P}\right)\right) \boldsymbol{\iota}.
\end{aligned}
$$

In Table S1, we stated the partial derivatives of $\mathbf{V}$ for both the AS and MS, which we can readily combine with the above expression, for both the unconstrained as well as all constrained models of interest. These partial derivatives can all be obtained in $\mathcal{O}(N^2)$ time (and some in linear time). It follows from the relevant ingredients (e.g. $\mathbf{V}$, its partial derivatives, and so on) that the above expression can also be calculated in $\mathcal{O}(N^2)$ time.

**Hessian of the SSR.** Element $j, k$ of $\mathbf{J}^\top \mathbf{J}$ can be written as follows:

$$
\begin{aligned}
\left(\mathbf{J}^\top \mathbf{J}\right)_{jk} &= \text{vec}\left(\mathbf{K}^\top \frac{\partial \mathbf{V}}{\partial \theta_j} \mathbf{K}\right)^\top \text{vec}\left(\mathbf{K}^\top \frac{\partial \mathbf{V}}{\partial \theta_k} \mathbf{K}\right) \\
&= \text{tr}\left(\frac{\partial \mathbf{V}}{\partial \theta_j} \mathbf{K}\mathbf{K}^\top \frac{\partial \mathbf{V}}{\partial \theta_k} \mathbf{K}\mathbf{K}^\top\right) \\
&= \boldsymbol{\iota}^\top \left(\frac{\partial \mathbf{V}}{\partial \theta_j} \circ \frac{\partial \mathbf{V}}{\partial \theta_k}\right) \boldsymbol{\iota} - 2\boldsymbol{\iota}^\top \left(\left(\frac{\partial \mathbf{V}}{\partial \theta_j} \mathbf{P}\right) \circ \left(\frac{\partial \mathbf{V}}{\partial \theta_k} \mathbf{P}\right)\right) \boldsymbol{\iota} \\
&\quad + \boldsymbol{\iota}^\top \left(\left(\mathbf{P}^\top \frac{\partial \mathbf{V}}{\partial \theta_j} \mathbf{P}\right) \circ \left(\mathbf{P}^\top \frac{\partial \mathbf{V}}{\partial \theta_k} \mathbf{P}\right)\right) \boldsymbol{\iota}.
\end{aligned}
$$

Again, it follows from the relevant ingredients (e.g. $\mathbf{V}$, its partial derivatives, and so on) that the above expression can also be calculated in $\mathcal{O}(N^2)$ time.

Overall, the computation complexity of finding the gradient and Hessian of the SSR, needed to perform an NLS step, is $\mathcal{O}(N^2)$ (assuming that the number of moderators is also a fairly small constant that does not grow with $N$).

**Line Search.** Since HEC estimates can still be imprecise before convergence, some numerical instability may arise, whereby the SSR actually increases for a given update. Therefore, we adjust our updating equation as follows:

$$\boldsymbol{\theta}_{(t+1)} = \boldsymbol{\theta}_{(t)} + \alpha \left( \frac{1}{n} \mathbf{J}^{\top} \mathbf{J} \right)^{-1} \left( \frac{1}{n} \mathbf{J}^{\top} \left( \mathbf{y}^{*} - \mathbf{f} \left( \boldsymbol{\theta}_{(t)} \right) \right) \right), \tag{6}$$

where $\alpha \in (0, 1]$. To find an appropriate value of $\alpha$ efficiently, we first rewrite the loss function (i.e. the SSR) itself as follows:

$$\begin{aligned}
\mathrm{SSR}\left(\boldsymbol{\theta}\right) &= \left(\mathbf{y}^{*} - \mathbf{f}\left(\boldsymbol{\theta}\right)\right)^{\top} \left(\mathbf{y}^{*} - \mathbf{f}\left(\boldsymbol{\theta}\right)\right) \\
&= \left(\text{vec}\left(\mathbf{K}^{\top}\mathbf{y}\mathbf{y}^{\top}\mathbf{K}\right) - \text{vec}\left(\mathbf{K}^{\top}\mathbf{V}\mathbf{K}\right)\right)^{\top} \left(\text{vec}\left(\mathbf{K}^{\top}\mathbf{y}\mathbf{y}^{\top}\mathbf{K}\right) - \text{vec}\left(\mathbf{K}^{\top}\mathbf{V}\mathbf{K}\right)\right) \\
&= \left(\text{vec}\left(\mathbf{K}^{\top}\mathbf{y}\mathbf{y}^{\top}\mathbf{K} - \mathbf{K}^{\top}\mathbf{V}\mathbf{K}\right)\right)^{\top} \left(\text{vec}\left(\mathbf{K}^{\top}\mathbf{y}\mathbf{y}^{\top}\mathbf{K} - \mathbf{K}^{\top}\mathbf{V}\mathbf{K}\right)\right) \\
&= \boldsymbol{\iota}^{\top} \left(\left(\mathbf{K}^{\top}\mathbf{y}\mathbf{y}^{\top}\mathbf{K} - \mathbf{K}^{\top}\mathbf{V}\mathbf{K}\right) \circ \left(\mathbf{K}^{\top}\mathbf{y}\mathbf{y}^{\top}\mathbf{K} - \mathbf{K}^{\top}\mathbf{V}\mathbf{K}\right)\right) \boldsymbol{\iota} \\
&= \text{tr}\left(\left(\mathbf{K}^{\top}\mathbf{y}\mathbf{y}^{\top}\mathbf{K} - \mathbf{K}^{\top}\mathbf{V}\mathbf{K}\right) \left(\mathbf{K}^{\top}\mathbf{y}\mathbf{y}^{\top}\mathbf{K} - \mathbf{K}^{\top}\mathbf{V}\mathbf{K}\right)\right) \\
&= \text{tr}\left(\mathbf{K}^{\top}\mathbf{y}\mathbf{y}^{\top}\mathbf{K}\mathbf{K}^{\top}\mathbf{y}\mathbf{y}^{\top}\mathbf{K}\right) - 2\text{tr}\left(\mathbf{K}^{\top}\mathbf{y}\mathbf{y}^{\top}\mathbf{K}\mathbf{K}^{\top}\mathbf{V}\mathbf{K}\right) + \text{tr}\left(\mathbf{K}^{\top}\mathbf{V}\mathbf{K}\mathbf{K}^{\top}\mathbf{V}\mathbf{K}\right) \\
&= \text{tr}\left(\mathbf{y}^{\top}\mathbf{K}\mathbf{K}^{\top}\mathbf{y}\mathbf{y}^{\top}\mathbf{K}\mathbf{K}^{\top}\mathbf{y}\right) - 2\text{tr}\left(\mathbf{y}^{\top}\mathbf{K}\mathbf{K}^{\top}\mathbf{V}\mathbf{K}\mathbf{K}^{\top}\mathbf{y}\right) + \text{tr}\left(\mathbf{V}\mathbf{K}\mathbf{K}^{\top}\mathbf{V}\mathbf{K}\mathbf{K}^{\top}\right) \\
&= \text{tr}\left(\mathbf{y}^{\top}\mathbf{y}\mathbf{y}^{\top}\mathbf{y}\right) - 2\text{tr}\left(\mathbf{y}^{\top}\mathbf{y}\mathbf{y}^{\top}\mathbf{P}\mathbf{P}^{\top}\mathbf{y}\right) + \text{tr}\left(\mathbf{y}^{\top}\mathbf{P}\mathbf{P}^{\top}\mathbf{y}\mathbf{y}^{\top}\mathbf{P}\mathbf{P}^{\top}\mathbf{y}\right) \\
&\quad - 2\text{tr}\left(\mathbf{y}^{\top}\mathbf{V}\mathbf{y}\right) + 4\text{tr}\left(\mathbf{y}^{\top}\mathbf{P}\mathbf{P}^{\top}\mathbf{V}\mathbf{y}\right) - 2\text{tr}\left(\mathbf{y}^{\top}\mathbf{P}\mathbf{P}^{\top}\mathbf{V}\mathbf{P}\mathbf{P}^{\top}\mathbf{y}\right) \\
&\quad + \text{tr}\left(\mathbf{V}\mathbf{V}\right) - 2\text{tr}\left(\mathbf{V}\mathbf{P}\mathbf{P}^{\top}\mathbf{V}\right) + \text{tr}\left(\mathbf{V}\mathbf{P}\mathbf{P}^{\top}\mathbf{V}\mathbf{P}\mathbf{P}^{\top}\right) \\
&= \mathbf{y}^{\top}\mathbf{y}\mathbf{y}^{\top}\mathbf{y} - 2\mathbf{y}^{\top}\mathbf{y}\mathbf{y}^{\top}\mathbf{P}\mathbf{P}^{\top}\mathbf{y} + \mathbf{y}^{\top}\mathbf{P}\mathbf{P}^{\top}\mathbf{y}\mathbf{y}^{\top}\mathbf{P}\mathbf{P}^{\top}\mathbf{y} \\
&\quad - 2\mathbf{y}^{\top}\mathbf{V}\mathbf{y} + 4\mathbf{y}^{\top}\mathbf{P}\mathbf{P}^{\top}\mathbf{V}\mathbf{y} - 2\mathbf{y}^{\top}\mathbf{P}\mathbf{P}^{\top}\mathbf{V}\mathbf{P}\mathbf{P}^{\top}\mathbf{y} \\
&\quad + \boldsymbol{\iota}^{\top}\left(\mathbf{V} \circ \mathbf{V}\right)\boldsymbol{\iota} - 2\boldsymbol{\iota}^{\top}\left(\left(\mathbf{V}\mathbf{P}\right) \circ \left(\mathbf{V}\mathbf{P}\right)\right)\boldsymbol{\iota} + \boldsymbol{\iota}^{\top}\left(\left(\mathbf{P}^{\top}\mathbf{V}\mathbf{P}\right) \circ \left(\mathbf{P}^{\top}\mathbf{V}\mathbf{P}\right)\right)\boldsymbol{\iota}.
\end{aligned}$$

The time complexity of calculating the SSR is thus $\mathcal{O}\left(N^2\right)$. Therefore, for each distinct value of $\alpha$ being evaluated, we require a calculation that has the same time complexity as a complete update itself. Therefore, we do no wish to spend too much CPU time on tuning $\alpha$.

We accomplish this by the following simple bisection approach:

1. Initialise at $\alpha = 1$.

2. Evaluate SSR for $\boldsymbol{\theta}_{(t+1)}$ as defined in Equation 6.

3. If SSR for $\boldsymbol{\theta}_{(t+1)}$ exceeds SSR for $\boldsymbol{\theta}_{(t)}$: set $\alpha \leftarrow \frac{\alpha}{2}$, and go back to Step 2.

4. Else: return $\boldsymbol{\theta}_{(t+1)}$, the corresponding SSR, and quantities obtained when calculating SSR for $\boldsymbol{\theta}_{(t+1)}$ (e.g. $\mathbf{V}$) which can be recycled in the next HEC iteration.

For technical reasons that are explained in the subsequent part about HEC regression under linear constraints, the bisection approach is skipped in that fist iteration. If 20 subsequent bisection steps do not improve the SSR, HEC terminates.

**HEC Regression under Linear Constraints.** Users can specify linear constraints of the form:

$$\mathbf{W}\boldsymbol{\theta} - \mathbf{v} = \mathbf{0},$$

where $\mathbf{W}$ is an $R \times P$ matrix, with $R \leq P$ and $\text{rank}(\mathbf{W}) = R$. That is, $\mathbf{W}$ should have full rank. This requirement can be expressed more intuitively in this context as follows: none of the linear constraints is implied by all the other linear constraints combined and there should be at least one point $\boldsymbol{\theta} \in \mathbb{R}^P$ such that all linear constraints are satisfied.

For such models, the Lagrangian for the sum of squared residuals can be written as:

$$\mathcal{L}(\boldsymbol{\theta}, \boldsymbol{\lambda}) = \frac{1}{n} (\mathbf{y}^* - \mathbf{f}(\boldsymbol{\theta}))^\top (\mathbf{y}^* - \mathbf{f}(\boldsymbol{\theta})) + (\mathbf{W}\boldsymbol{\theta} - \mathbf{v})^\top \boldsymbol{\lambda},$$

where $\boldsymbol{\lambda}$ is an $R$-dimensional vector of Lagrange multipliers (LMs). These can readily be implemented in the NLS framework, by recognising that

$$
\begin{aligned}
\nabla \mathcal{L}\left(\boldsymbol{\theta}_{(t)}, \boldsymbol{\lambda}_{(t)}\right) &= \begin{pmatrix} -\frac{2}{n}\mathbf{J}^\top \left(\mathbf{y}^* - \mathbf{f}\left(\boldsymbol{\theta}_{(t)}\right)\right) + \mathbf{W}^\top \boldsymbol{\lambda}_{(t)} \\ \mathbf{W}\boldsymbol{\theta}_{(t)} - \mathbf{v} \end{pmatrix} \text{ and} \\
\nabla^2 \mathcal{L}\left(\boldsymbol{\theta}_{(t)}, \boldsymbol{\lambda}_{(t)}\right) &= \begin{pmatrix} \frac{2}{n}\mathbf{J}^\top \mathbf{J} - \frac{2}{n}\sum_{i=1}^{n} \mathbf{H}_i u_i & \mathbf{W}^\top \\ \mathbf{W} & \mathbf{0} \end{pmatrix}.
\end{aligned}
$$

Assuming the null hypothesis (i.e. the linear constraints) hold true, we again have that $\frac{2}{n}\sum_{i=1}^{n} \mathbf{H}_i u_i$ tends to zero asymptotically for $\boldsymbol{\theta}_{(t)}$ around $\boldsymbol{\theta}$. Hence, the HEC updating equation under linear constraints is given by:

$$
\begin{aligned}
\begin{pmatrix} \boldsymbol{\theta}_{(t+1)} \\ \boldsymbol{\lambda}_{(t+1)} \end{pmatrix} = \begin{pmatrix} \boldsymbol{\theta}_{(t)} \\ \boldsymbol{\lambda}_{(t)} \end{pmatrix} &+ \begin{pmatrix} \frac{1}{n}\mathbf{J}^\top \mathbf{J} & \frac{1}{2}\mathbf{W}^\top \\ \frac{1}{2}\mathbf{W} & \mathbf{0} \end{pmatrix}^{-1} \\
&\cdot \begin{pmatrix} \frac{1}{n}\mathbf{J}^\top \left(\mathbf{y}^* - \mathbf{f}\left(\boldsymbol{\theta}_{(t)}\right)\right) - \frac{1}{2}\mathbf{W}^\top \boldsymbol{\lambda}_{(t)} \\ -\frac{1}{2}\left(\mathbf{W}\boldsymbol{\theta}_{(t)} - \mathbf{v}\right) \end{pmatrix}.
\end{aligned}
$$

These changes in the updating equation are negligible. That is, the updating equation for the unconstrained problem is readily modified into an updating equation for the constrained model. We initialise the LMs at zero. That is, we set $\boldsymbol{\lambda}_{(0)} = \mathbf{0}$.

Notice that HEB estimates used as starting point for HEC estimation typically do not satisfy the linear constraints. Therefore, in the first HEC iteration, the Lagrangian may actually increase, as an increase in SSR may be inevitable to satisfy the constraints for the first time, and that increase is desirable in such case. However, increases in the Lagrangian combine poorly with the bisection approach that we added for numerical stability, as that seeks a step size that strictly decreases the Lagrangian. Thus, in the first HEC step bisection *must* be skipped.

However, as we will now show, after a single complete HEC step, (1) the updated estimates are in complete compliance with the linear constraints even if the previous estimates were not in compliance, and, thus, (2) any subsequent HEC steps will keep estimates in accordance with the linear constraints. Thus, after that first complete HEC step, the value of the Lagrangian *de facto* only depends on the SSR.

Therefore, after that first full iteration, each reasonable update should only decrease the Lagrangian, making bisection a fair approach indeed, after that first iteration, provided one additional condition holds true, *viz*. given a current set of estimates $\boldsymbol{\theta}_{(t)}$ and updated estimates $\boldsymbol{\theta}_{(t+1)}$, which both satisfy the constraints, any convex combination of the two also satisfies the constraints, thus guaranteeing bisection continues to satisfy the constraints. We will now also show that condition always holds true.

**Lemma 3.** *A single HEC step from $\boldsymbol{\theta}_{(t+1)}$ to $\boldsymbol{\theta}_{(t)}$, without any line search, guarantees $\boldsymbol{\theta}_{(t+1)}$ satisfies the constraints. That is, $\mathbf{W}\boldsymbol{\theta}_{(t+1)} - \mathbf{v} = \mathbf{0}$, even if $\boldsymbol{\theta}_{(t)}$ does not satisfy those constraints.*

*Proof.* Define $\mathbf{H} = \frac{2}{n}\mathbf{J}^\top\mathbf{J}$ and $\mathbf{g} = -\frac{2}{n}\mathbf{J}^\top\left(\mathbf{y}^* - \mathbf{f}\left(\boldsymbol{\theta}_{(t)}\right)\right)$, then the HEC updating equation under linear constraints can be written as follows:

$$
\begin{pmatrix} \boldsymbol{\theta}_{(t+1)} \\ \boldsymbol{\lambda}_{(t+1)} \end{pmatrix} = \begin{pmatrix} \boldsymbol{\theta}_{(t)} \\ \boldsymbol{\lambda}_{(t)} \end{pmatrix} - \begin{pmatrix} \mathbf{H} & \mathbf{W}^\top \\ \mathbf{W} & \mathbf{0} \end{pmatrix}^{-1} \begin{pmatrix} \mathbf{g} + \mathbf{W}^\top\boldsymbol{\lambda}_{(t)} \\ \mathbf{W}\boldsymbol{\theta}_{(t)} - \mathbf{v} \end{pmatrix}.
$$

Using properties of block matrices, we can write the inverse in this updating equation as follows:

$$
\begin{aligned}
&\begin{pmatrix} \mathbf{H} & \mathbf{W}^\top \\ \mathbf{W} & \mathbf{0} \end{pmatrix}^{-1} \\
&= \begin{pmatrix} \mathbf{H}^{-1} - \mathbf{H}^{-1}\mathbf{W}^\top\left(\mathbf{W}\mathbf{H}^{-1}\mathbf{W}^\top\right)^{-1}\mathbf{W}\mathbf{H}^{-1} & \mathbf{H}^{-1}\mathbf{W}^\top\left(\mathbf{W}\mathbf{H}^{-1}\mathbf{W}^\top\right)^{-1} \\ \left(\mathbf{W}\mathbf{H}^{-1}\mathbf{W}^\top\right)^{-1}\mathbf{W}\mathbf{H}^{-1} & -\left(\mathbf{W}\mathbf{H}^{-1}\mathbf{W}^\top\right)^{-1} \end{pmatrix}.
\end{aligned}
$$

Thus, the updating equation in terms of $\boldsymbol{\theta}_{(t+1)}$ can be written as follows:

$$
\begin{aligned}
\boldsymbol{\theta}_{(t+1)} = \boldsymbol{\theta}_{(t)} &- \left(\mathbf{H}^{-1} - \mathbf{H}^{-1}\mathbf{W}^\top\left(\mathbf{W}\mathbf{H}^{-1}\mathbf{W}^\top\right)^{-1}\mathbf{W}\mathbf{H}^{-1}\right)\left(\mathbf{g} + \mathbf{W}^\top\boldsymbol{\lambda}_{(t)}\right) \\
&- \mathbf{H}^{-1}\mathbf{W}^\top\left(\mathbf{W}\mathbf{H}^{-1}\mathbf{W}^\top\right)^{-1}\left(\mathbf{W}\boldsymbol{\theta}_{(t)} - \mathbf{v}\right).
\end{aligned}
$$

Notice that $\boldsymbol{\theta}_{(t+1)}$ satisfies the constraints if and only if $\mathbf{W}\boldsymbol{\theta}_{(t+1)} = \mathbf{v}$. Thus, with this expression for $\boldsymbol{\theta}_{(t+1)}$ in hand, let us evaluate $\mathbf{W}\boldsymbol{\theta}_{(t+1)}$:

$$
\begin{aligned}
\mathbf{W}\boldsymbol{\theta}_{(t+1)} &= \mathbf{W}\boldsymbol{\theta}_{(t)} - \left(\mathbf{W}\mathbf{H}^{-1} - \mathbf{W}\mathbf{H}^{-1}\mathbf{W}^\top\left(\mathbf{W}\mathbf{H}^{-1}\mathbf{W}^\top\right)^{-1}\mathbf{W}\mathbf{H}^{-1}\right)\left(\mathbf{g} + \mathbf{W}^\top\boldsymbol{\lambda}_{(t)}\right) \\
&\quad - \mathbf{W}\mathbf{H}^{-1}\mathbf{W}^\top\left(\mathbf{W}\mathbf{H}^{-1}\mathbf{W}^\top\right)^{-1}\left(\mathbf{W}\boldsymbol{\theta}_{(t)} - \mathbf{v}\right) \\
&= \mathbf{W}\boldsymbol{\theta}_{(t)} - \left(\mathbf{W}\mathbf{H}^{-1} - \mathbf{W}\mathbf{H}^{-1}\right)\left(\mathbf{g} + \mathbf{W}^\top\boldsymbol{\lambda}_{(t)}\right) - \left(\mathbf{W}\boldsymbol{\theta}_{(t)} - \mathbf{v}\right) \\
&= \mathbf{W}\boldsymbol{\theta}_{(t)} - \mathbf{0}\left(\mathbf{g} + \mathbf{W}^\top\boldsymbol{\lambda}_{(t)}\right) - \left(\mathbf{W}\boldsymbol{\theta}_{(t)} - \mathbf{v}\right) \\
&= \mathbf{W}\boldsymbol{\theta}_{(t)} - \mathbf{W}\boldsymbol{\theta}_{(t)} + \mathbf{v} \\
&= \mathbf{v}.
\end{aligned}
$$

$\square$

**Lemma 4.** *Given that both $\boldsymbol{\theta}_{(t)}$ and $\boldsymbol{\theta}_{(t+1)} = \boldsymbol{\theta}_{(t)} + \boldsymbol{\delta}_{(t)}$ satisfy all linear constraints, where $\boldsymbol{\delta}_{(t)}$ denotes the update in iteration $t$, then any set of estimates of the form $\boldsymbol{\theta}^*_{(t+1)} = \boldsymbol{\theta}_{(t)} + \alpha\boldsymbol{\delta}_{(t)}$, where $\alpha \in \mathbb{R}$, also satisfies all linear constraints.*

*Proof.* First, notice that $\boldsymbol{\theta}^*_{(t+1)}$ satisfies the constraints if and only if $\mathbf{W}\boldsymbol{\theta}^*_{(t+1)} = \mathbf{v}$. Second, notice that $\mathbf{W}\boldsymbol{\theta}_{(t)} = \mathbf{v}$ and $\mathbf{W}\boldsymbol{\theta}_{(t+1)} = \mathbf{v}$, since both these estimates are assumed to satisfy the constraints.

We rewrite $\boldsymbol{\delta}_{(t)}$ as follows:

$$
\boldsymbol{\delta}_{(t)} = \boldsymbol{\theta}_{(t+1)} - \boldsymbol{\theta}_{(t)}.
$$

Using this formulation, we can write $\boldsymbol{\theta}^*_{(t+1)}$ as follows:

$$
\begin{aligned}
\boldsymbol{\theta}^*_{(t+1)} &= \boldsymbol{\theta}_{(t)} + \alpha\left(\boldsymbol{\theta}_{(t+1)} - \boldsymbol{\theta}_{(t)}\right) \\
&= (1 - \alpha)\,\boldsymbol{\theta}_{(t)} + \alpha\boldsymbol{\theta}_{(t+1)}.
\end{aligned}
$$

Finally, we evaluate $\mathbf{W}\boldsymbol{\theta}^*_{(t+1)}$ using this formulation of $\boldsymbol{\theta}^*_{(t+1)}$:

$$
\begin{aligned}
\mathbf{W}\boldsymbol{\theta}^*_{(t+1)} &= \mathbf{W}\left((1-\alpha)\,\boldsymbol{\theta}_{(t)} + \alpha\boldsymbol{\theta}_{(t+1)}\right) \\
&= \left((1-\alpha)\,\mathbf{W}\boldsymbol{\theta}_{(t)} + \alpha\mathbf{W}\boldsymbol{\theta}_{(t+1)}\right) \\
&= \left((1-\alpha)\,\mathbf{v} + \alpha\mathbf{v}\right) \\
&= \mathbf{v}.
\end{aligned}
$$

$\square$

Since any bisection update can be written in the form $\boldsymbol{\theta}^*_{(t+1)} = \boldsymbol{\theta}_{(t)} + \alpha\boldsymbol{\delta}_{(t)}$, this implies that an estimator obtained from HEC estimation with bisection search will also comply with the constraints, as long as $\boldsymbol{\theta}_{(t)}$ satisfies the constraints, which is guaranteed after a single complete HEC step.

**Convergence.** We deem HEC to have converged if the length of the gradient of Lagrangian is sufficiently small. However, the gradient of the Lagrangian scales with the phenotypic variance. More specifically, the magnitude of the elements of $\nabla\mathcal{L}$ scale with $\left(\sigma_y^2\right)^2$, where $\sigma_y^2$ denotes the average phenotypic variance. In addition, when assessing convergence, we want to rescale the gradient vector to take the number of parameters and LMs in account.

Taking both considerations into account, we define HEC to have converged if

$$
\sqrt{\frac{1}{P}\left(\nabla\mathcal{L}\right)^\top\left(\nabla\mathcal{L}\right)} < \left(\widehat{\sigma}_y^2\right)^2 \cdot 10^{-8} \vee \left(\frac{|\mathcal{L} - \mathcal{L}_{old}|}{\max\{\mathcal{L}_{old}, 10^{-300}\}} < 10^{-8} \wedge t > 1\right),
$$

where $\widehat{\sigma}_y^2 = \frac{1}{N-r}\mathbf{y}^\top\mathbf{K}\mathbf{K}^\top\mathbf{y} = \frac{1}{N-r}\left(\mathbf{y}^\top\mathbf{y} - \mathbf{y}^\top\mathbf{P}\mathbf{P}^\top\mathbf{y}\right)$. That is, the root mean square deviation from zero of the gradient vector of the Lagrangian should be less than one part in a hundred million, rescaled to take the phenotypic variance into account, or the change in the Lagrangian should be too small after the first iteration (after which all constraints are met).

**Rank Deficient Hessian of the SSR.** Matrix $\frac{2}{n}\mathbf{J}^\top\mathbf{J}$ plays a pivotal role in the updating equation for both constrained and unconstrained models. However, in some cases this matrix may be close to rank deficient. In those cases, we bend $\frac{2}{n}\mathbf{J}^\top\mathbf{J}$ to have sufficiently large eigenvalues to yield numerical stability. Like with the gradient, the magnitude of the elements of $\frac{2}{n}\mathbf{J}^\top\mathbf{J}$, and thereby the magnitude of the eigenvalues, is also expected to scale with $\left(\sigma_y^2\right)^2$. Thus, the degree to which this matrix is close to being rank deficient is also defined in a manner that takes the phenotypic variance into account.

More specifically, we deem the matrix to be rank deficient if its lowest eigenvalue $\lambda_{min}$ is less than $\left(\widehat{\sigma}_y^2\right)^2 \cdot 10^{-6}$. In such cases, we replace $\frac{2}{n}\mathbf{J}^\top\mathbf{J}$ by

$$
(1-\alpha)\left(\frac{2}{n}\mathbf{J}^\top\mathbf{J}\right) + \alpha\mathbf{I}, \text{ where } \alpha = \max\left\{\min\left\{\frac{\left(\widehat{\sigma}_y^2\right)^2 \cdot 10^{-6} - \lambda_{min}}{1 - \lambda_{min}}, 1\right\}, 0\right\}.
$$

This approach to bending $\frac{2}{n}\mathbf{J}^\top\mathbf{J}$ ensures that HEC is still guaranteed to satisfy all linear constraints completely after one full iteration, and continues to do so in subsequent iterations, even if those later iterations have step sizes of less than one, due to the bisection algorithm. In case $\alpha$ attains its highest possible value of one, the HEC step effectively reverts to a gradient descent step, under linear constraints.

##### A.2.2 One-Step Efficient Estimation

For the single Newton step we need the gradient and AI matrix of the log-likelihood. After the Newton step, we require the log-likelihood and AI matrix for inferences (e.g. the log-likelihood to perform LRTs and the AI matrix to estimate the variance matrix of the OSE estimates). Thus we focus on all three: the log-likelihood, its gradient, and the AI matrix. But we first need the following lemma for our implementation of OSE estimation in G×E-REML:

**Lemma 5.** *Restricted maximum likelihood (REML) estimation with fixed-effect covariates $\mathbf{X}$ is equivalent to REML with $\mathbf{P}$ as fixed-effect covariates, where $\mathbf{P}$ is an orthonormal basis for the column space of $\mathbf{X}$.*

*Proof.* By definition, the columns of $\mathbf{P}$ and $\mathbf{X}$ span exactly the same subspace of $\mathbb{R}^N$ and thus have the same left null space. $\square$

**Efficient Likelihood.** Under the model in Equation 1 and Lemma 5, the REML log-likelihood (without constraints) can be written as follows:

$$\ell^*\left(\boldsymbol{\theta}\right) = -\frac{1}{2}\left(\left(N-r\right)\log\left(2\pi\right) + \log\left|\mathbf{V}\right| + \log\left|\mathbf{P}^\top\mathbf{V}^{-1}\mathbf{P}\right| - \log\left|\mathbf{P}^\top\mathbf{P}\right| + \mathbf{y}^\top\mathbf{M}\mathbf{y}\right),$$

where $\mathbf{M} = \mathbf{V}^{-1} - \mathbf{V}^{-1}\mathbf{P}\left(\mathbf{P}^\top\mathbf{V}^{-1}\mathbf{P}\right)^{-1}\mathbf{P}^\top\mathbf{V}^{-1}$ and $r$ is the rank of $\mathbf{X}$. In line with notation in previous subsections, $\mathbf{V}$ depends on parameters $\boldsymbol{\theta}$. Since, $\mathbf{P}^\top\mathbf{P} = \mathbf{I}_r$, it follows that $\log\left|\mathbf{P}^\top\mathbf{P}\right| = 0$. Hence, the log-likelihood can be written as follows:

$$\ell^*\left(\boldsymbol{\theta}\right) = -\frac{1}{2}\left(\left(N-r\right)\log\left(2\pi\right) + \log\left|\mathbf{V}\right| + \log\left|\mathbf{P}^\top\mathbf{V}^{-1}\mathbf{P}\right| + \mathbf{y}^\top\mathbf{M}\mathbf{y}\right). \tag{7}$$

For numerical precision, we scale the log-likelihood down by a factor $N$. That is, we seek to optimise $\ell\left(\boldsymbol{\theta}\right)$ which is defined as $N^{-1}\ell^*\left(\boldsymbol{\theta}\right)$, and which can, thus, be written as follows:

$$\ell\left(\boldsymbol{\theta}\right) = -\frac{1}{2}\left(\frac{N-r}{N}\log\left(2\pi\right) + \frac{1}{N}\log\left|\mathbf{V}\right| + \frac{1}{N}\log\left|\mathbf{P}^\top\mathbf{V}^{-1}\mathbf{P}\right| + \frac{1}{N}\mathbf{y}^\top\mathbf{M}\mathbf{y}\right).$$

We assume that we are able to calculate $\log\left|\mathbf{V}\right|$ and $\mathbf{V}^{-1}$ in any given iteration[3]. These operations require $\mathcal{O}\left(N^3\right)$ time.

Given that log-determinant and inverse, we calculate the following quantities:

- $\widetilde{\mathbf{y}} = \mathbf{V}^{-1}\mathbf{y}$ in $\mathcal{O}\left(N^2\right)$ additional time;
- $\widetilde{\mathbf{P}} = \mathbf{V}^{-1}\mathbf{P}$ in $\mathcal{O}\left(KN^2\right)$ additional time;
- $\mathbf{U} = \mathbf{P}^\top\widetilde{\mathbf{P}}$ in $\mathcal{O}\left(NK^2\right)$ additional time;
- $\mathbf{S} = \mathbf{U}^{-1}$ in $\mathcal{O}\left(K^3\right)$ additional time;

[3] We use a recursive algorithm to calculate $\log\left|\mathbf{V}\right|$ and $\mathbf{V}^{-1}$ jointly, enabling us to obtain these results for up to $N \approx 50$k individuals on a fairly large machine (e.g. with 64GB of RAM). Moreover, for numerical precision, we calculate the logarithm of the determinant of each relevant matrix as the sum of the logarithm of its eigenvalues.

- $\widehat{\mathbf{y}} = \left(\widetilde{\mathbf{P}}\left(\mathbf{S}\left(\mathbf{P}^\top\widetilde{\mathbf{y}}\right)\right)\right)$ (efficient order of multiplication indicated by parentheses) in $\mathcal{O}(NK)$ additional time;
- $\mathbf{e} = \widetilde{\mathbf{y}} - \widehat{\mathbf{y}}$ in $\mathcal{O}(N)$ additional time.

Importantly, notice that $\mathbf{e} = \mathbf{My}$. Similarly, notice that $\log\left|\mathbf{P}^\top\mathbf{V}^{-1}\mathbf{P}\right|$ is simply $\log|U|$. Thus, given $\mathbf{V}^{-1}$, we can obtain $\mathbf{My}$ and $\log\left|\mathbf{P}^\top\mathbf{V}^{-1}\mathbf{P}\right|$ in $\mathcal{O}(KN^2)$ time. Therefore, calculation of $\mathbf{V}^{-1}$ and $\log|\mathbf{V}|$ are the bottleneck.

**Efficient Gradient.** For the gradient, we have that

$$\partial\ell = \frac{1}{2N}\mathbf{y}^\top\mathbf{M}\partial\mathbf{VMy} - \frac{1}{2N}\mathrm{tr}\left(\mathbf{M}\partial\mathbf{V}\right). \tag{8}$$

We, thus, need the following components:

- $\mathrm{tr}\left(\mathbf{M}\partial\mathbf{V}\right)$;
- $\mathbf{y}^\top\mathbf{M}\partial\mathbf{VMy}$.

First, notice that $\mathbf{y}^\top\mathbf{M}\partial\mathbf{VMy} = \mathbf{e}^\top\partial\mathbf{Ve}$. Second, notice that

$$\begin{aligned}
\mathrm{tr}\left(\mathbf{M}\partial\mathbf{V}\right) &= \mathrm{tr}\left(\mathbf{V}^{-1}\partial\mathbf{V}\right) - \mathrm{tr}\left(\widetilde{\mathbf{P}}\mathbf{S}\widetilde{\mathbf{P}}^\top\partial\mathbf{V}\right) \\
&= \boldsymbol{\iota}^\top\left(\mathbf{V}^{-1}\circ\partial\mathbf{V}\right)\boldsymbol{\iota} - \mathrm{tr}\left(\mathbf{S}\widetilde{\mathbf{P}}^\top\partial\mathbf{V}\widetilde{\mathbf{P}}\right) \\
&= \boldsymbol{\iota}^\top\left(\mathbf{V}^{-1}\circ\partial\mathbf{V}\right)\boldsymbol{\iota} - \boldsymbol{\iota}^\top\left(\mathbf{S}\circ\left(\widetilde{\mathbf{P}}^\top\partial\mathbf{V}\widetilde{\mathbf{P}}\right)\right)\boldsymbol{\iota},
\end{aligned}$$

Given $\partial\mathbf{V}$ (which can be obtained in $\mathcal{O}(N^2)$ time) and the inverse of $\mathbf{V}$ from before, the term $\boldsymbol{\iota}^\top\left(\mathbf{S}\circ\left(\widetilde{\mathbf{P}}^\top\partial\mathbf{V}\widetilde{\mathbf{P}}\right)\right)\boldsymbol{\iota}$ can be calculated in $\mathcal{O}(KN^2)$ time and the term $\boldsymbol{\iota}^\top\left(\mathbf{V}^{-1}\circ\partial\mathbf{V}\right)\boldsymbol{\iota}$ in $\mathcal{O}(N^2)$ time. Moreover, since $\mathbf{y}^\top\mathbf{M}\partial\mathbf{VMy}$ can be written as $\mathbf{e}^\top\partial\mathbf{Ve}$, where we already have $\partial\mathbf{V}$ and $\mathbf{e}$ at our disposal, the additional calculation requires $\mathcal{O}(N^2)$.

Overall, given $\mathbf{V}^{-1}$, the additional cost of calculating a single element of the gradient is $\mathcal{O}(KN^2)$ (i.e. given that we already calculated everything needed for the log-likelihood). Since the unconstrained model has $2M$ parameters, the gradient as whole requires an additional $\mathcal{O}(MKN^2)$ time. Assuming $MK \ll N$, this still leaves the bottleneck (i.e. calculating the log-determinant and inverse of $\mathbf{V}$) unchanged at $\mathcal{O}(N^3)$.

**Efficient AI Matrix.** In line with the work by Gilmour et al. (1995), second-order derivatives have a negligible impact on the theoretical AI matrix, due to two relatively small terms cancelling out in expectation[4]. Thus, overloading notation a bit (since $i$ previously was an index for individuals), element $i,j$ of the AI matrix (corresponding to the $i$-th and $j$-th parameter), also scaled down by a factor $N$, is given by:

$$\left(\overline{\mathcal{I}}\right)_{ij} = \frac{1}{2N}\mathbf{y}^\top\mathbf{M}\frac{\partial\mathbf{V}}{\partial\theta_i}\mathbf{M}\frac{\partial\mathbf{V}}{\partial\theta_j}\mathbf{My}. \tag{9}$$

[4] For further discussion, see Supplementary Note 1 in the Supplementary Information of De Vlaming et al. (2021).

As a result, to obtain the AI matrix, we only have to calculate this quantity for each pair of parameters (so $\mathcal{O}\left(M^2\right)$ combinations in total). Notice that this expression can be rewritten as follows:

$$
\begin{aligned}
\mathbf{y}^\top \mathbf{M} \frac{\partial \mathbf{V}}{\partial \theta_i} \mathbf{M} \frac{\partial \mathbf{V}}{\partial \theta_j} \mathbf{M}\mathbf{y} &= \mathbf{e}_i^\top \widetilde{\mathbf{e}}_j, \text{ where} \\
\mathbf{e}_j &= \frac{\partial \mathbf{V}}{\partial \theta_j} \mathbf{e} \text{ and} \\
\widetilde{\mathbf{e}}_j &= \mathbf{M}\mathbf{e}_j.
\end{aligned}
$$

Calculation of $\mathbf{e}_j$ requires $\mathcal{O}\left(N^2\right)$ time per parameter, and hence $\mathcal{O}\left(MN^2\right)$ time in total. Next, to get $\widetilde{\mathbf{e}}_j = \mathbf{M}\mathbf{e}_j$, we use the same efficient strategy that we used to obtain $\mathbf{e} = \mathbf{M}\mathbf{y}$, yielding the relevant vectors in $\mathcal{O}\left(MN^2\right)$ additional time. With these vectors in place, we only need to $\mathcal{O}\left(M^2\right)$ dot products between vectors with $N$ elements, yielding an additional CPU time of $\mathcal{O}\left(NM^2\right)$ to obtain the AI matrix.

In conclusion, given the quantities already calculated to obtain the gradient, the complete AI matrix can be obtained in $\mathcal{O}\left(MN^2\right)$ additional time. Hence, the overall complexity of the log-likelihood, its gradient, and AI matrix is dwarfed by the calculation of the log-determinant and inverse of $\mathbf{V}$. Thus, our algorithm requires $\mathcal{O}\left(N^3\right)$ time.

**Updating Equation.** Letting $\overline{\mathcal{I}}$ denote the $P \times P$ AI matrix, and $\mathbf{g}$ the $P \times 1$ gradient, the Newton update to obtain the OSE estimate $\widehat{\boldsymbol{\theta}}_{OSE}$ from the HEC estimate $\widehat{\boldsymbol{\theta}}_{HEC}$ is given by:

$$
\widehat{\boldsymbol{\theta}}_{OSE} = \widehat{\boldsymbol{\theta}}_{HEC} + \overline{\mathcal{I}}^{-1}\mathbf{g}. \tag{10}
$$

**REML under Linear Constraints.** In case the null hypothesis enforces linear constraints, the REML procedure needs to be modified in a manner that is consistent with how we enforced those constraints in HEC estimation. More specifically, given REML log-likelihood $\ell(\boldsymbol{\theta})$ (i.e. scaled down by a factor $N$, as outlined previously), the corresponding Lagrangian can be written as follows:

$$
\mathcal{L}\left(\boldsymbol{\theta}, \boldsymbol{\lambda}\right) = \ell(\boldsymbol{\theta}) + \left(\mathbf{W}\boldsymbol{\theta} - \mathbf{v}\right)^\top \boldsymbol{\lambda},
$$

where $\boldsymbol{\lambda}$ is an $R$-dimensional vector of LMs.

Although these LMs are numerically not necessarily the same as those obtained from HEC estimation, we will now show that, since the HEC estimates satisfy all constraints, the value of those LMs themselves are irrelevant for the update in this single Newton step. In fact, the Newton update, in terms of $\boldsymbol{\theta}$, can be written altogether without LMs, starting from the HEC estimates. Therefore, the validity of our OSE approach is not affected by the fact that we do not know the LMs for the Lagrangian REML log-likelihood that should serve as a consistent starting point. In other words, all that matters is that, under the null hypothesis, HEC delivers a consistent estimator of $\boldsymbol{\theta}$.

First, notice that the gradient of the Lagrangian can be written as follows:

$$
\nabla \mathcal{L}\left(\boldsymbol{\theta}, \boldsymbol{\lambda}\right) = \left( \begin{array}{c} \nabla \ell(\boldsymbol{\theta}) + \mathbf{W}^\top \boldsymbol{\lambda} \\ \mathbf{W}\boldsymbol{\theta} - \mathbf{v} \end{array} \right),
$$

where $\nabla \ell(\boldsymbol{\theta})$ denotes the gradient of the REML log-likelihood (also scaled down by a factor $N$).

Similarly, the Hessian of the Lagrangian is given by

$$\nabla^2 \mathcal{L}\left(\boldsymbol{\theta}, \boldsymbol{\lambda}\right) = \begin{pmatrix} \nabla^2 \ell(\boldsymbol{\theta}) & \mathbf{W}^\top \\ \mathbf{W} & \mathbf{0} \end{pmatrix}.$$

As per usual, we replace $\nabla^2 \ell(\boldsymbol{\theta})$ by minus the AI matrix. In other words,

$$\nabla^2 \mathcal{L}\left(\boldsymbol{\theta}, \boldsymbol{\lambda}\right) \approx \begin{pmatrix} -\overline{\mathcal{I}} & \mathbf{W}^\top \\ \mathbf{W} & \mathbf{0} \end{pmatrix},$$

where $\overline{\mathcal{I}}$ denotes the AI matrix (also scaled down by a factor $N$). The corresponding updating equation is given by:

$$\begin{pmatrix} \widehat{\boldsymbol{\theta}}_{OSE} \\ \widehat{\boldsymbol{\lambda}}_{OSE} \end{pmatrix} = \begin{pmatrix} \widehat{\boldsymbol{\theta}}_{HEC} \\ \widehat{\boldsymbol{\lambda}} \end{pmatrix} - \begin{pmatrix} -\overline{\mathcal{I}} & \mathbf{W}^\top \\ \mathbf{W} & \mathbf{0} \end{pmatrix}^{-1} \begin{pmatrix} \nabla \ell(\widehat{\boldsymbol{\theta}}_{HEC}) + \mathbf{W}^\top \widehat{\boldsymbol{\lambda}} \\ \mathbf{W} \widehat{\boldsymbol{\theta}}_{HEC} - \mathbf{v} \end{pmatrix}.$$

Let us now re-arrange this updating equation. First, notice that since the starting point (i.e. the HEC estimates) satisfies the constraints, we have that $\mathbf{W}\widehat{\boldsymbol{\theta}}_{HEC} - \mathbf{v} = \mathbf{0}$. Thus,

$$\begin{pmatrix} \widehat{\boldsymbol{\theta}}_{OSE} \\ \widehat{\boldsymbol{\lambda}}_{OSE} \end{pmatrix} = \begin{pmatrix} \widehat{\boldsymbol{\theta}}_{HEC} \\ \widehat{\boldsymbol{\lambda}} \end{pmatrix} - \begin{pmatrix} -\overline{\mathcal{I}} & \mathbf{W}^\top \\ \mathbf{W} & \mathbf{0} \end{pmatrix}^{-1} \begin{pmatrix} \nabla \ell(\widehat{\boldsymbol{\theta}}_{HEC}) + \mathbf{W}^\top \widehat{\boldsymbol{\lambda}} \\ \mathbf{0} \end{pmatrix},$$

where $\widehat{\boldsymbol{\lambda}}$ denote the optimal LMs for the REML log-likelihood, under the HEC estimates for $\boldsymbol{\theta}$ as starting point.

In addition, careful inspection of the inverse of block matrices, reveals that

$$\begin{pmatrix} -\overline{\mathcal{I}} & \mathbf{W}^\top \\ \mathbf{W} & \mathbf{0} \end{pmatrix}^{-1} = \begin{pmatrix} -\overline{\mathcal{I}}^{-1} + \overline{\mathcal{I}}^{-1} \mathbf{W}^\top \left( \mathbf{W} \overline{\mathcal{I}}^{-1} \mathbf{W}^\top \right)^{-1} \mathbf{W} \overline{\mathcal{I}}^{-1} & \overline{\mathcal{I}}^{-1} \mathbf{W}^\top \left( \mathbf{W} \overline{\mathcal{I}}^{-1} \mathbf{W}^\top \right)^{-1} \\ \left( \mathbf{W} \overline{\mathcal{I}}^{-1} \mathbf{W}^\top \right)^{-1} \mathbf{W} \overline{\mathcal{I}}^{-1} & \left( \mathbf{W} \overline{\mathcal{I}}^{-1} \mathbf{W}^\top \right)^{-1} \end{pmatrix}.$$

Combining terms, we have that the update itself can be written as follows:

$$-\begin{pmatrix} -\overline{\mathcal{I}} & \mathbf{W}^\top \\ \mathbf{W} & \mathbf{0} \end{pmatrix}^{-1} \begin{pmatrix} \nabla \ell(\boldsymbol{\theta}) + \mathbf{W}^\top \boldsymbol{\lambda} \\ \mathbf{0} \end{pmatrix} = \begin{pmatrix} \left( \overline{\mathcal{I}}^{-1} - \overline{\mathcal{I}}^{-1} \mathbf{W}^\top \left( \mathbf{W} \overline{\mathcal{I}}^{-1} \mathbf{W}^\top \right)^{-1} \mathbf{W} \overline{\mathcal{I}}^{-1} \right) \left( \nabla \ell(\widehat{\boldsymbol{\theta}}_{HEC}) + \mathbf{W}^\top \widehat{\boldsymbol{\lambda}} \right) \\ -\left( \mathbf{W} \overline{\mathcal{I}}^{-1} \mathbf{W}^\top \right)^{-1} \mathbf{W} \overline{\mathcal{I}}^{-1} \left( \nabla \ell(\widehat{\boldsymbol{\theta}}_{HEC}) + \mathbf{W}^\top \widehat{\boldsymbol{\lambda}} \right) \end{pmatrix}.$$

Since, after this last step, we only care about the resulting value for $\widehat{\boldsymbol{\theta}}_{OSE}$, let us focus on the corresponding $P$ elements of the update. Those elements, are given by

$$\left( \overline{\mathcal{I}}^{-1} - \overline{\mathcal{I}}^{-1} \mathbf{W}^\top \left( \mathbf{W} \overline{\mathcal{I}}^{-1} \mathbf{W}^\top \right)^{-1} \mathbf{W} \overline{\mathcal{I}}^{-1} \right) \left( \nabla \ell(\widehat{\boldsymbol{\theta}}_{HEC}) + \mathbf{W}^\top \widehat{\boldsymbol{\lambda}} \right).$$

Notice that

$$
\begin{aligned}
&\left(\overline{\mathcal{I}}^{-1} - \overline{\mathcal{I}}^{-1}\mathbf{W}^\top \left(\mathbf{W}\overline{\mathcal{I}}^{-1}\mathbf{W}^\top\right)^{-1} \mathbf{W}\overline{\mathcal{I}}^{-1}\right) \mathbf{W}^\top \widehat{\boldsymbol{\lambda}} \\
&= \overline{\mathcal{I}}^{-1}\mathbf{W}^\top \widehat{\boldsymbol{\lambda}} - \overline{\mathcal{I}}^{-1}\mathbf{W}^\top \left(\mathbf{W}\overline{\mathcal{I}}^{-1}\mathbf{W}^\top\right)^{-1} \mathbf{W}\overline{\mathcal{I}}^{-1}\mathbf{W}^\top \widehat{\boldsymbol{\lambda}} \\
&= \overline{\mathcal{I}}^{-1}\mathbf{W}^\top \widehat{\boldsymbol{\lambda}} - \overline{\mathcal{I}}^{-1}\mathbf{W}^\top \widehat{\boldsymbol{\lambda}} \\
&= \mathbf{0}.
\end{aligned}
$$

Hence, the update for $\widehat{\boldsymbol{\theta}}_{OSE}$ compared to $\widehat{\boldsymbol{\theta}}_{HEC}$ reduces to

$$
\overline{\mathcal{I}}^{-1}\nabla\ell\left(\widehat{\boldsymbol{\theta}}_{HEC}\right) - \overline{\mathcal{I}}^{-1}\mathbf{W}^\top \left(\mathbf{W}\overline{\mathcal{I}}^{-1}\mathbf{W}^\top\right)^{-1} \mathbf{W}\overline{\mathcal{I}}^{-1}\nabla\ell\left(\widehat{\boldsymbol{\theta}}_{HEC})\right).
$$

Combining all the pieces, we have

$$
\widehat{\boldsymbol{\theta}}_{OSE} = \widehat{\boldsymbol{\theta}}_{HEC} + \overline{\mathcal{I}}^{-1}\nabla\ell\left(\widehat{\boldsymbol{\theta}}_{HEC}\right) - \overline{\mathcal{I}}^{-1}\mathbf{W}^\top \left(\mathbf{W}\overline{\mathcal{I}}^{-1}\mathbf{W}^\top\right)^{-1} \mathbf{W}\overline{\mathcal{I}}^{-1}\nabla\ell\left(\widehat{\boldsymbol{\theta}}_{HEC})\right). \tag{11}
$$

Notice that $\overline{\mathcal{I}}^{-1}\nabla\ell\left(\widehat{\boldsymbol{\theta}}_{HEC}\right)$ is equivalent to the update that would have been obtained under an AI Newton step without constraints, while

$$
-\overline{\mathcal{I}}^{-1}\mathbf{W}^\top \left(\mathbf{W}\overline{\mathcal{I}}^{-1}\mathbf{W}^\top\right)^{-1} \mathbf{W}\overline{\mathcal{I}}^{-1}\nabla\ell\left(\widehat{\boldsymbol{\theta}}_{HEC})\right) \tag{12}
$$

is effectively a correction term which ensures the estimates still satisfy the constraints after the update. Importantly, this update is completely independent from the numerical values of the LMs.

For completeness, notice that the updating equation implies

$$
\widehat{\boldsymbol{\lambda}}_{OSE} = -\left(\mathbf{W}\overline{\mathcal{I}}^{-1}\mathbf{W}^\top\right)^{-1} \mathbf{W}\overline{\mathcal{I}}^{-1}\nabla\ell\left(\widehat{\boldsymbol{\theta}}_{HEC})\right). \tag{13}
$$

That is, even the updated LMs after the single REML step do no longer depend on the LMs from HEC estimation.

**Link between HEC, REML, and Generalised NLS.** Effectively, both HEC and REML boil down to a set of moment conditions. Specifically, for HEC, while rearranging the gradient of the SSR, we discover that one formulation of the problem is the objective to find $\boldsymbol{\theta}$ such that for $j = 1, \ldots, P$:

$$
\text{tr}\left(\left(\mathbf{K}^\top \frac{\partial \mathbf{V}}{\partial \theta_j}\mathbf{K}\right)\left(\mathbf{K}^\top \left(\mathbf{y}\mathbf{y}^\top - \mathbf{V}\right)\mathbf{K}\right)\right) = 0, \tag{14}
$$

which is equivalent to saying that the vectorisation of $\mathbf{K}^\top \frac{\partial \mathbf{V}}{\partial \theta_j}\mathbf{K}$ should be orthogonal to that of $\mathbf{K}^\top \left(\mathbf{y}\mathbf{y}^\top - \mathbf{V}\right)\mathbf{K}$.

For REML, the first-order conditions can be stated as follows: the objective is to find $\boldsymbol{\theta}$ such that for $j = 1, \ldots, P$:

$$\mathbf{y}^\top \mathbf{M} \frac{\partial \mathbf{V}}{\partial \theta_j} \mathbf{M} \mathbf{y} - \text{tr}\left( \mathbf{M} \frac{\partial \mathbf{V}}{\partial \theta_j} \right) = 0. \tag{15}$$

At first glance, these seem like very different expressions. However, following (Searle et al., 1992, p. 451-452), using the fact that

$$\mathbf{M} = \mathbf{K} \left( \mathbf{K}^\top \mathbf{V} \mathbf{K} \right)^{-1} \mathbf{K}^\top, \tag{16}$$

and defining $\boldsymbol{\Sigma} = \mathbf{K}^\top \mathbf{V} \mathbf{K}$, we can re-arrange the first-order conditions for REML as follows:

$$\begin{aligned}
&\mathbf{y}^\top \mathbf{M} \frac{\partial \mathbf{V}}{\partial \theta_j} \mathbf{M} \mathbf{y} - \text{tr}\left( \mathbf{M} \frac{\partial \mathbf{V}}{\partial \theta_j} \right) \\
&= \text{tr}\left( \mathbf{y}^\top \mathbf{M} \frac{\partial \mathbf{V}}{\partial \theta_j} \mathbf{M} \mathbf{y} \right) - \text{tr}\left( \mathbf{M} \frac{\partial \mathbf{V}}{\partial \theta_j} \right) \\
&= \text{tr}\left( \mathbf{y}^\top \mathbf{K} \left( \mathbf{K}^\top \mathbf{V} \mathbf{K} \right)^{-1} \mathbf{K}^\top \frac{\partial \mathbf{V}}{\partial \theta_j} \mathbf{K} \left( \mathbf{K}^\top \mathbf{V} \mathbf{K} \right)^{-1} \mathbf{K}^\top \mathbf{y} \right) - \text{tr}\left( \mathbf{K} \left( \mathbf{K}^\top \mathbf{V} \mathbf{K} \right)^{-1} \mathbf{K}^\top \frac{\partial \mathbf{V}}{\partial \theta_j} \right) \\
&= \text{tr}\left( \boldsymbol{\Sigma}^{-1} \mathbf{K}^\top \frac{\partial \mathbf{V}}{\partial \theta_j} \mathbf{K} \boldsymbol{\Sigma}^{-1} \mathbf{K}^\top \mathbf{y} \mathbf{y}^\top \mathbf{K} \right) - \text{tr}\left( \boldsymbol{\Sigma}^{-1} \mathbf{K}^\top \frac{\partial \mathbf{V}}{\partial \theta_j} \mathbf{K} \right) \\
&= \text{tr}\left( \boldsymbol{\Sigma}^{-1} \mathbf{K}^\top \frac{\partial \mathbf{V}}{\partial \theta_j} \mathbf{K} \boldsymbol{\Sigma}^{-1} \mathbf{K}^\top \mathbf{y} \mathbf{y}^\top \mathbf{K} - \boldsymbol{\Sigma}^{-1} \mathbf{K}^\top \frac{\partial \mathbf{V}}{\partial \theta_j} \mathbf{K} \right) \\
&= \text{tr}\left( \boldsymbol{\Sigma}^{-1} \mathbf{K}^\top \frac{\partial \mathbf{V}}{\partial \theta_j} \mathbf{K} \boldsymbol{\Sigma}^{-1} \left( \mathbf{K}^\top \mathbf{y} \mathbf{y}^\top \mathbf{K} - \boldsymbol{\Sigma} \right) \right) \\
&= \text{tr}\left( \left( \boldsymbol{\Sigma}^{-\frac{1}{2}} \mathbf{K}^\top \frac{\partial \mathbf{V}}{\partial \theta_j} \mathbf{K} \boldsymbol{\Sigma}^{-\frac{1}{2}} \right) \left( \boldsymbol{\Sigma}^{-\frac{1}{2}} \mathbf{K}^\top \left( \mathbf{y} \mathbf{y}^\top - \mathbf{V} \right) \mathbf{K} \boldsymbol{\Sigma}^{-\frac{1}{2}} \right) \right) = 0,
\end{aligned}$$

which is equivalent to stating that the vectorisation of $\boldsymbol{\Sigma}^{-\frac{1}{2}} \mathbf{K}^\top \frac{\partial \mathbf{V}}{\partial \theta_j} \mathbf{K} \boldsymbol{\Sigma}^{-\frac{1}{2}}$ should be orthogonal to that of $\boldsymbol{\Sigma}^{-\frac{1}{2}} \mathbf{K}^\top \left( \mathbf{y} \mathbf{y}^\top - \mathbf{V} \right) \mathbf{K} \boldsymbol{\Sigma}^{-\frac{1}{2}}$. This statement is highly similar to the orthogonality requirement of HEC, with the exception that we take a linear transformation of observations in accordance with the inverse of the implied variance matrix $\mathbf{K}^\top \mathbf{V} \mathbf{K} = \boldsymbol{\Sigma}$. Thus, the REML estimate is equivalent to a generalised nonlinear least squares estimate, which can be obtained through iterative feasible generalised nonlinear least squares.

An interesting observation is that REML effectively down-weights observations with a rather large implied variance, thus making it less sensitive to outliers, in terms of the predicted variance, conditional on the moderators. This insight suggests a rather crude strategy to make HEC and REML yield even more similar results, namely changing the HEC updating equation as follows:

$$\boldsymbol{\theta}_{(t+1)} = \boldsymbol{\theta}_{(t)} + \alpha \left( \frac{1}{n} \mathbf{J}^\top \mathbf{D}_W \mathbf{J} \right)^{-1} \left( \frac{1}{n} \mathbf{J}^\top \mathbf{D}_W \left( \mathbf{y}^* - \mathbf{f}\left( \boldsymbol{\theta}_{(t)} \right) \right) \right), \tag{17}$$

where $\mathbf{D}_W$ is diagonal weights matrix, where the diagonal elements corresponding to element $i, j$ in $\mathbf{K}^\top \mathbf{V} \mathbf{K}$ is given by

$$\frac{1}{\left( \mathbf{K}^\top \mathbf{V} \mathbf{K} \right)_{ii} \left( \mathbf{K}^\top \mathbf{V} \mathbf{K} \right)_{jj}}. \tag{18}$$

This approach is akin to the iterative feasible generalised nonlinear least squares (and hence REML approach) outlined previously. However, the latter variation on HEC just assigns weights based on the reciprocal of diagonal elements of $\mathbf{K}^\top\mathbf{V}\mathbf{K}$ rather than that the inverse of that full matrix.

Moreover, analogous weighting can be applied to the HEC updating equation under linear constraints, since the weights only appear in the $\mathbf{J}^\top\mathbf{J}$ and $\mathbf{J}^\top\left(\mathbf{y}^* - \mathbf{f}\left(\boldsymbol{\theta}_{(t)}\right)\right)$ terms.

##### A.2.3 Inferences

**Likelihood-Ratio Test.** Since the OSE approach yields estimates exactly satisfying the constraints, we can directly use the Lagrangian to calculate likelihood-ratio test (LRT) statistics (since $(\mathbf{W}\boldsymbol{\theta} - \mathbf{v})^\top \boldsymbol{\lambda} = 0$ at those coordinates). However, we must take care to correct for the scaling by factor $N$.

Consider we have two models, where the model under the null hypothesis is nested within the model under the alternative hypothesis (e.g. the effects of one specific moderator are assumed to be zero under the null, while its effects are nonzero under the alternative). Letting $\mathcal{L}_0$ (resp. $\mathcal{L}_A$) denote the value of the Lagrangian after OSE for the model under the null (alternative) hypothesis, then the following LRT statistic follows a $\chi^2$ distribution with $R$ degrees of freedom under the null hypothesis, where $R$ is the number of constraints:

$$\text{LRT} = 2N\left(\mathcal{L}_A - \mathcal{L}_0\right). \tag{19}$$

For models with equal heritability across environments, compared to an unconstrained model, $R = M - 1$. For models that impose linear constraints on the parameters, we simply have $R$ being equal to the number of constraints in $\mathbf{W}\boldsymbol{\theta} = \mathbf{v}$, provided that $\mathbf{W}$ has rank $R$.

**Standard Errors.** After the single Newton step, a similar argument can be applied to show that the standard errors constructed from the AI matrix do not depend on the numerical values of the LMs either. That is, letting $\overline{\mathcal{I}}$ now denote the AI matrix evaluated at $\widehat{\boldsymbol{\theta}}_{OSE}$ (still scaled down by a factor $N$), we have that

$$\widehat{\mathbb{V}\text{ar}}\left(\widehat{\boldsymbol{\theta}}_{OSE}\right) = \frac{1}{N}\overline{\mathcal{I}}^{-1} - \frac{1}{N}\overline{\mathcal{I}}^{-1}\mathbf{W}^\top\left(\mathbf{W}\overline{\mathcal{I}}^{-1}\mathbf{W}^\top\right)^{-1}\mathbf{W}\overline{\mathcal{I}}^{-1}. \tag{20}$$

In case there are no constraints, the second term simply drops out, yielding $\widehat{\mathbb{V}\text{ar}}\left(\widehat{\boldsymbol{\theta}}_{OSE}\right) = \frac{1}{N}\overline{\mathcal{I}}^{-1}$.

**Standard Errors for Equal Heritability across Environments.** Let $\widehat{s}$ denote the MLE estimate of $s$ and $\widehat{\mathbb{V}\text{ar}}\left(\widehat{s}\right)$ the estimated variance of $\widehat{s}$. Then the corresponding estimator of $h^2$ is given by:

$$\widehat{h}^2 = \frac{1}{\widehat{s}^2 + 1}.$$

The estimated variance of $\widehat{h}^2$ according to the delta method is given by

$$\widehat{\mathbb{V}\text{ar}}\left(\widehat{h}^2\right) = \frac{4\widehat{s}^2\widehat{\mathbb{V}\text{ar}}\left(\widehat{s}\right)}{\left(\widehat{s}^2 + 1\right)^4}.$$

In terms of standard errors, after some rewriting, we obtain the following (more intuitive) expression:

$$\mathrm{SE}\left(\widehat{h}^2\right) = \frac{2}{\widehat{s}} \widehat{h}^2 \left(1 - \widehat{h}^2\right) \mathrm{SE}\left(\widehat{s}\right).$$

##### A.2.4 Average Partial Effects

In addition to quantifying the standard errors of parameter estimates (and that of $\widehat{h}^2$ when heritability is equal across environments), we are also interested in quantifying the so-called average partial effect (APE) of each moderator on the genetic variance and the APE of each moderator on the environmental variance and the corresponding standard errors.

Before continuing, let us introduce some additional notation. Let $\widehat{\boldsymbol{\gamma}}$ (resp. $\widehat{\boldsymbol{\eta}}$ or $\widehat{s}$) denote the OSE estimate of $\boldsymbol{\gamma}$ ($\boldsymbol{\eta}$ or $s$). Moreover, let $\widehat{\mathbf{D}}_G^2$ (resp. $\widehat{\mathbf{D}}_E^2$) denote diagonal matrices with the corresponding estimates of individual-specific genetic (environmental) variance on the diagonal. Recall that for the model with equal heritability across environments, the simplest formulation of such a model states $\widehat{\mathbf{D}}_E = \widehat{s}\widehat{\mathbf{D}}_G$. In addition, this subsection involves several block vectors which can be hard to grasp without additional notation. We separate between input elements (which can themselves be either vectors or scalars) using vertical lines in case of row vectors and horizontal lines in case of column vectors.

Regardless of whether the AS or MS is used, the partial effect of moderator $j$ on the genetic variance of individual $i$ can be written as follows:

$$\mathsf{PE}_{ij}^{G} = \frac{\partial \left(\widehat{\mathbf{D}}_G^2\right)_{ii}}{\partial z_{ij}}, \tag{21}$$

where $\left(\widehat{\mathbf{D}}_G^2\right)_{ii}$ denotes the $i$-th diagonal element from $\widehat{\mathbf{D}}_G^2$ and $z_{ij}$ the element in row $i$ and column $j$ of $\mathbf{Z}$. Similarly, the partial effect of moderator $j$ on the environmental variance of individual $i$ can be written as follows:

$$\mathsf{PE}_{ij}^{E} = \frac{\partial \left(\widehat{\mathbf{D}}_E^2\right)_{ii}}{\partial z_{ij}}, \tag{22}$$

where $\left(\widehat{\mathbf{D}}_E^2\right)_{ii}$ denotes the $i$-th diagonal element from $\widehat{\mathbf{D}}_E^2$. Moreover, in case of equal heritability by setting $\mathbf{D}_E = s\mathbf{D}_G$, we have that

$$\mathsf{PE}_{ij}^{E,\text{ equal } h^2} = \widehat{s}^2 \frac{\partial \left(\widehat{\mathbf{D}}_G^2\right)_{ii}}{\partial z_{ij}}. \tag{23}$$

**APEs for the AS.** For the AS, the resulting APE of moderator $j$ on the genetic variance can be written as follows:

$$
\begin{align}
\text{APE}_j^G &= \frac{1}{N}\sum_{i=1}^{N} \text{PE}_{ij}^G \tag{24} \\
&= \frac{1}{N}\sum_{i=1}^{N} \frac{\partial \left(\widehat{\mathbf{D}}_G^2\right)_{ii}}{\partial z_{ij}} \tag{25} \\
&= \frac{1}{N}\sum_{i=1}^{N} \frac{\partial \left(\widehat{\mathbf{D}}_G\right)_{ii}^2}{\partial z_{ij}} \tag{26} \\
&= \frac{2}{N}\sum_{i=1}^{N} \left(\widehat{\mathbf{D}}_G\right)_{ii} \frac{\partial \left(\widehat{\mathbf{D}}_G\right)_{ii}}{\partial z_{ij}} \tag{27} \\
&= \frac{2}{N}\sum_{i=1}^{N} \mathbf{z}_i^\top \widehat{\boldsymbol{\gamma}} \frac{\partial \mathbf{z}_i^\top \widehat{\boldsymbol{\gamma}}}{\partial z_{ij}} \tag{28} \\
&= \frac{2}{N}\sum_{i=1}^{N} \mathbf{z}_i^\top \widehat{\boldsymbol{\gamma}} \widehat{\gamma}_j \tag{29} \\
&= 2\left(\frac{1}{N}\sum_{i=1}^{N} \mathbf{z}_i^\top\right) \widehat{\boldsymbol{\gamma}} \widehat{\gamma}_j \tag{30} \\
&= 2\overline{\mathbf{z}}^\top \widehat{\boldsymbol{\gamma}} \widehat{\gamma}_j, \tag{31}
\end{align}
$$

where $\overline{\mathbf{z}}$ where denotes the $M$-dimensional sample mean vector of the moderators. In other words, the APE of moderator $j$ on the genetic variance can be interpreted as the marginal effect of that moderator on the genetic variance for an average individual (i.e. for whom the the value of moderator $k$ equals the sample mean of that moderator, and that holding true for each moderator).

Variance rules reveal that

$$
\widehat{\mathbb{V}\text{ar}}\left(\text{APE}_j^G\right) = 4\overline{\mathbf{z}}^\top \widehat{\mathbb{V}\text{ar}}\left(\widehat{\boldsymbol{\gamma}}\widehat{\gamma}_j\right)\overline{\mathbf{z}}, \tag{32}
$$

where, using the delta method, we have

$$
\begin{align}
\widehat{\mathbb{V}\text{ar}}\left(\widehat{\boldsymbol{\gamma}}\widehat{\gamma}_j\right) &= \mathbf{B}_j \widehat{\mathbb{V}\text{ar}}\left(\widehat{\boldsymbol{\gamma}}\right) \mathbf{B}_j^\top, \text{ where} \tag{33} \\
\mathbf{B}_j &= \widehat{\gamma}_j \mathbf{I}_M + \left(\ \mathbf{0}_{M\times(j-1)} \mid \widehat{\boldsymbol{\gamma}} \mid \mathbf{0}_{M\times(M-j)}\ \right). \tag{34}
\end{align}
$$

Similarly, the APE of moderator $j$ on the environmental variance is given by:

$$
\text{APE}_j^E = 2\overline{\mathbf{z}}^\top \widehat{\boldsymbol{\eta}} \widehat{\eta}_j, \tag{35}
$$

for which the variance is as follows:

$$\widehat{\mathbb{V}\text{ar}}\left(\text{APE}_j^E\right) = 4\overline{\mathbf{z}}^\top \widehat{\mathbb{V}\text{ar}}\left(\widehat{\boldsymbol{\eta}}\widehat{\eta}_j\right)\overline{\mathbf{z}}, \text{ where} \tag{36}$$

$$\widehat{\mathbb{V}\text{ar}}\left(\widehat{\boldsymbol{\eta}}\widehat{\eta}_j\right) = \mathbf{C}_j \widehat{\mathbb{V}\text{ar}}\left(\widehat{\boldsymbol{\eta}}\right)\mathbf{C}_j^\top, \text{ where} \tag{37}$$

$$\mathbf{C}_j = \widehat{\eta}_j \mathbf{I}_M + \left(\ \mathbf{0}_{M\times(j-1)} \mid \widehat{\boldsymbol{\eta}} \mid \mathbf{0}_{M\times(M-j)}\ \right). \tag{38}$$

Finally, under equal heritability across environments, we have

$$\text{APE}_j^{E,\text{ equal } h^2} = 2\overline{\mathbf{z}}^\top \widehat{\boldsymbol{\gamma}}\widehat{\gamma}_j\widehat{s}^2, \tag{39}$$

for which the variance is as follows:

$$\widehat{\mathbb{V}\text{ar}}\left(\text{APE}_j^{E,\text{ equal } h^2}\right) = 4\overline{\mathbf{z}}^\top \widehat{\mathbb{V}\text{ar}}\left(\widehat{\boldsymbol{\gamma}}\widehat{\gamma}_j\widehat{s}^2\right)\overline{\mathbf{z}}, \text{ where} \tag{40}$$

$$\widehat{\mathbb{V}\text{ar}}\left(\widehat{\boldsymbol{\gamma}}\widehat{\gamma}_j\widehat{s}^2\right) = \widetilde{\mathbf{B}}_j \widehat{\mathbb{V}\text{ar}}\left(\begin{pmatrix} \widehat{\gamma}_1 \\ \vdots \\ \widehat{\gamma}_M \\ \widehat{s} \end{pmatrix}\right)\widetilde{\mathbf{B}}_j^\top, \text{ where} \tag{41}$$

$$\widetilde{\mathbf{B}}_j = \left(\ \widehat{s}^2\mathbf{B}_j \mid 2\widehat{s}\widehat{\gamma}_j\widehat{\boldsymbol{\gamma}}\ \right). \tag{42}$$

**APEs for the MS.** Given the nature of the MS, instead of considering the arithmetic mean of partial effects across observations, we consider a signed geometric mean. By taking such a signed geometric average partial effect (SGAPE), we obtain an average partial effect that also has a very straightforward interpretation.

To show the necessity of SGAPE instead of a geometric average partial effect (GAPE), let us first study the GAPE of moderator $j$ on genetic variance. This GAPE can be written as follows:

$$
\begin{align}
\text{GAPE}_j^G &= \left( \prod_{i=1}^{N} \text{PE}_{ij}^G \right)^{\frac{1}{N}} \tag{43} \\
&= \left( \prod_{i=1}^{N} \frac{\partial \left( \widehat{\mathbf{D}}_G^2 \right)_{ii}}{\partial z_{ij}} \right)^{\frac{1}{N}} \tag{44} \\
&= \left( \prod_{i=1}^{N} \frac{\partial \left( \widehat{\mathbf{D}}_G \right)_{ii}^2}{\partial z_{ij}} \right)^{\frac{1}{N}} \tag{45} \\
&= 2 \left( \prod_{i=1}^{N} \left( \widehat{\mathbf{D}}_G \right)_{ii} \frac{\partial \left( \widehat{\mathbf{D}}_G \right)_{ii}}{\partial z_{ij}} \right)^{\frac{1}{N}} \tag{46} \\
&= 2 \left( \prod_{i=1}^{N} e^{2 \mathbf{z}_i^\top \widehat{\boldsymbol{\gamma}}} \widehat{\gamma}_j \right)^{\frac{1}{N}} \tag{47} \\
&= 2 \left( \widehat{\gamma}_j^N \right)^{\frac{1}{N}} \left( \prod_{i=1}^{N} e^{2 \mathbf{z}_i^\top \widehat{\boldsymbol{\gamma}}} \right)^{\frac{1}{N}} \tag{48} \\
&= 2 \left( \widehat{\gamma}_j^N \right)^{\frac{1}{N}} e^{2 \overline{\mathbf{z}}^\top \widehat{\boldsymbol{\gamma}}} \tag{49} \\
&= 2 \left( \widehat{\gamma}_j^N \right)^{\frac{1}{N}} \left( e^{\overline{\mathbf{z}}^\top \widehat{\boldsymbol{\gamma}}} \right)^2 \tag{50} \\
&= \begin{cases} 2 \widehat{\gamma}_j \left( e^{\overline{\mathbf{z}}^\top \widehat{\boldsymbol{\gamma}}} \right)^2 & \text{if } N \text{ is uneven,} \\ 2 \left| \widehat{\gamma}_j \right| \left( e^{\overline{\mathbf{z}}^\top \widehat{\boldsymbol{\gamma}}} \right)^2 & \text{if } N \text{ is even.} \end{cases} \tag{51}
\end{align}
$$

Thus, the sign of $\widehat{\gamma}_j$ is only preserved when $N$ is uneven. However, we always want to preserve the sign of $\widehat{\gamma}_j$. After all, under the MS, a negative $\widehat{\gamma}_j$ means higher values for the $m$-th moderator always decrease genetic variance. And conversely, a positive coefficient means higher values for that moderator always increase genetic variance. Thus, we consider a variation on GAPE that preserves the sign of the coefficient, which we refer to as SGAPE, which is hence defined as follows:

$$
\text{SGAPE}_j^G = 2 \widehat{\gamma}_j \left( e^{\overline{\mathbf{z}}^\top \widehat{\boldsymbol{\gamma}}} \right)^2. \tag{52}
$$

This is equivalent to first taking a geometric average of absolute partial effects, and then giving the result the same sign as that of $\widehat{\gamma}_j$.

Effectively, SGAPE is also an average partial effect, but then in terms of a geometric mean that preserves the sign of $\widehat{\gamma}_j$. Importantly, like the APE for the AS, SGAPE for the MS has the nice interpretation of reflecting the marginal effect of the $m$-th moderator on the genetic variance for an individual with an average value for each moderator.

Using the delta method, we find that

$$\widehat{\mathbb{V}\text{ar}}\left(\text{SGAPE}_j^G\right) = \mathbf{b}_j^\top \widehat{\mathbb{V}\text{ar}}\left(\widehat{\boldsymbol{\gamma}}\right)\mathbf{b}_j, \text{ where} \tag{53}$$

$$\mathbf{b}_j = \left(e^{\overline{\mathbf{z}}^\top \widehat{\boldsymbol{\gamma}}}\right)^2 \left(4\widehat{\gamma}_j\overline{\mathbf{z}} + \left(\begin{array}{c} \mathbf{0}_{(j-1)\times 1} \\ \hline 2 \\ \hline \mathbf{0}_{(M-j)\times 1} \end{array}\right)\right). \tag{54}$$

In terms of the SGAPE of moderator $j$ on the environmental variance, we have

$$\text{SGAPE}_j^E = 2\widehat{\eta}_j\left(e^{\overline{\mathbf{z}}^\top \widehat{\boldsymbol{\eta}}}\right)^2, \text{ where} \tag{55}$$

$$\widehat{\mathbb{V}\text{ar}}\left(\text{SGAPE}_j^E\right) = \mathbf{c}_j^\top \widehat{\mathbb{V}\text{ar}}\left(\widehat{\boldsymbol{\eta}}\right)\mathbf{c}_j, \text{ where} \tag{56}$$

$$\mathbf{c}_j = \left(e^{\overline{\mathbf{z}}^\top \widehat{\boldsymbol{\eta}}}\right)^2 \left(4\widehat{\eta}_j\overline{\mathbf{z}} + \left(\begin{array}{c} \mathbf{0}_{(j-1)\times 1} \\ \hline 2 \\ \hline \mathbf{0}_{(M-j)\times 1} \end{array}\right)\right). \tag{57}$$

Finally, for the SGAPE of moderator $j$ on the environmental variance under equal heritability, we have

$$\text{SGAPE}_j^{E,\text{ equal } h^2} = 2\widehat{s}^2\widehat{\gamma}_j\left(e^{\overline{\mathbf{z}}^\top \widehat{\boldsymbol{\gamma}}}\right)^2, \text{ where} \tag{58}$$

$$\widehat{\mathbb{V}\text{ar}}\left(\text{SGAPE}_j^{E,\text{ equal } h^2}\right) = \widetilde{\mathbf{b}}_j^\top \widehat{\mathbb{V}\text{ar}}\left(\left(\begin{array}{c} \widehat{\gamma}_1 \\ \vdots \\ \widehat{\gamma}_M \\ \widehat{s} \end{array}\right)\right)\widetilde{\mathbf{b}}_j, \text{ where} \tag{59}$$

$$\widetilde{\mathbf{b}}_j = \left(\begin{array}{c} \widehat{s}^2\mathbf{b}_j \\ \hline 4\widehat{s}\widehat{\gamma}_j\left(e^{\overline{\mathbf{z}}^\top \widehat{\boldsymbol{\gamma}}}\right)^2 \end{array}\right). \tag{60}$$

#### A.3 Prediction Tools

Here, we outline how predictions of variances as well as breeding values (individual profiles) and error terms can be obtained from the G×E-REML model.

##### A.3.1 Profile Prediction

Many cases can be conceived in which we want to be able to predict the genetic and environmental variance as well as the SNP-based heritability of an individual with a particular profile in terms of the moderators. For example, we may want to predict these quantities as the age of an individual increases (e.g. when age and age squared have been used as moderators in the model), while keeping all other moderators at the same level (i.e. *ceteris paribus*). Such predictions should be accompanied by standard errors, allowing users to construct confidence interval. G×E-REML readily allows users to generate such predictions and corresponding standard errors, once a model has been estimated.

**Prediction under the AS.** Given a $M \times 1$ vector of moderator values $\mathbf{z}$[5], the predicted genetic and environmental variance and the SNP-based heritability are as follows:

$$\widehat{v}_G = \left(\mathbf{z}^\top \widehat{\boldsymbol{\gamma}}\right)^2, \tag{61}$$

$$\widehat{v}_E = \left(\mathbf{z}^\top \widehat{\boldsymbol{\eta}}\right)^2, \text{ and} \tag{62}$$

$$\widehat{h}_2 = \frac{\left(\mathbf{z}^\top \widehat{\boldsymbol{\gamma}}\right)^2}{\left(\mathbf{z}^\top \widehat{\boldsymbol{\gamma}}\right)^2 + \left(\mathbf{z}^\top \widehat{\boldsymbol{\eta}}\right)^2}, \tag{63}$$

where the corresponding standard errors, according to the delta method, are as follows:

$$\mathrm{SE}\left(\widehat{v}_G\right) = 2\sqrt{\widehat{v}_G}\sqrt{\mathbf{z}^\top \widehat{\mathbb{V}\text{ar}}\left(\widehat{\boldsymbol{\gamma}}\right)\mathbf{z}}, \tag{64}$$

$$\mathrm{SE}\left(\widehat{v}_E\right) = 2\sqrt{\widehat{v}_E}\sqrt{\mathbf{z}^\top \widehat{\mathbb{V}\text{ar}}\left(\widehat{\boldsymbol{\eta}}\right)\mathbf{z}}, \tag{65}$$

$$\mathrm{SE}\left(\widehat{h}^2\right) = 2\widehat{h}^2\left(1 - \widehat{h}^2\right)\sqrt{\left(\begin{array}{c|c} \frac{1}{\mathbf{z}^\top \widehat{\boldsymbol{\gamma}}}\mathbf{z}^\top & -\frac{1}{\mathbf{z}^\top \widehat{\boldsymbol{\eta}}}\mathbf{z}^\top \end{array}\right)\widehat{\mathbb{V}\text{ar}}\left(\left(\begin{array}{c} \widehat{\boldsymbol{\gamma}} \\ \hline \widehat{\boldsymbol{\eta}} \end{array}\right)\right)\left(\begin{array}{c} \frac{1}{\mathbf{z}^\top \widehat{\boldsymbol{\gamma}}}\mathbf{z} \\ \hline -\frac{1}{\mathbf{z}^\top \widehat{\boldsymbol{\eta}}}\mathbf{z} \end{array}\right)}. \tag{66}$$

**Equal Heritability Across Environments.** In case of equal heritability across environments, the predicted genetic variance and its standard error is the same as before, whereas the heritability estimate reduces to $\frac{1}{\widehat{s}^2+1}$, for which we have already derived the standard error. Finally, the predicted environmental variance and corresponding standard error are as follows:

$$\widehat{v}_E = \widehat{s}^2 \widehat{v}_G, \tag{67}$$

$$\mathrm{SE}\left(\widehat{v}_E\right) = 2\sqrt{\widehat{v}_E}\sqrt{\left(\begin{array}{c|c} \widehat{s}\mathbf{z}^\top & \mathbf{z}^\top \widehat{\boldsymbol{\gamma}} \end{array}\right)\widehat{\mathbb{V}\text{ar}}\left(\left(\begin{array}{c} \widehat{\gamma}_1 \\ \vdots \\ \widehat{\gamma}_M \\ \widehat{s} \end{array}\right)\right)\left(\begin{array}{c} \widehat{s}\mathbf{z} \\ \hline \mathbf{z}^\top \widehat{\boldsymbol{\gamma}} \end{array}\right)}. \tag{68}$$

**Prediction under the MS.** Under the MS, for a vector of moderator values $\mathbf{z}$[6], the predicted genetic and environmental variance and the SNP-based heritability are as follows:

$$\widehat{v}_G = e^{2\mathbf{z}^\top \widehat{\boldsymbol{\gamma}}}, \tag{69}$$

$$\widehat{v}_E = e^{2\mathbf{z}^\top \widehat{\boldsymbol{\eta}}}, \text{ and} \tag{70}$$

$$\widehat{h}_2 = \frac{e^{2\mathbf{z}^\top \widehat{\boldsymbol{\gamma}}}}{e^{2\mathbf{z}^\top \widehat{\boldsymbol{\gamma}}} + e^{2\mathbf{z}^\top \widehat{\boldsymbol{\eta}}}}, \tag{71}$$

[5] For technical reasons, the first element of such a profile vector should equal one, regardless of the profile one considers for prediction, since this element corresponds to the intercept, which is the baseline coefficient that is assumed to be in place for any conceivable individual.

[6] Also here, the first element should equal one, as this reflects the intercept.

where the corresponding standard errors, according to the delta method, are as follows:

$$\mathrm{SE}\left(\widehat{v}_G\right) = 2\widehat{v}_G\sqrt{\mathbf{z}^\top \widehat{\mathbb{V}\mathsf{ar}}\left(\widehat{\boldsymbol{\gamma}}\right)\mathbf{z}}, \tag{72}$$

$$\mathrm{SE}\left(\widehat{v}_E\right) = 2\widehat{v}_E\sqrt{\mathbf{z}^\top \widehat{\mathbb{V}\mathsf{ar}}\left(\widehat{\boldsymbol{\eta}}\right)\mathbf{z}}, \tag{73}$$

$$\mathrm{SE}\left(\widehat{h}^2\right) = 2\widehat{h}^2\left(1-\widehat{h}^2\right)\sqrt{\left(\begin{array}{c|c}\mathbf{z}^\top & -\mathbf{z}^\top\end{array}\right)\widehat{\mathbb{V}\mathsf{ar}}\left(\left(\begin{array}{c}\widehat{\boldsymbol{\gamma}}\\ \hline \widehat{\boldsymbol{\eta}}\end{array}\right)\right)\left(\begin{array}{c}\mathbf{z}\\ \hline -\mathbf{z}\end{array}\right)}. \tag{74}$$

**Equal Heritability Across Environments.** Analogous to the AS, in case of equal heritability across environments, the only further ingredients we need are the predicted environmental variance and corresponding standard error. These are as follows:

$$\widehat{v}_E = \widehat{s}^2\widehat{v}_G, \tag{75}$$

$$\mathrm{SE}\left(\widehat{v}_E\right) = 2\widehat{v}_E\sqrt{\left(\begin{array}{c|c}\mathbf{z}^\top & \frac{1}{\widehat{s}}\end{array}\right)\widehat{\mathbb{V}\mathsf{ar}}\left(\left(\begin{array}{c}\widehat{\gamma}_1\\ \vdots\\ \widehat{\gamma}_M\\ \widehat{s}\end{array}\right)\right)\left(\begin{array}{c}\mathbf{z}\\ \hline \frac{1}{\widehat{s}}\end{array}\right)}. \tag{76}$$

**Confidence Intervals.** Given an estimate $\widehat{\theta}$ of any of the quantities above (e.g. $\widehat{v}_G$, $\widehat{v}_E$, or $\widehat{h}^2$) and its corresponding delta-method standard error $\mathsf{SE}(\widehat{\theta})$, an approximate $100(1-\alpha)\%$ confidence interval can be constructed using the asymptotic normality of the estimator:

$$\left[\widehat{\theta} + z_{\frac{\alpha}{2}}\,\mathsf{SE}(\widehat{\theta}),\ \widehat{\theta} - z_{\frac{\alpha}{2}}\,\mathsf{SE}(\widehat{\theta})\right], \tag{77}$$

where $z_p$ denotes the $p$-th quantile of the standard normal distribution $\mathcal{N}(0,1)$. For example, $\alpha = 0.05$ gives $z_{0.975} \approx 1.96$ and hence a 95% confidence interval.

##### A.3.2 Best Linear Unbiased Prediction

Another way to represent our model in Equations 1 and 2 is as follows:

$$\mathbf{y} = \mathbf{X}\boldsymbol{\beta} + \mathbf{g} + \mathbf{e}, \text{ where} \tag{78}$$

$$\mathbf{g} = \mathcal{N}\left(\mathbf{0}, \mathbf{D}_G\mathbf{A}\mathbf{D}_G\right), \tag{79}$$

$$\mathbf{e} = \mathcal{N}\left(\mathbf{0}, \mathbf{D}_E^2\right), \tag{80}$$

where vectors $\mathbf{g}$ and $\mathbf{e}$ are independent. Here, vector $\mathbf{g}$ constitutes the genetic value (which is sometimes referred to as a breeding value) and $\mathbf{e}$ the environmental value.

Given $\widehat{\mathbf{D}}_G$ and $\widehat{\mathbf{D}}_E$ obtained from our OSE estimates, the generalised least squares (GLS) estimator of $\boldsymbol{\beta}$ is given by

$$\widehat{\boldsymbol{\beta}} = \left(\mathbf{X}^\top\widehat{\mathbf{V}}^{-1}\mathbf{X}\right)^{-1}\mathbf{X}^\top\widehat{\mathbf{V}}^{-1}\mathbf{y}, \text{ where} \tag{81}$$

$$\widehat{\mathbf{V}} = \widehat{\mathbf{D}}_G\mathbf{A}\widehat{\mathbf{D}}_G + \widehat{\mathbf{D}}_G^2. \tag{82}$$

Now, the so-called best linear unbiased predictors (BLUPs) of the genetic and environmental value are given by

$$\widehat{\mathbf{g}} = \widehat{\mathbf{D}}_G \mathbf{A} \widehat{\mathbf{D}}_G \widehat{\mathbf{V}}^{-1} \left( \mathbf{y} - \mathbf{X}\widehat{\boldsymbol{\beta}} \right), \text{ and} \tag{83}$$

$$\widehat{\mathbf{e}} = \widehat{\mathbf{D}}_E^2 \widehat{\mathbf{V}}^{-1} \left( \mathbf{y} - \mathbf{X}\widehat{\boldsymbol{\beta}} \right), \tag{84}$$

from which it follows that $\widehat{\mathbf{g}} + \widehat{\mathbf{e}} = \mathbf{y} - \mathbf{X}\widehat{\boldsymbol{\beta}}$. Thus, the BLUP effectively tells us which part of the GLS residuals is likely to be attributable to genetic values and which part to environmental values. The BLUP for the genetic value can be thought of as a polygenic index, but one that does not require us to make the estimated SNP effects explicit.

In terms of BLUPs and related quantities, G×E-REML returns (*i*) the GLS estimator $\widehat{\boldsymbol{\beta}}$, its estimated variance matrix $\left( \mathbf{X}^\top \widehat{\mathbf{V}}^{-1} \mathbf{X} \right)^{-1}$, and corresponding standard errors, (*ii*) the fitted values, $\widehat{\mathbf{y}} = \mathbf{X}\widehat{\boldsymbol{\beta}}$ and corresponding standard errors, and (*iii*) BLUPs $\widehat{\mathbf{g}}$ and $\widehat{\mathbf{e}}$.

Importantly, the BLUPs that result from G×E-REML take into account that genetic effects may be amplified for one individual and cushioned for another, depending on the moderator values. However, we urge users to keep in mind that in our model moderators scale the effects of genes uniformly across the genome (e.g. all genetic effects may be amplified by 10% for one individual and cushioned by 5% for another individual, given their respective values for the moderators).

**Out-of-Sample Prediction.** For individuals that are found in the GRM and with complete data on the moderators, but with missing data on the phenotype, BLUPs of $\mathbf{g}$ and $\mathbf{e}$ are still generated and returned. These are effectively out-of-sample predictions. In case the data on the covariates is also complete for such individuals, predicted values for $\widehat{\mathbf{y}}$ are also returned. In other words, G×E-REML can be used for out-of-sample prediction, by simply setting the phenotype to missing for the individuals for whom out-of-sample predictions are desired.

#### A.4 Simulation Tools

G×E-REML estimation is implemented in the Python-based `gxereml` tool. This tool is complemented by a suite of simulation options which are presented in this subsection.

##### A.4.1 General Setup

The Python-based `gxereml` tool offers three options for simulating data: (1) completely simulated data (i.e. simulation of genetic data, control variables, moderators, and phenotypes), (2) simulation using an existing GRM, and (3) simulation of phenotypes only (i.e. using both an existing GRM and an existing set of control variables and moderators).

The first two options come with a small set of parameters controlling the data-generating process (DGP), such as the SNP-based heritability for an individual with average values for the moderators (baseline SNP-based heritability), and the overall strength of the moderation of the genetic and/or environmental variance). With these options users can generate data with or without moderation on the genetic and/or environmental side. In addition, there are dedicated modifiers, to enable users to simulate data with moderation such that the SNP-based heritability is equal across environments.

The last option is an advanced option, in which the user has to provide vectors $\boldsymbol{\beta}$, $\boldsymbol{\gamma}$, and $\boldsymbol{\eta}$. We deem this an advanced option, since users have to think very carefully about how to set up these vectors to achieve a target SNP-based heritability for an average individual, and how to achieve a certain degree of moderation.

The first option can be invoked using the `--simul-mode 1` command. By combing this command with the `--simul-equal-h2` modifier, the simulation design ensures equal heritability across environments. For the `--simul-mode 1` command **without** the equal-heritability modifier, the user has to specify the following items:

1. sample size $N$;
2. number of SNPs $S$;
3. number of moderators $M$, including the intercept[7];
4. specification of moderation function (i.e. additive or multiplicative);
5. baseline SNP-based heritability (i.e. $h_0^2$ for an individual with average values for all moderators);
6. parameters $\pi_G \in [0, 1)$ and $\pi_E \in [0, 1)$ that respectively control the amount of moderation of the genetic and environmental variance[8];
7. seed for simulation (i.e. integer that controls the random-number generator, for replicability); and
8. number of replicates $R$.

When adding the `--simul-equal-h2` modifier, `--simul-mode 1` requires almost the exact same input arguments, except for parameters $\pi_G$ and $\pi_E$; these get replaced by a single a parameter $\pi \in [0, 1)$, which controls the amount of moderation for both the genetic and environmental variance (since these two need to be in lock-step to achieve equal heritability across environments).

For the second option (i.e. simulating all data except the GRM), the `--simul-mode 2` command can be issued. This command can also be combined with the `--simul-equal-h2` modifier. Compared to `--simul-mode 1`, the command `--simul-mode 2` requires the same input arguments, except that $N$ and $S$ get replaced by using the `--grm` option, since $N$ is already determined by the shape of the GRM and $S$ by the number of SNPs that went into the calculation of that GRM.

Finally, the third option is invoked using the `--simul-mode 3` command. This option has to be combined with the `--grm`, `--covars`, and `--moderators` option. This command has five input options, *viz.*

- flat file with $K + 1$ rows and two columns, where the header of the first column is “`MODERATOR`” and the header of the second columns reads “`BETA`”, where the second row starts with “`INTERCEPT`”, followed by the desired values for $\beta_1$, and where each of the remaining rows specify the effect of a particular moderator (identified by its label) in terms of $\beta_j$;

[7] The moderators are also used as fixed-effect control variables, so $K = M$.

[8] The closer $\pi_G$ (resp. $\pi_E$) is to zero, the less the genetic (environmental) variance is moderated, and the closer $\pi_G$ ($\pi_E$) is to one, the more the genetic (environmental variance) is moderated. Notice that too high values for $\pi_G$ and/or $\pi_E$ may coincide with the true phenotypic variance matrix being close to rank deficient, causing G×E-REML to behave poorly (in those cases, G×E-REML will print a warning); we recommend avoiding such data-generating processes.

- flat file with $M + 1$ rows and three columns, where the header of the first column is “`MODERATOR`” and the headers of the remaining columns read “`GAMMA`” and “`ETA`”, where the second row starts with “`INTERCEPT`”, followed by the desired values for $\gamma_1$ and $\eta_1$, and where each of the remaining rows specify the effect of a particular moderator (identified by its label) in terms of $\gamma_j$ and $\eta_j$;

- specification of moderation function (i.e. additive or multiplicative);

- seed for simulation (i.e. integer that controls the random-number generator, for replicability); and

- number of replicates $R$.

When not using the `--simul-equal-h2` modifier, `--simul-mode 1` and `--simul-mode 2` can be used to simulate data under certain constraints of particular interest in the following manners:

- no moderation in terms of the genetic variance by setting $\pi_G = 0$;

- no moderation in terms of the environmental variance by setting $\pi_E = 0$; and

- no moderation at all by setting $\pi_G = \pi_E = 0$.

In the remainder of this subsection, we first explain how genetic data and moderator data is simulated. Second, we discuss the simulation of phenotypes under Options 1 and 2 (i.e. when the moderators have been simulated), carefully demonstrating how $h_0^2$, $\pi_G$, $\pi_E$, and/or $\pi$ enter the data-generating process. Finally, we discuss the simulation of phenotypes under Option 3 (i.e. when the user directly specifies the moderator effects).

##### A.4.2 Simulating Genetic Data (Option 1)

We simulate data for $N$ individuals on $S$ SNPs using a fairly straightforward procedure, that involves no linkage disequilibrium (LD) and no violations of Hardy–Weinberg equilibrium (HWE). Sample sizes below $N = 100$ are refused.

We begin by drawing $S$ *iid* allele frequencies $f_s$ for $s = 1, \ldots, S$ from a truncated $Beta(0.35, 0.35)$ distribution, such that all allele frequencies lie in the interval $[0.05, 0.95]$. This process generates relatively many SNPs with a minor allele frequency (MAF) near the low end (i.e. 5%) and relative few SNPs with minor allele frequencies near the high end (i.e. 50%).

Next, we simulate the data for SNP $s$ conditional on $f_s$ as $N$ *iid* draws from $Binom(2, f_s)$. For each SNP we calculate the empirical allele frequency as follows:

$$\widehat{f}_s = \frac{1}{2N} \sum_{i=1}^{n} g_{is}, \tag{85}$$

where $g_{is} \in \{0, 1, 2\}$ is the simulated genotype for individual $i$ and SNP $s$. If $\widehat{f}_s \notin [0.01, 0.99]$, new data for that SNP is generated, conditional on $f_s$. This process is continued until $\widehat{f}_s \in [0.01, 0.99]$. Thus, by the end of this procedure we have data on $N$ individuals and $S$ SNPs, such that the empirical minor allele frequency of each SNP is at least 1%.

Next, we standardise genotypes in the following manner:

$$g_{is}^{*} = \frac{g_{is} - 2\widehat{f}_s}{\sqrt{2\widehat{f}_s \left(1 - \widehat{f}_s\right)}}. \tag{86}$$

Now, element $i, j$ of the GRM (corresponding to the genetic similarity between individuals $i$ and $j$) is calculated as follows:

$$(\mathbf{A})_{ij} = \frac{1}{S} \sum_{s=1}^{S} g^*_{is} g^*_{js}. \tag{87}$$

In matrix form, letting $\mathbf{G}$ denote the $N \times S$ matrix of raw genotypes (i.e. not standardised), this is equivalent to taking

$$\mathbf{A} = \frac{1}{S} \mathbf{R}_{\boldsymbol{\iota}} \mathbf{G} \mathbf{D} \mathbf{G}^\top \mathbf{R}_{\boldsymbol{\iota}}, \text{ where} \tag{88}$$

$$\mathbf{R}_{\boldsymbol{\iota}} = \mathbf{I}_N - \frac{1}{N} \boldsymbol{\iota} \boldsymbol{\iota}^\top \tag{89}$$

and $\mathbf{D}$ is a diagonal matrix, for which the $s$-th diagonal element is given by $\left(2\widehat{f}_s \left(1 - \widehat{f}_s\right)\right)^{-1}$. Effectively, $\mathbf{D}$ rescales each SNP in the calculation of the GRM to unit variance and $\mathbf{R}_{\boldsymbol{\iota}}$ ensures all SNPs are mean-centred when calculating the GRM. Once finished, the GRM is exported in binary format, where the $i$-th observation is assigned a family ID and individual ID both equal to $i$. That is, there are as many family as there are observations, since this is simulated data for individuals that are effectively unrelated.

##### A.4.3 Simulating Moderators (Options 1 and 2)

Under Options 1 and 2, the moderators are simulated. Moreover, these moderators are also considered to be control variables with fixed effects. To ensure that the user can carefully control the baseline heritability and the degree of moderation, by means of parameters such as $h_0^2$ and $\pi_G$, $\pi_E$, and/or $\pi$, we need to simulate moderators in a very simple fashion.

That is, we define the $N \times M$ matrix $\mathbf{Z}$ of moderators as follows:

$$\mathbf{Z} = \left( \; \boldsymbol{\iota} \mid \mathbf{Z}^* \; \right), \tag{90}$$

where the first column of $\mathbf{Z}$ corresponds to the intercept and the remaining columns of $\mathbf{Z}$ are found in $N \times (M-1)$ matrix $\mathbf{Z}^*$, where the latter matrix is simply filled with $N \times (M-1)$ *iid* draws from $\mathcal{N}(0, 1)$. That is, except for the intercept, all moderator values are independent draws from the standard normal distribution. Once finished, all moderators, except for the intercept, are exported in the form a CSV file, assigning labels `MODERATOR2`, `MODERATOR3`, and so on, in the header row.

##### A.4.4 Simulating Phenotypes under Options 1 and 2

When using the `--simul-mode 1` or `--simul-mode 2` command, we consider $\boldsymbol{\beta}$, $\boldsymbol{\gamma}$, $\boldsymbol{\eta}$ to be fixed. Similarly, when combining these options with the `--simul-equal-h2` modifier, we consider $\boldsymbol{\beta}$, $\boldsymbol{\gamma}$, and scaling parameter $s$ to be fixed in such a manner that all randomness in the individual-specific genetic and environmental comes from the variation in the moderators. This implies we only have to consider the probability space of $\mathbf{z}$, where $\mathbf{z}$ respresents the $M$-dimensional vector of moderator values for a randomly chosen individual.

**Simulating Phenotypes under the AS.** Under the AS, the expected genetic variance is given by

$$\mathbb{E}\left(\left(\mathbf{z}^\top\boldsymbol{\gamma}\right)^2 \,\middle|\, \boldsymbol{\gamma}\right) = \left(\mathbb{E}\left(\mathbf{z}^\top\boldsymbol{\gamma} \,\middle|\, \boldsymbol{\gamma}\right)\right)^2 + \mathbb{V}\text{ar}\left(\mathbf{z}^\top\gamma \,\middle|\, \boldsymbol{\gamma}\right). \tag{91}$$

Given that $\mathbf{z}$ comprises *iid* draws from the standard normal distribution, except for the first element, which is always equal to one, it follows that

$$\mathbb{E}\left(\mathbf{z}^\top\boldsymbol{\gamma} \,\middle|\, \boldsymbol{\gamma}\right) = \gamma_1 \tag{92}$$

$$\mathbb{V}\text{ar}\left(\mathbf{z}^\top\gamma \,\middle|\, \boldsymbol{\gamma}\right) = \sum_{j=2}^{M} \gamma_j^2 = \delta_G^2. \tag{93}$$

Hence, combining terms, the expected genetic variance can be written as

$$\mathbb{E}\left(\left(\mathbf{z}^\top\boldsymbol{\gamma}\right)^2 \,\middle|\, \boldsymbol{\gamma}\right) = \gamma_1^2 + \delta_G^2, \tag{94}$$

where $\gamma_1^2$ is the baseline genetic variance and $\delta_G^2$ is the additional genetic variance due to moderation. For reasons that will become clear shortly, we set

$$\gamma_1 = \pm\sqrt{h_0^2}, \tag{95}$$

where the sign of $\gamma_1$ is decided randomly. Importantly, $\gamma_1^2$ is not a stochastic quantity under this type of randomness.

With these definitions, we can write the proportion $\pi_G$ of expected genetic variance due to moderation as follows:

$$\pi_G = \frac{\delta_G^2}{h_0^2 + \delta_G^2}. \tag{96}$$

Rearranging terms, we find that

$$\delta_G^2 = \sum_{j=2}^{M} \gamma_j^2 = \frac{\pi_G}{1 - \pi_G} \cdot h_0^2. \tag{97}$$

Hence, by drawing $\gamma_j$ for $j = 2, \ldots, M$ as *iid* standard normal draws that are subsequently rescaled such that $\sum_{j=2}^{M} \gamma_j^2$ meets the above equality, the proportion of expected genetic variance that is accounted for by moderation is given by $\pi_G \in [0, 1)$, and the proportion is not a stochastic quantity under this type of randomness.

On the environmental side, the reasoning is similar; in case $h^2$ is not necessarily equal across environments, we set

$$\eta_1 = \pm\sqrt{1 - h_0^2}, \text{ and} \tag{98}$$

$$\delta_E^2 = \frac{\pi_E}{1 - \pi_E} \cdot \left(1 - h_0^2\right), \tag{99}$$

where the sign of $\eta_1$ is decided randomly. We draw $\eta_j$ for $j = 2, \ldots, M$ as *iid* standard normal draws that are subsequently rescaled such that $\sum_{j=2}^{M} \eta_j^2 = \delta_E^2$.

In doing so, for an individual with moderator values exactly equal to expected value, we thus obtain a genetic variance of $h_0^2$ and environmental variance of $1 - h_0^2$, thus, yielding a SNP-based heritability equal to $h_0^2$ for such an individual. Moreover, the proportion of expected environmental variance accounted for by moderator is equal to $\pi_E$. Again, the sign of each coefficient is decided randomly. Also here, choosing $\pi_E$ too close to one is not recommended.

**Simulating Phenotypes under the MS.** For the MS, as we will show shortly, similar results can be obtained. However, in that case, instead of having a proportion of genetic and/or environmental variance being accounted for by moderators, we have inflation factors $\phi_G$ and $\phi_E$ (or $\phi$ in case of equal heritability across environments) due to moderation. This inflation factor is always at least one. We can cast this to a number on an interval from zero to one (for instance in the case of equal heritability across environments), by taking

$$\pi = \frac{\log(\phi)}{1 + \log(\phi)}, \tag{100}$$

where then $\pi = 0$ corresponds to $\phi = 1$ and $\pi \to 1$ corresponding to $\phi \to \infty$. Thus, similar to the AS, $\pi = 0$ means no moderation and $\pi$ (almost) equal to one means (almost) all variance is due to moderation. However, $\pi$ in this case should not be interpreted at as a proportion of variance. It is just a nonlinear transformation of the a measure on the interval $[1, \infty)$.

Under the MS, the expected genetic variance is given by $\mathbb{E}\left(e^{2\mathbf{z}^\top \boldsymbol{\gamma}} \middle| \boldsymbol{\gamma}\right)$. Since all moderators, except the first, are *iid* draws from the standard normal distribution, it follows that $2\mathbf{z}^\top \boldsymbol{\gamma} | \boldsymbol{\gamma} \sim \mathcal{N}\left(2\gamma_1, 4\left(\gamma_2^2 + \ldots + \gamma_M^2\right)\right)$. Hence, $\mathbb{E}\left(e^{2\mathbf{z}^\top \boldsymbol{\gamma}} \middle| \boldsymbol{\gamma}\right)$ follows a log-normal distribution, revealing that the expected genetic variance is given by $\mathbb{E}\left(e^{2\mathbf{z}^\top \boldsymbol{\gamma}} \middle| \boldsymbol{\gamma}\right) = e^{2\gamma_1 + 2\left(\gamma_2^2 + \ldots + \gamma_M^2\right)}$.

By defining $\delta_G^2 = \sum_{j=2}^{M} \gamma_j^2$ and

$$\gamma_1 = \frac{1}{2} \log\left(h_0^2\right), \tag{101}$$

it follows that the expected genetic variance can be written as:

$$\mathbb{E}\left(e^{2\mathbf{z}^\top \boldsymbol{\gamma}} \middle| \boldsymbol{\gamma}\right) = h_0^2 \cdot \phi_G, \text{ where} \tag{102}$$

$$\phi_G = e^{2\delta_G^2}, \tag{103}$$

where $h_0^2$ is the baseline genetic variance (and heritability, as we show more formally shortly) for an individual with all moderators equal to their expected value (so a perfectly average individual in terms of moderators) and $\phi_G$ is the aforementioned inflation factor, which is always greater than or equal to one, since the exponent is nonnegative.

Using the previously outlined transformation, we find that we can write

$$\phi_G = e^{\frac{\pi_G}{1 - \pi_G}}, \tag{104}$$

which reveals that $\delta_G^2$ should be chosen such that it satisfies this equation. Further manipulation reveals that

$$\delta_G^2 = \frac{1}{2} \cdot \frac{\pi_G}{1 - \pi_G} \tag{105}$$

is an appropriate solution. Thus, by setting $\gamma_j$ for $j = 2, \ldots, M$ as *iid* standard normal draws that are subsequently rescaled such that $\sum_{j=2}^{M} \gamma_j^2 = \delta_G^2$, we attain an inflation factor due to moderation that is consistent with the desired level for $\pi_G$. As before, we caution against choosing $\pi_G$ too close to one. In case of equal heritability across environments, $\pi_G$ gets replaced by $\pi$ in the above expression, when rescaling $\gamma_j$ for $j = 2, \ldots, M$. Notice that the sign of $\gamma_1$ is always negative (since $h_0^2 \in (0, 1)$).

On the environmental side, the reasoning is similar; in case $h^2$ is not necessarily equal across environments, we set

$$\eta_1 = \frac{1}{2} \log\left(1 - h_0^2\right), \text{ and} \tag{106}$$

$$\delta_E^2 = \frac{1}{2} \cdot \frac{\pi_E}{1 - \pi_E}. \tag{107}$$

Next, we set $\gamma_j$ for $j = 2, \ldots, M$ as *iid* standard normal draws that are subsequently rescaled such that $\sum_{j=2}^{M} \gamma_j^2 = \delta_E^2$.

In doing so, for an individual with moderator values exactly equal to expected value, we thus obtain a genetic variance of $h_0^2$ and environmental variance of $1 - h_0^2$, thus, yielding a SNP-based heritability equal to $h_0^2$ for such an individual. Moreover, $\pi_E \in [0, 1)$ is a parameter which equals zero in case there is no moderation and close to one if almost all environmental variance is due to moderation. Again, the sign of $\eta_1$ is negative, while the sign of coefficients $\eta_j$ for $j = 2, \ldots, M$ are decided randomly. Also here, choosing $\pi_E$ too close to one is not recommended.

**Generating the Phenotype Itself.** In all cases, we set $\boldsymbol{\beta} = \boldsymbol{\iota}_M$. That is, each moderator is assigned a fixed effect of one, in terms of its contribution to the phenotypic mean. In case of equal heritability, (regardless of whether the moderation follows the AS or MS) there are no parameters $\boldsymbol{\eta}$. Instead, in that case we have scaling parameter $s$, which is then set as follows:

$$s = \sqrt{\frac{1 - h_0^2}{h_0^2}}. \tag{108}$$

With these values for $\boldsymbol{\beta}$, $\boldsymbol{\gamma}$, and $\boldsymbol{\eta}$ or $s$ in place, we can readily obtain $\mathbf{D}_G$ and $\mathbf{D}_E$, given the matrix of moderators $\mathbf{Z}$.

Moreover, for each replicate $r = 1, \ldots, R$, we can draw genetic liabilities $\mathbf{g}^*$ from $\mathcal{N}(\mathbf{0}, \mathbf{A})$[9] and environmental liabilities $\mathbf{e}^*$ from $\mathcal{N}(\mathbf{0}, \mathbf{I}_N)$. Thus, given the seed of the random number generator, and the design settings (e.g. $h_0^2$ and $\pi$), the only thing that changes between replicates are the random draws of vectors $\mathbf{g}^*$ and $\mathbf{e}^*$.

[9] In case genetic data is also simulated (i.e. a predefined GRM is **not** provided by the user, we instead set $\mathbf{g}^* = \mathbf{G}^* \boldsymbol{\alpha}$, where for each replicate $\boldsymbol{\alpha}$ is drawn from $\mathcal{N}\left(0, \frac{1}{S}\mathbf{I}_S\right)$ and where $\mathbf{G}^*$ is the $N \times S$ matrix of standardised genotypes; the reason for this approach is that we can sidestep a relatively expensive Cholesky or eigenvalue decomposition of the GRM in that case, while it still yields $\mathbf{g}^* \sim \mathcal{N}(\mathbf{0}, \mathbf{A})$.

Now, for each replicate, we can finally obtain the phenotype by setting

$$\mathbf{y} = \mathbf{Z}\boldsymbol{\beta} + \mathbf{D}_G\mathbf{g}^* + \mathbf{D}_E\mathbf{e}^*, \tag{109}$$

which is then such that $\mathbf{y} \sim \mathcal{N}\left(\mathbf{Z}\boldsymbol{\beta}, \mathbf{D}_G\mathbf{A}\mathbf{D}_G + \mathbf{D}_E^2\right)$, as desired. In this model, $\mathbf{D}_G\mathbf{g}^*$ (resp. $\mathbf{D}_E\mathbf{e}^*$) are the genetic (environmental) values with moderation.

After all replicates are completed, the phenotypes are exported as CSV file with $N + 1$ rows and $R + 2$ columns, where the first row comprises headers and the remaining records the simulated data for the $N$ individuals. The first two columns contain the FIDs and IIDs. The remaining $R$ columns contain the replicates for the simulated phenotypes, which are labelled `Y1`, `Y2`, and so on.

##### A.4.5 Simulating Phenotypes under Option 3

Under this option, users provide a GRM, an (optional) set of $K$ fixed-effect covariates, and a set of $L$ moderators. The two sets of covariates and moderators may overlap, and an intercept is added to both automatically. For each covariate $j = 0, \ldots, K$ (thus including the intercept), the user has to specify its fixed effect $\beta_j$. For each moderator $l = 0, \ldots, L$ (thus including the intercept), the user has to specify the degree to which it moderates the genetic (resp. environmental) variance according to $\gamma_l$ ($\eta_l$). A variable that should act only as a fixed-effect covariate is simply included in the covariate file and not the moderator file. Conversely, a variable included only in the moderator file moderates the variances without having a fixed effect. If no covariate file is provided, the intercept is the only fixed effect.

### B Simulation Study

In this Appendix, we first describe the simulations and then present their results.

#### B.1 Simulation Design

This section specifies the simulation design used to evaluate the finite-sample behaviour of G×E-REML for detecting quantitative gene–environment (G×E) interactions. We focus on both type 1 error rate and statistical power to detect various types of G×E. Throughout, we use a sample size of $N = 8{,}000$ participants. We simulate a single quantitative phenotype with baseline SNP-based heritability

$$h^2 = 0.40$$

for an individual with average values of the environmental moderators. We generate $S = 8,000$ independent SNPs, with allele frequencies drawn from a Beta(0.35,0.35) distribution. Any frequency below 0.05 or over 0.95 is redrawn until all fall inside the interval $[0.05, 0.95]$, so the Minor Allele Frequencies (MAFs) lie in the interval $[0.05, 0.50]$. The genetic relatedness matrix (GRM) is computed as $A = XX'/S$, where $X$ contains standardised genotypes (standardised using the empirical allele frequency). We set $\beta = (1, 1)'$; since the REML likelihood is invariant to the fixed effects, $\beta$ does not affect the estimation of the variance components.

#### B.2 General Model

Let $\mathbf{y}$ denote the $N \times 1$ vector of phenotypes. The data-generating model is

$$\mathbf{y} = \mathbf{Z}\boldsymbol{\beta} + \mathbf{g} + \mathbf{e},$$

where $\mathbf{Z}$ contains moderators (also used as fixed-effect covariates), $\boldsymbol{\beta}$ is a vector of fixed effects, $\mathbf{g}$ is the genetic component, and $\mathbf{e}$ the environmental/residual component. We assume

$$\mathbf{g} \sim \mathcal{N}(0, D_G A D_G), \qquad \mathbf{e} \sim \mathcal{N}(0, D_E^2),$$

where $A$ is the GRM and $D_G$ and $D_E$ are diagonal matrices allowing individual-specific genetic and environmental variances.

#### B.3 Moderators

We start with two moderators ($M = 2$): an intercept and one environmental moderator. For individual $i$, we define

$$z_i = \begin{pmatrix} 1 \\ z_{i1} \end{pmatrix},$$

where

$$z_{i1} \sim \mathcal{U}(-3, 3) \quad \text{i.i.d.}$$

across individuals. We perform simulations for the additive specification, such that individual-specific standard deviations are defined as

$$(\mathbf{D}_G)_{ii} = z_i^\top \boldsymbol{\gamma}, \qquad (\mathbf{D}_E)_{ii} = z_i^\top \boldsymbol{\eta}.$$

#### B.4 Simulation Scenarios

Given the model specifications of G×E-REML (Table 1 in the main text), we consider four relevant scenarios: (A) a baseline scenario (no G×E), (B) a scenario with only genetic moderation, (C) a scenario with proportional G×E such that there is equal heritability across environments, and (D) a scenario with G×E such that the heritability differs across environments.

To evaluate the Likelihood-Ratio Tests (LRTs), we generate 1,000 replicates for each scenario, holding the simulated GRM and moderator values fixed across replicates. We assess Type I error for nested models that hold in the data-generating scenario (all of Scenario A, Model 3 in Scenario B, Model 5 in Scenario C) and power for all other comparisons. In each scenario, we compare the fully moderated model (Model 1 in Table 1 of the main text), which allows both $V_G$ and $V_E$ to vary with the moderator, with each of its four constrained versions (Models 25).

##### B.4.1 Simulation A: Baseline (No G×E)

In Simulation A (no G×E moderation), we set

$$\boldsymbol{\gamma} = \begin{pmatrix} \sqrt{0.40} \\ 0 \end{pmatrix}, \qquad \boldsymbol{\eta} = \begin{pmatrix} \sqrt{0.60} \\ 0 \end{pmatrix}.$$

Thus, genetic and environmental variances are constant across individuals.

##### B.4.2 Simulation B: G×E with Only Genetic Moderation

Simulation B introduces quantitative G×E such that heritability varies across environments. We follow the power calculations in Biroli et al. (2026) by assuming that the moderation effect is a one-quarter of the size of the main effect. We set

$$\boldsymbol{\gamma} = \begin{pmatrix} \sqrt{0.40} \\ -\frac{1}{4}\sqrt{0.40} \end{pmatrix}, \qquad \boldsymbol{\eta} = \begin{pmatrix} \sqrt{0.60} \\ 0 \end{pmatrix}.$$

Moderation therefore accounts for approximately 16% of the genetic variance. Note that the sign of the moderation coefficients is arbitrary. Because the moderator is distributed symmetrically around zero, $z \sim U(-3, 3)$, reversing the sign of the moderation coefficients is equivalent to replacing $z$ by $-z$, which has the same distribution. Hence, choosing $\gamma_1 = +\frac{1}{4}\sqrt{0.40}$ instead of $\gamma_1 = -\frac{1}{4}\sqrt{0.40}$ (together with the corresponding sign change of $\eta_1$) would yield the same data-generating process up to a reflection of the moderator, and thus the same results, apart from the sign of the estimated moderation coefficients. What does matter is the relative sign of $\gamma_1$ and $\eta_1$, which determines whether genetic and environmental moderation operate in the same direction (Scenario C) or in opposite directions (Scenario D).

##### B.4.3 Simulation C: Proportional G×E with Equal Heritability

Simulation C further introduces G×E while enforcing constant heritability across environments via

$$\mathbf{V}_E(i) = s^2 \mathbf{V}_G(i).$$

Setting $h^2 = 0.40$ implies

$$s^2 = 1.5, \qquad s = \sqrt{1.5}.$$

As such, this scenario isolates G×E effects on the phenotypic variance from G×E effects on heritability. We set

$$\boldsymbol{\gamma} = \begin{pmatrix} \sqrt{0.40} \\ -\frac{1}{4}\sqrt{0.40} \end{pmatrix},$$

such that moderation accounts for approximately 16% of the genetic variance. We impose proportionality by setting

$$\boldsymbol{\eta} = s\boldsymbol{\gamma} = s \begin{pmatrix} \sqrt{0.40} \\ -\frac{1}{4}\sqrt{0.40} \end{pmatrix} = \begin{pmatrix} \sqrt{0.60} \\ -\frac{1}{4}\sqrt{0.60} \end{pmatrix}.$$

##### B.4.4 Simulation D: Full G×E with Varying Heritability

In Scenario D, we assess G×E when the genetic and environmental variance components are moderated in opposite directions. Specifically, we set

$$\boldsymbol{\gamma} = \begin{pmatrix} \sqrt{0.40} \\ -\frac{1}{4}\sqrt{0.40} \end{pmatrix}, \qquad \boldsymbol{\eta} = \begin{pmatrix} \sqrt{0.60} \\ \frac{1}{4}\sqrt{0.60} \end{pmatrix}.$$

Note that here the sign of $\gamma_1$ and $\eta_1$ is opposite, meaning that for larger moderator values the genetic variance decreases, whereas the environmental variance increases. Consequently, heritability is no longer constant but varies across the moderator.

#### B.5 Simulation Results

Table S2 reports Type I error rates, rejection rates under the alternative hypothesis, and median runtimes for each simulation scenario. Tables S3 and S4 present the mean parameter estimates, bias, empirical standard errors, and mean reported standard errors.

In Scenario A, which assumes no moderation, rejection rates across the LRTs are close to the nominal $\alpha = 0.05$ level (ranging from 0.041 to 0.050), and mean LRT statistics are close to their theoretical expectations (i.e., the degrees of freedom). These results suggest that the asymptotic null distributions provide adequate approximations in this setting. Table S3 shows that parameter estimates are approximately unbiased across all models, with mean reported standard errors generally closely matching their empirical counterparts. As expected, estimating unnecessary moderation parameters reduces efficiency. For example, the empirical standard error of $\hat{\gamma}_1$ is 0.0107 under the fully moderated model, compared with 0.0071 under the model without moderation of $V_E$, reflecting the additional estimation noise introduced by parameters that capture no underlying moderation.

In Scenario B, where only the genetic variance is moderated, the model without moderation of $V_E$ is correctly specified. For this model, the rejection rate (0.042) and the mean LRT statistic (0.94) are again close to their nominal values. All other nested models are rejected in all 1,000 replicates, yielding a power of 1.00. Table S3 shows that both the fully moderated model and the model without moderation of $V_E$ recover the true parameters with negligible bias, with the latter again being more efficient (e.g. an empirical standard error of $\hat{\gamma}_1$ of 0.0078 vs. 0.0101). The misspecified models, however, converged to values that differ systematically from the data-generating values. The model without moderation of $V_G$ attributed part of the omitted genetic moderation to the environmental component, resulting in spurious environmental moderation ($\hat{\eta}_1 = -0.086$, while the true value is 0) and a downward biased genetic intercept ($\hat{\gamma}_0 = 0.565$ vs. 0.632). The model without any moderation absorbed the omitted moderation into the environmental intercept ($\hat{\eta}_0 = 0.821$ vs. 0.775). The equal heritability model underestimated the genetic moderation ($\hat{\gamma}_1 = -0.051$ vs. $-0.158$), as it forces the genetic and environmental variance to be moderated proportionally, whereas the environmental variance is constant in this scenario.

In Scenario C, where the genetic and environmental variances are moderated proportionally such that heritability is constant across the moderator, the equal heritability model is correctly specified. All other nested models are rejected in all 1,000 replicates. For the equal heritability model, however, the rejection rate is somewhat inflated (0.076, 95% CI [0.061, 0.094]), while the mean LRT statistic (0.69) is below its expected value of 1. Closer inspection shows that some of the LRT statistics are negative, indicating that in these replicates the one-step REML estimates of the full model did not attain a higher likelihood than those of the nested model. Because the One-Step Estimator does not exactly attain the REML maximum, the difference in log-likelihoods between the two models is noisy, which widens the distribution of the LRT statistic in both directions and thereby inflates the rejection rate.

This is a particular concern for Model 4 because its parameterization differs from that of the full model. Whereas the full model optimizes over $\boldsymbol{\gamma}$ and $\boldsymbol{\eta}$, the equal-heritability model optimizes over $\boldsymbol{\gamma}$ and $s$. The equal-heritability restriction constitutes a nonlinear constraint, in contrast to the linear constraints imposed in the other nested models (e.g. $\gamma_1 = 0$ in Model 2, which excludes moderation of $V_g$). Under these linear constraints, the objective function and the structure of the AI matrix remain unchanged, apart from the restriction on the parameter space. Under the nonlinear constraint, however, the environmental variance contains products of the parameters ($\mathbf{V}_E = s^2(\gamma_0 + \gamma_1 z)^2$), introducing additional curvature into the log-likelihood and potentially inducing strong correlations between the estimates of $s$ and $\boldsymbol{\gamma}$. Consequently, the structure of the AI matrix differs from that of the full model. Whereas the genetic and environmental parameters affect the respective variance components separately in the full model, their roles are intertwined in the equal heritability model: $\boldsymbol{\gamma}$ affects both variance components, while $s$ rescales the environmental component. As a result, the One-Step procedure may yield estimates at different distances from the respective likelihood maxima. The resulting approximation errors in the maximized log-likelihoods may therefore not cancel out in the LRT.

Nevertheless, Table S4 shows that both the fully moderated model and the equal-heritability model recover the underlying parameters with negligible bias, including the scaling parameter ($\hat{s} = 1.223$ vs. $1.225$). As in the previous scenarios, the more parsimonious, correctly specified model yields more precise estimates (e.g. the empirical standard error of $\hat{\gamma}_1$ is 0.0048 vs. 0.0093). In contrast, the misspecified models yield substantially biased estimates. The model without moderation of $V_G$ substantially underestimates the genetic intercept ($\hat{\gamma}_0 = 0.356$ vs. $0.632$) and overestimates the magnitude of environmental moderation ($\hat{\eta}_1 = -0.246$ vs. $-0.194$). Conversely, the model without moderation of $V_E$ incorrectly attributes the omitted environmental moderation to the genetic component, approximately doubling the estimated magnitude of genetic moderation ($\hat{\gamma}_1 = -0.312$ vs. $-0.158$), while overestimating the genetic intercept ($\hat{\gamma}_0 = 0.838$ vs. $0.632$) and underestimating the environmental intercept ($\hat{\eta}_0 = 0.558$ vs. $0.775$). Moreover, under model misspecification, the mean estimated standard errors tend to understate the empirical variability of the parameter estimates.

To assess whether the inflated rejection rate for the equal-heritability model in Scenario C persists at larger sample sizes, we repeated the simulations with $N = 12{,}000$ participants. Given the difference in parameterization between the full and restricted models, larger samples may be required for the asymptotic properties of the LRT based on the One-Step estimates to provide an adequate approximation in finite samples. Across 1,000 replicates, the rejection rate was 0.054 (95% CI [0.042, 0.070], based on the Wilson score interval), consistent with the nominal significance level of $\alpha = 0.05$. These findings suggest that the inflated rejection rate reflects a finite-sample issue. We therefore recommend caution when applying the equal-heritability test in smaller samples (e.g. $N < 10{,}000$), for which the asymptotic distribution of the test statistic may provide a poor approximation to its finite-sample distribution.

For Scenario D, the LRT rejects all restricted models in each of the 1,000 replicates, yielding an empirical power of 1.00. As expected, the tests consistently favor the fully moderated model under which the data were generated, demonstrating adequate statistical power for the combination of sample size and effect sizes considered in this scenario. The opposing directions of genetic and environmental moderation make this scenario particularly challenging for the restricted models, none of which can accommodate this pattern. Consequently, fitting these misspecified models yields parameter estimates that deviate systematically from their data-generating values. The model without moderation of either variance component partly absorbs the omitted moderation into the environmental intercept ($\hat{\eta}_0 = 0.885$ vs. $0.775$). The model without moderation of $V_G$ underestimates the magnitude of environmental moderation ($\hat{\eta}_1 = 0.085$ vs. $0.194$) and overestimates both intercepts ($\hat{\gamma}_0 = 0.694$ vs. $0.632$; $\hat{\eta}_0 = 0.838$ vs. $0.775$). Particularly strikingly, the model without moderation of $V_E$ yields a genetic moderation coefficient with the opposite sign ($\hat{\gamma}_1 = 0.030$ vs. $-0.158$) and overestimates the environmental intercept ($\hat{\eta}_0 = 0.881$ vs. $0.775$), whereas the genetic intercept is estimated with negligible bias. Because this model constrains environmental variance to be constant, it incorrectly attributes the increase in total phenotypic variance with the moderator, which is driven by the environmental component, to the genetic component, thereby reversing the estimated direction of genetic moderation. The equal heritability model yields an estimate indicative of little moderation ($\hat{\gamma}_1 = 0.032$), reflecting its inability to accommodate genetic and environmental moderation in opposite directions. In contrast, the fully moderated model recovers all underlying parameters with negligible bias, and the mean reported standard errors closely match the empirical standard errors.

Finally, across all simulation scenarios, estimation took approximately 40 seconds per model. Given the complexity of the variance structures considered and the use of standard computing hardware, these runtimes illustrate the computational feasibility of G$\times$E-REML.

Table S2: Empirical rejection rates of the likelihood-ratio test (LRT) across four data-generating scenarios ($N_{\text{rep}} = 1{,}000$). Each restricted model is tested against the full model. When the restrictions hold in the data-generating model, the rejection rate represents the empirical type I error rate; otherwise, it represents empirical statistical power. Rejection rates are calculated as the proportion of replicates in which the LRT $p$-value falls below the nominal significance level of $\alpha = 0.05$. The corresponding 95% confidence intervals are computed using the Wilson score method.

| Model | df | Rejection Rate | 95% CI | Mean LRT | Median Runtime (s) |
|---|---|---|---|---|---|
| Scenario A: No G×E moderation | | | | | |
| 2. No moderation of $V_G$† | 1 | 0.044 | [0.033, 0.059] | 0.98 | 42.6 |
| 3. No moderation of $V_E$† | 1 | 0.046 | [0.035, 0.061] | 0.97 | 40.0 |
| 4. No moderation of $V_G$ and $V_E$† | 2 | 0.050 | [0.038, 0.065] | 1.99 | 42.1 |
| 5. Equal heritability† | 1 | 0.041 | [0.030, 0.055] | 0.97 | 42.6 |
| Scenario B: G×E with only genetic moderation | | | | | |
| 2. No moderation of $V_G$ | 1 | 1.000 | [0.996, 1.000] | 191.30 | 39.4 |
| 3. No moderation of $V_E$† | 1 | 0.042 | [0.031, 0.056] | 0.94 | 39.6 |
| 4. No moderation of $V_G$ and $V_E$ | 2 | 1.000 | [0.996, 1.000] | 463.14 | 39.0 |
| 5. Equal heritability | 1 | 1.000 | [0.996, 1.000] | 109.68 | 39.7 |
| Scenario C: Proportional G×E with equal heritability | | | | | |
| 2. No moderation of $V_G$ | 1 | 1.000 | [0.996, 1.000] | 365.67 | 42.0 |
| 3. No moderation of $V_E$ | 1 | 1.000 | [0.996, 1.000] | 1079.34 | 52.5 |
| 4. No moderation of $V_G$ and $V_E$ | 2 | 1.000 | [0.996, 1.000] | 3361.18 | 39.5 |
| 5. Equal heritability† | 1 | 0.076 | [0.061, 0.094] | 0.69 | 39.8 |
| Scenario D: Full G×E moderation with varying heritability | | | | | |
| 2. No moderation of $V_G$ | 1 | 1.000 | [0.996, 1.000] | 275.61 | 40.9 |
| 3. No moderation of $V_E$ | 1 | 1.000 | [0.996, 1.000] | 503.04 | 40.9 |
| 4. No moderation of $V_G$ and $V_E$ | 2 | 1.000 | [0.996, 1.000] | 521.67 | 38.7 |
| 5. Equal heritability | 1 | 1.000 | [0.996, 1.000] | 385.85 | 44.0 |

*Notes:* †The restrictions imposed by the nested model hold in the data-generating scenario, so the rejection rate represents the empirical type I error rate. All other rejection rates represent empirical statistical power. Runtimes are based on 10 runs on a standard work laptop equipped with an 11th-generation Intel Core i7-1185G7 processor (3.00 GHz, 4 cores) and 16 GB of RAM. We report the median runtime across these 10 runs. For the fully moderated model, the median runtime is 40.5 seconds in Scenario A, 40.5 seconds in Scenario B, 39.4 seconds in Scenario C, and 43.2 seconds in Scenario D.

Table S3: Parameter recovery under the no-moderation (A) and genetic-only moderation (B) scenarios ($N_{\text{rep}} = 1{,}000$). Estimate denotes the mean estimate across replicates, and bias its deviation from the true value. The empirical standard error (SE) is the standard deviation of the estimates across replicates, whereas the mean reported standard error is the average of the standard errors derived from the inverse AI matrix. $^\dagger$ indicates a parameter constrained to zero. Bias is not reported (–) for the scaling parameter $s$ when the equal-heritability model is misspecified, as no true value exists.

| Model | Parameter | Estimate | Bias | Empirical SE | Mean Reported SE |
|---|---|---:|---:|---:|---:|
| Scenario A: No G×E moderation, $\gamma_0 = 0.6325$, $\gamma_1 = 0$, $\eta_0 = 0.7746$, $\eta_1 = 0$ | | | | | |
| 1. Fully moderated | $\gamma_0$ | 0.6319 | -0.0006 | 0.0166 | 0.0159 |
| | $\gamma_1$ | -0.0006 | -0.0006 | 0.0107 | 0.0108 |
| | $\eta_0$ | 0.7739 | -0.0007 | 0.0106 | 0.0105 |
| | $\eta_1$ | 0.0004 | 0.0004 | 0.0078 | 0.0080 |
| 2. No moderation of $V_G$ | $\gamma_0$ | 0.6319 | -0.0005 | 0.0166 | 0.0159 |
| | $\gamma_1$ | $0^\dagger$ | 0.0000 | – | – |
| | $\eta_0$ | 0.7741 | -0.0005 | 0.0105 | 0.0105 |
| | $\eta_1$ | 0.0001 | 0.0001 | 0.0052 | 0.0052 |
| 3. No moderation of $V_E$ | $\gamma_0$ | 0.6319 | -0.0005 | 0.0166 | 0.0159 |
| | $\gamma_1$ | -0.0002 | -0.0002 | 0.0071 | 0.0070 |
| | $\eta_0$ | 0.7740 | -0.0006 | 0.0105 | 0.0104 |
| | $\eta_1$ | $0^\dagger$ | 0.0000 | – | – |
| 4. No moderation of $V_G$ and $V_E$ | $\gamma_0$ | 0.6320 | -0.0004 | 0.0166 | 0.0159 |
| | $\gamma_1$ | $0^\dagger$ | 0.0000 | – | – |
| | $\eta_0$ | 0.7741 | -0.0005 | 0.0105 | 0.0105 |
| | $\eta_1$ | $0^\dagger$ | 0.0000 | – | – |
| 5. Equal heritability | $\gamma_0$ | 0.6320 | -0.0005 | 0.0166 | 0.0159 |
| | $\gamma_1$ | 0.0000 | 0.0000 | 0.0028 | 0.0028 |
| | $s$ | 1.2253 | 0.0006 | 0.0442 | 0.0428 |
| Scenario B: G×E with only genetic moderation, $\gamma_0 = 0.6325$, $\gamma_1 = -0.1581$, $\eta_0 = 0.7746$, $\eta_1 = 0$ | | | | | |
| 1. Fully moderated | $\gamma_0$ | 0.6321 | -0.0003 | 0.0173 | 0.0166 |
| | $\gamma_1$ | -0.1582 | -0.0001 | 0.0101 | 0.0100 |
| | $\eta_0$ | 0.7738 | -0.0008 | 0.0120 | 0.0117 |
| | $\eta_1$ | 0.0000 | 0.0000 | 0.0069 | 0.0071 |
| 2. No moderation of $V_G$ | $\gamma_0$ | 0.5654 | -0.0671 | 0.0191 | 0.0170 |
| | $\gamma_1$ | $0^\dagger$ | 0.1581 | – | – |
| | $\eta_0$ | 0.8362 | 0.0616 | 0.0120 | 0.0108 |
| | $\eta_1$ | -0.0859 | -0.0859 | 0.0055 | 0.0051 |
| 3. No moderation of $V_E$ | $\gamma_0$ | 0.6321 | -0.0004 | 0.0167 | 0.0160 |
| | $\gamma_1$ | -0.1583 | -0.0002 | 0.0078 | 0.0077 |
| | $\eta_0$ | 0.7738 | -0.0007 | 0.0100 | 0.0098 |
| | $\eta_1$ | $0^\dagger$ | 0.0000 | – | – |
| 4. No moderation of $V_G$ and $V_E$ | $\gamma_0$ | 0.6325 | 0.0000 | 0.0178 | 0.0170 |
| | $\gamma_1$ | $0^\dagger$ | 0.1581 | – | – |
| | $\eta_0$ | 0.8205 | 0.0459 | 0.0109 | 0.0109 |
| | $\eta_1$ | $0^\dagger$ | 0.0000 | – | – |
| 5. Equal heritability | $\gamma_0$ | 0.6099 | -0.0225 | 0.0179 | 0.0165 |
| | $\gamma_1$ | -0.0515 | 0.1067 | 0.0035 | 0.0028 |
| | $s$ | 1.3191 | – | 0.0532 | 0.0483 |

Table S4: Parameter recovery under the equal heritability (C) and full-moderation (D) scenarios ($N_{\text{rep}} = 1{,}000$). Estimate denotes the mean estimate across replicates, and bias its deviation from the true value. The empirical standard error (SE) is the standard deviation of the estimates across replicates, whereas the mean reported standard error is the average of the standard errors derived from the inverse AI matrix. $^{\dagger}$ indicates a parameter constrained to zero. Bias is not reported (–) for the scaling parameter $s$ when the equal-heritability model is misspecified, as no true value exists.

| Model | Parameter | Estimate | Bias | Empirical SE | Mean Reported SE |
|---|---|---|---|---|---|
| Scenario C: Proportional G×E with equal $h^2$, $\gamma_0 = 0.6325$, $\gamma_1 = -0.1581$, $\eta_0 = 0.7746$, $\eta_1 = -0.1936$ | | | | | |
| 1. Fully moderated | $\gamma_0$ | 0.6312 | -0.0012 | 0.0182 | 0.0174 |
| | $\gamma_1$ | -0.1577 | 0.0004 | 0.0093 | 0.0087 |
| | $\eta_0$ | 0.7739 | -0.0007 | 0.0119 | 0.0117 |
| | $\eta_1$ | -0.1943 | -0.0007 | 0.0067 | 0.0063 |
| 2. No moderation of $V_G$ | $\gamma_0$ | 0.3564 | -0.2760 | 0.0214 | 0.0151 |
| | $\gamma_1$ | $0^{\dagger}$ | 0.1581 | – | – |
| | $\eta_0$ | 0.9003 | 0.1257 | 0.0115 | 0.0104 |
| | $\eta_1$ | -0.2456 | -0.0519 | 0.0069 | 0.0054 |
| 3. No moderation of $V_E$ | $\gamma_0$ | 0.8381 | 0.2056 | 0.0190 | 0.0136 |
| | $\gamma_1$ | -0.3123 | -0.1541 | 0.0092 | 0.0068 |
| | $\eta_0$ | 0.5581 | -0.2165 | 0.0124 | 0.0081 |
| | $\eta_1$ | $0^{\dagger}$ | 0.1936 | – | – |
| 4. No moderation of $V_G$ and $V_E$ | $\gamma_0$ | 0.6323 | -0.0002 | 0.0192 | 0.0185 |
| | $\gamma_1$ | $0^{\dagger}$ | 0.1581 | – | – |
| | $\eta_0$ | 0.8859 | 0.1113 | 0.0125 | 0.0116 |
| | $\eta_1$ | $0^{\dagger}$ | 0.1936 | – | – |
| 5. Equal heritability | $\gamma_0$ | 0.6321 | -0.0003 | 0.0168 | 0.0160 |
| | $\gamma_1$ | -0.1588 | -0.0006 | 0.0048 | 0.0045 |
| | $s$ | 1.2227 | -0.0020 | 0.0444 | 0.0425 |
| Scenario D: Full G×E moderation with varying $h^2$, $\gamma_0 = 0.6325$, $\gamma_1 = -0.1581$, $\eta_0 = 0.7746$, $\eta_1 = 0.1936$ | | | | | |
| 1. Fully moderated | $\gamma_0$ | 0.6324 | 0.0000 | 0.0174 | 0.0168 |
| | $\gamma_1$ | -0.1581 | 0.0000 | 0.0088 | 0.0087 |
| | $\eta_0$ | 0.7737 | -0.0009 | 0.0125 | 0.0120 |
| | $\eta_1$ | 0.1934 | -0.0003 | 0.0083 | 0.0083 |
| 2. No moderation of $V_G$ | $\gamma_0$ | 0.6938 | 0.0614 | 0.0175 | 0.0169 |
| | $\gamma_1$ | $0^{\dagger}$ | 0.1581 | – | – |
| | $\eta_0$ | 0.8376 | 0.0630 | 0.0121 | 0.0114 |
| | $\eta_1$ | 0.0849 | -0.1088 | 0.0061 | 0.0056 |
| 3. No moderation of $V_E$ | $\gamma_0$ | 0.6356 | 0.0032 | 0.0192 | 0.0184 |
| | $\gamma_1$ | 0.0298 | 0.1879 | 0.0102 | 0.0076 |
| | $\eta_0$ | 0.8812 | 0.1066 | 0.0129 | 0.0117 |
| | $\eta_1$ | $0^{\dagger}$ | -0.1936 | – | – |
| 4. No moderation of $V_G$ and $V_E$ | $\gamma_0$ | 0.6327 | 0.0002 | 0.0193 | 0.0185 |
| | $\gamma_1$ | $0^{\dagger}$ | 0.1581 | – | – |
| | $\eta_0$ | 0.8853 | 0.1107 | 0.0126 | 0.0116 |
| | $\eta_1$ | $0^{\dagger}$ | -0.1936 | – | – |
| 5. Equal heritability | $\gamma_0$ | 0.6630 | 0.0305 | 0.0180 | 0.0178 |
| | $\gamma_1$ | 0.0324 | 0.1905 | 0.0029 | 0.0030 |
| | $s$ | 1.2871 | – | 0.0469 | 0.0468 |

#### B.6 Empirical Accuracy of the One-Step Efficient Estimator

Although the OSE estimator is asymptotically equivalent to the one that can be obtained using fully iterated REML, we assess this equivalence empirically in a finite sample using Simulation D. To this end, we compare the log-likelihoods evaluated at the HEC and OSE estimates with the maximized log-likelihood obtained using fully iterated Average Information REML (AI-REML). To keep computations manageable, we use a sample of $N = 5{,}000$ individuals and $S = 5{,}000$ SNPs. We run 100 replicates to keep the resulting figures readable.

Figure S1 presents violin plots of the parameter estimates. All three estimators are approximately unbiased. The OSE distributions are nearly indistinguishable from those of fully iterated AI-REML, whereas HEC estimates are 1.4 to 3.0 times more variable. Figure S2 compares the estimates across methods. OSE estimates lie close to the identity line, with correlations of 0.95-0.98 and root-mean-square differences of 0.005-0.006 relative to fully iterated AI-REML estimates. HEC estimates show substantially greater scatter, with corresponding correlations of 0.39-0.69 and root-mean-square differences of 0.025-0.051. Thus, a single AI update brings the HEC starting estimates close to the fully iterated REML estimates.

Figure S3 compares the log-likelihoods evaluated at the parameter estimates from each method. Relative to fully iterated AI-REML, the OSE estimator incurs a median log-likelihood loss of 0.007 units (95th percentile 0.39, maximum 4.2). The corresponding loss for HEC is substantially larger, with a median of 3.5 units (range 0.0494). A single AI update therefore closes a median of 99.8% of the HECREML log-likelihood gap and at least 95.5% in every replicate. Consequently, the OSEHEC and FULLHEC differences are nearly identical. On the likelihood-ratio scale, the discrepancy $2(\ell_{\text{FULL}} - \ell_{\text{OSE}})$ exceeds 1.0 in 5% of replicates and 3.84, the 5% critical value of a $\chi^2_1$ distribution, in only 1% of replicates.

Figure S4 further illustrates the agreement in log-likelihoods. Because fully iterated AI-REML maximizes the restricted log-likelihood, each point lies on or below the identity line, with its vertical distance from the line indicating the log-likelihood loss for that estimator and replicate. OSE points lie close to the identity line across replicates, whereas HEC points fall visibly below it in many cases.

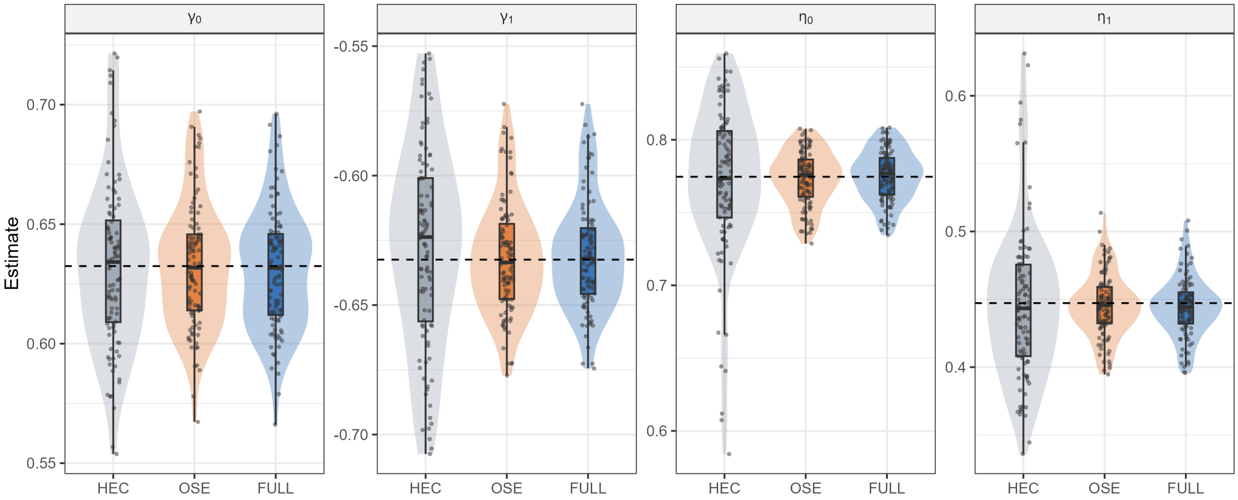


Figure S1: Distribution of estimated genetic ($\gamma$) and environmental ($\eta$) scale parameters across three estimators. Each panel shows one parameter estimated using Haseman-Elston regression (HEC; grey), a single AI-REML update from the HEC estimates (OSE; orange), or AI-REML iterated to convergence (FULL; blue). Violins display the density of the estimates, boxes indicate the median and interquartile range, and points represent individual simulation replicates. Dashed lines mark the true values. Signs are aligned to ensure positive intercepts, since the additive specification is invariant to reversing the signs of all elements of $\gamma$ or all elements of $\eta$.

.

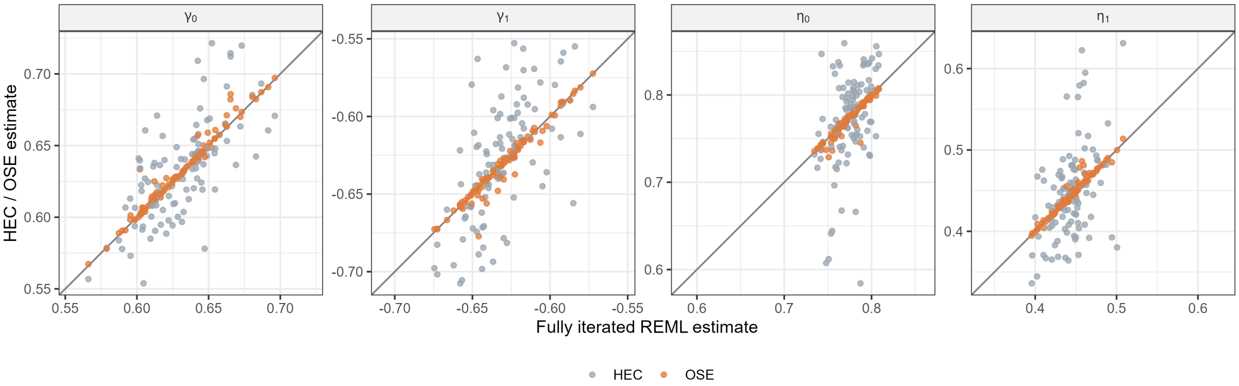


Figure S2: Comparison of HEC and One-Step Efficient (OSE) estimates with fully iterated AI-REML estimates. Each point represents one of 100 simulation replicates. The horizontal axis shows fully iterated AI-REML estimates, and the vertical axis shows estimates from Haseman-Elston regression (HEC; grey) or a single AI-REML update from the HEC estimates (OSE; orange). Each panel displays one parameter of the additive specification $\sigma_G(z) = \gamma_0 + \gamma_1 z$ and $\sigma_E(z) = \eta_0 + \eta_1 z$. Both axes use the same range, and the solid line indicates equality ($y = x$). Signs are aligned to ensure positive intercepts.

.

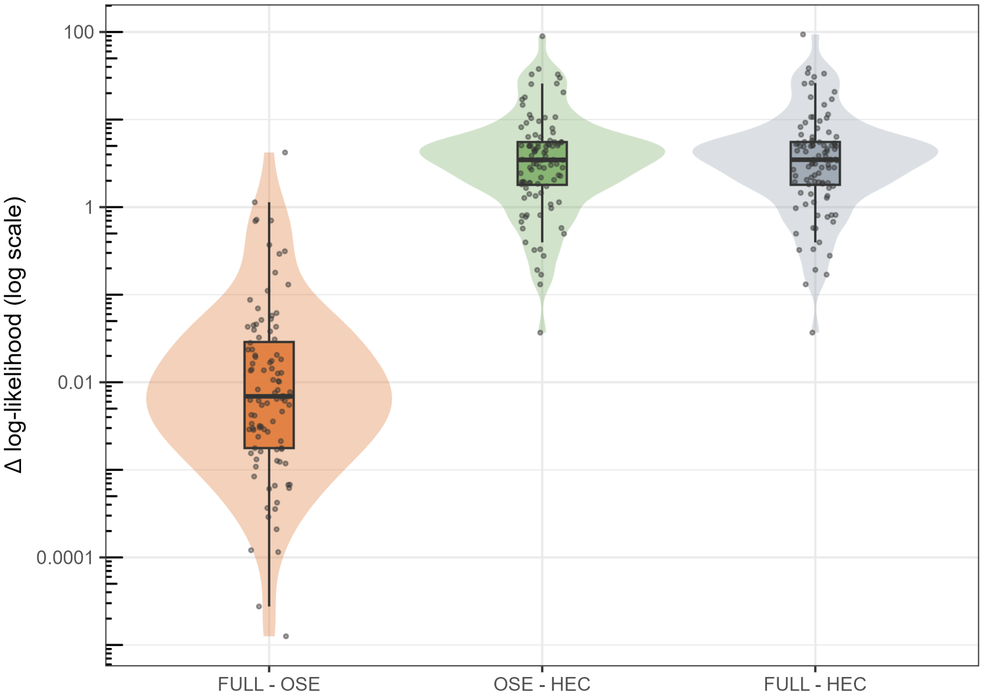


Figure S3: Pairwise log-likelihood differences between the three estimators across 100 simulation replicates. For each replicate, the log-likelihood is evaluated at the HEC, OSE, and fully iterated AI-REML estimates. The three columns show FULL-OSE (orange), the remaining loss after one AI-REML update, OSE-HEC (green), the gain from that update, and FULL-HEC (grey), the total gap between the HEC starting estimates and the REML optimum. All observed differences are positive and are displayed on a logarithmic scale. Violins show the density, boxes indicate the median and interquartile range, and points represent individual replicates.

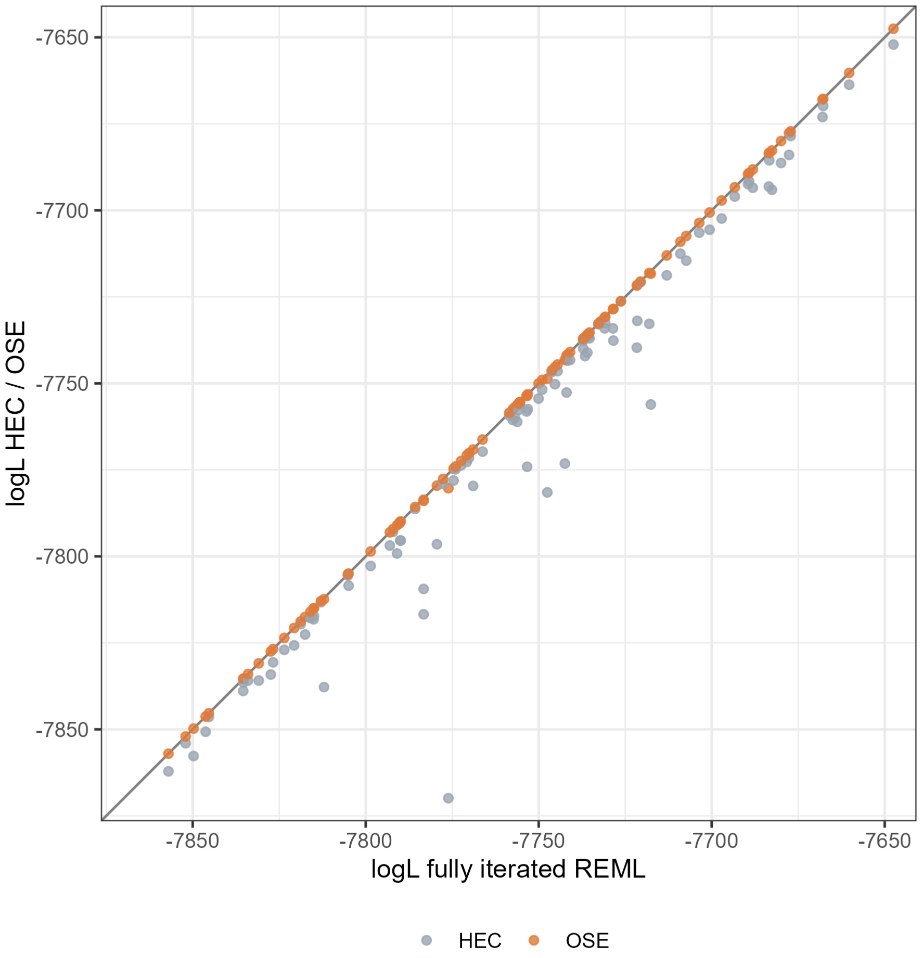


Figure S4: REML log-likelihoods evaluated at the HEC and one-step efficient (OSE) estimates compared with those from fully iterated AI-REML. Each point represents one of 100 simulation replicates. The horizontal axis shows the REML log-likelihood at the fully iterated AI-REML estimates, and the vertical axis shows its value at the HasemanElston (HEC; grey) or OSE (orange) estimates. Both axes use the same range, and the solid line indicates equality ($y = x$).

#### B.7 Power Calculation

In this subsection, we derive an approximation to the sampling variance of the moderation parameters, and hence to the power to detect G×E, in the spirit of Visscher et al. (2014). The approximation depends only on the sample size, the variance of the off-diagonal elements of the GRM, the hypothesised parameter values, and the distribution of the moderators. Hence, it requires neither an actual GRM nor simulated phenotypes. We focus on the additive specification throughout.

##### B.7.1 Setting and Assumptions

Consider the model in Equations 1 and 2 under the additive specification, and let $s_i = (\mathbf{D}_G)_{ii} = \mathbf{z}_i^\top \boldsymbol{\gamma}$ and $t_i = (\mathbf{D}_E)_{ii} = \mathbf{z}_i^\top \boldsymbol{\eta}$ denote the genetic and environmental standard deviation of individual $i$. We make the following assumptions:

(A1) **Unrelated individuals.** We write $\mathbf{A} = \mathbf{I} + \mathbf{B}$, where $(\mathbf{B})_{ii} = 0$. Hence, $A_{ii} = 1$ and the phenotypic variance of individual $i$ is given by $v_i = s_i^2 + t_i^2$, and we let $\mathbf{D}_P = \text{diag}(v_1, \ldots, v_N) = \mathbf{D}_G^2 + \mathbf{D}_E^2$. The off-diagonal elements of $\mathbf{A}$ are small, with mean approximately zero and second moment $\sigma_A^2 = \frac{1}{N(N-1)} \sum_{i \neq j} A_{ij}^2$. We define the total squared relatedness in the sample as

$$Q = \sum_{i \neq j} A_{ij}^2 = N(N-1)\sigma_A^2 \approx N^2 \sigma_A^2. \tag{110}$$

For $S$ independent SNPs, $\sigma_A^2 \approx 1/S$, whereas for real genotype data $\sigma_A^2 \approx 2 \times 10^{-5}$ (Visscher et al., 2014). The assumption $A_{ii} = 1$ is for convenience only: if $A_{ii} \neq 1$, all results below continue to hold upon setting $v_i = s_i^2 A_{ii} + t_i^2$ and $\nabla v_i = 2 \left( A_{ii} s_i \mathbf{z}_i^\top, t_i \mathbf{z}_i^\top \right)^\top$.

(A2) **No stratification.** The moderators $\mathbf{z}_i$ are independent of the GRM, and independently and identically distributed distributed across individuals.

(A3) **Low relatedness relative to sample size.** $N\sigma_A^2$ is well below $1/4$. Then the largest eigenvalue of $\mathbf{B}$, which is approximately $2\sqrt{N\sigma_A^2}$, is below one, so the expansion in Lemma 7 converges, and terms of third and higher order in $\mathbf{B}$ can be neglected.

(A4) **Fixed effects.** The fixed effects are correctly specified, i.e. $\mathbb{E}(\mathbf{y} \mid \mathbf{X}) = \mathbf{X}\boldsymbol{\beta}$, and their number is small relative to the sample size ($r \ll N$, where $r$ is the rank of $\mathbf{X}$). We therefore ignore the fixed-effect projection in the REML likelihood, which amounts to treating $\boldsymbol{\beta}$ as known. The relative effect of this simplification on the information is of the order $r/N$.

For any individual-specific quantity $g_i$ (a scalar, vector, or matrix depending on $\mathbf{z}_i$ and $\boldsymbol{\theta}$), we write $\mathbb{E}(g)$ for its expectation over the distribution of the moderators. By the law of large numbers, $N^{-1} \sum_{i=1}^N g_i \approx \mathbb{E}(g)$ for large $N$, and we use this approximation to replace sample averages by expectations throughout.

##### B.7.2 Expected Information

The expected information matrix of $\boldsymbol{\theta}$ is the $P \times P$ matrix with elements

$$(\mathcal{I})_{ab} = \frac{1}{2} \text{tr} \left( \mathbf{V}^{-1} \frac{\partial \mathbf{V}}{\partial \theta_a} \mathbf{V}^{-1} \frac{\partial \mathbf{V}}{\partial \theta_b} \right), \tag{111}$$

where we use $a$ and $b$ to index parameters. The inverse of the expected information matrix gives the asymptotic variance matrix of $\widehat{\boldsymbol{\theta}}$.

Substituting $\mathbf{A} = \mathbf{I} + \mathbf{B}$ into Equation 2 yields

$$\mathbf{V} = \mathbf{D}_P + \mathbf{D}_G \mathbf{B} \mathbf{D}_G. \tag{112}$$

Similarly, substituting $\mathbf{A} = \mathbf{I} + \mathbf{B}$ into the partial derivatives in Table S1, each partial derivative splits into a diagonal part and a pair part:

$$\frac{\partial \mathbf{V}}{\partial \theta_a} = \boldsymbol{\Delta}_a + \mathbf{F}_a \mathbf{B} \mathbf{D}_G + \mathbf{D}_G \mathbf{B} \mathbf{F}_a, \tag{113}$$

where $\mathbf{F}_a = \mathbf{D}_j$ and $\boldsymbol{\Delta}_a = 2\mathbf{D}_j \mathbf{D}_G$ if $\theta_a = \gamma_j$, and $\mathbf{F}_a = \mathbf{0}$ and $\boldsymbol{\Delta}_a = 2\mathbf{D}_j \mathbf{D}_E$ if $\theta_a = \eta_j$. Hence, $\mathbf{F}_a = \text{diag}\left(\partial s_1/\partial \theta_a, \ldots, \partial s_N/\partial \theta_a\right)$ and $\boldsymbol{\Delta}_a = \text{diag}\left(\partial v_1/\partial \theta_a, \ldots, \partial v_N/\partial \theta_a\right)$.

The diagonal part describes how the variances of individuals change. The pair part is linear in $\mathbf{B}$ and describes how the covariances between pairs of individuals change. Parameters $\boldsymbol{\eta}$ affect only the diagonal part. In vector form, for individual $i$ we have

$$\mathbf{f}_i = \frac{\partial s_i}{\partial \boldsymbol{\theta}} = \left( \begin{array}{c} \mathbf{z}_i \\ \hline \mathbf{0} \end{array} \right), \quad \text{and} \quad \nabla v_i = \frac{\partial v_i}{\partial \boldsymbol{\theta}} = 2 \left( \begin{array}{c} s_i \mathbf{z}_i \\ \hline t_i \mathbf{z}_i \end{array} \right). \tag{114}$$

##### B.7.3 Lemmas

**Lemma 6.** *Let $\boldsymbol{C}_1 = diag\left(c_{11}, \ldots, c_{1N}\right)$ and $\boldsymbol{C}_2 = diag\left(c_{21}, \ldots, c_{2N}\right)$, where $c_{1i}$ and $c_{2i}$ depend only on $\boldsymbol{z}_i$. Under (A1) and (A2), $tr\left(\boldsymbol{C}_1 \boldsymbol{B}\right) = 0$ and*

$$\mathbb{E}\left(tr\left(\boldsymbol{C}_1 \boldsymbol{B} \boldsymbol{C}_2 \boldsymbol{B}\right) | \boldsymbol{A}\right) = \sum_{i \neq j} B_{ij}^2 \, \mathbb{E}\left(c_1\right) \mathbb{E}\left(c_2\right) = Q \, \mathbb{E}\left(c_1\right) \mathbb{E}\left(c_2\right).$$

*Proof.* First, $\text{tr}\left(\mathbf{C}_1 \mathbf{B}\right) = \sum_i c_{1i} B_{ii} = 0$. Second, since $\mathbf{B}$ is symmetric,

$$\text{tr}\left(\mathbf{C}_1 \mathbf{B} \mathbf{C}_2 \mathbf{B}\right) = \sum_{i,j} c_{1i} B_{ij} c_{2j} B_{ji} = \sum_{i \neq j} B_{ij}^2 c_{1i} c_{2j}.$$

Here, the first equality sign is just by the definition of the trace, and for the second equality sign we use that for terms with $i = j$, $B_{ii} = 0$ by assumption A1 and hence the expression $\left(c_{1i} B_{ij} c_{2j} B_{ji}\right)$ is equal to zero so we can remove it, which brings us to the second equality. For $i \neq j$, $c_{1i}$ and $c_{2j}$ pertain to different individuals and are, by (A2), independent of each other and of $\mathbf{A}$. $\square$

By the cyclic property of the trace, every term in Equation 111 with two factors $\mathbf{B}$ that are separated by diagonal matrices can be written in the form $\text{tr}\left(\mathbf{C}_1 \mathbf{B} \mathbf{C}_2 \mathbf{B}\right)$. For instance, $\text{tr}\left(\mathbf{B}^2 \mathbf{C}\right) = \text{tr}\left(\mathbf{C} \mathbf{B} \mathbf{I} \mathbf{B}\right)$, which has expectation $Q \, \mathbb{E}\left(c\right)$.

**Lemma 7.** *Let $\boldsymbol{H} = \boldsymbol{D}_G \boldsymbol{D}_P^{-1}$ and $\boldsymbol{D}_h = \boldsymbol{D}_G^2 \boldsymbol{D}_P^{-1} = diag\left(h_1^2, \ldots, h_N^2\right)$, where $h_i^2 = s_i^2/v_i$ is the SNP-based heritability of individual $i$. Under (A1) and (A3),*

$$\boldsymbol{V}^{-1} = \boldsymbol{D}_P^{-1} - \boldsymbol{H} \boldsymbol{B} \boldsymbol{H} + \boldsymbol{H} \boldsymbol{B} \boldsymbol{D}_h \boldsymbol{B} \boldsymbol{H} + \mathcal{O}\left(\boldsymbol{B}^3\right).$$

*Proof.* Write $\mathbf{V} = \mathbf{D}_P^{1/2} \left(\mathbf{I} + \widetilde{\mathbf{B}}\right) \mathbf{D}_P^{1/2}$, where $\widetilde{\mathbf{B}} = \mathbf{D}_P^{-1/2} \mathbf{D}_G \mathbf{B} \mathbf{D}_G \mathbf{D}_P^{-1/2}$. Next, we apply the Neumann series to $\left(\mathbf{I} + \widetilde{\mathbf{B}}\right)^{-1} = \mathbf{I} - \widetilde{\mathbf{B}} + \widetilde{\mathbf{B}}^2 - \ldots$. After noticing that $\mathbf{D}_P^{-1/2} \mathbf{D}_P^{-1/2} \mathbf{D}_G = \mathbf{H}$, the expression for $\mathbf{V}^{-1}$ follows.

Note that this series converges if and only if $\widetilde{\mathbf{B}}^p \to \mathbf{0}$ as $p \to \infty$, which, as $\widetilde{\mathbf{B}}$ is symmetric, is equivalent to $\|\widetilde{\mathbf{B}}\|_2 < 1$. This holds under (A3), since $\|\widetilde{\mathbf{B}}\|_2 \leq (\max_i h_i^2) \|\mathbf{B}\|_2 \leq \|\mathbf{B}\|_2 < 1$. This means that in practice, the relatedness is not too large given the sample size. □

##### B.7.4 Approximate Information Matrix

For individual $i$, we define

$$h_i = \frac{s_i}{\sqrt{v_i}}, \quad \mathbf{p}_i = \frac{\nabla v_i}{v_i}, \quad \text{and} \quad \mathbf{k}_i = \frac{1}{\sqrt{v_i}} \left( \mathbf{f}_i - \frac{s_i}{v_i} \nabla v_i \right), \tag{115}$$

where $h_i^2$ is the SNP-based heritability of individual $i$, and $\mathbf{p}_i = \nabla \log(v_i)$ is the relative change in the phenotypic variance of individual $i$ as $\boldsymbol{\theta}$ changes. Moreover, $\mathbf{k}_i = \sqrt{v_i}\, \nabla (s_i/v_i)$, where $s_i/v_i$ is the coefficient of the best linear predictor of the standardised genetic value of individual $i$ based on their phenotype. Hence, $\mathbf{k}_i$ captures how strongly the phenotype of individual $i$ reflects their genetic value changes with $\boldsymbol{\theta}$, scaled by the phenotypic standard deviation.

**Theorem 8.** *Under (A1)–(A4), up to terms of order $\boldsymbol{B}^3$, the expected information matrix is given by*

$$\mathcal{I} \approx \frac{N}{2} \mathbb{E}\left(\boldsymbol{p}\boldsymbol{p}^\top\right) + Q \left( \mathbb{E}\left(h^2\right) \mathbb{E}\left(\boldsymbol{k}\boldsymbol{k}^\top\right) + \mathbb{E}(h\boldsymbol{k})\, \mathbb{E}(h\boldsymbol{k})^\top - \frac{1}{2} \mathbb{E}\left(h^2 \boldsymbol{p}\right) \mathbb{E}\left(h^2 \boldsymbol{p}\right)^\top \right). \tag{116}$$

*Proof.* Let $w_i = 1/v_i$, and let $f_{a,i}$ and $\delta_{a,i}$ denote the $a$-th elements of $\mathbf{f}_i$ and $\nabla v_i$, so that $\mathbf{F}_a = \text{diag}(f_{a,1}, \ldots, f_{a,N})$ and $\boldsymbol{\Delta}_a = \text{diag}(\delta_{a,1}, \ldots, \delta_{a,N})$. We write Equation 113 as $\partial \mathbf{V} / \partial \theta_a = \boldsymbol{\Delta}_a + \mathbf{G}_a$, where $\mathbf{G}_a = \mathbf{F}_a \mathbf{B} \mathbf{D}_G + \mathbf{D}_G \mathbf{B} \mathbf{F}_a$, and we write Lemma 7 as $\mathbf{V}^{-1} = \mathbf{L}_0 + \mathbf{L}_1 + \mathbf{L}_2$, where

$$\mathbf{L}_0 = \mathbf{D}_P^{-1}, \quad \mathbf{L}_1 = -\mathbf{H}\mathbf{B}\mathbf{H}, \quad \text{and} \quad \mathbf{L}_2 = \mathbf{H}\mathbf{B}\mathbf{D}_h\mathbf{B}\mathbf{H}.$$

The subscript counts the factors $\mathbf{B}$, and $\mathbf{G}_a$ contains one factor $\mathbf{B}$. All other matrices are diagonal, and the relevant products of diagonal matrices have the following diagonal elements:

$$\begin{aligned}
\left(\mathbf{D}_G \mathbf{D}_P^{-1}\right)_{ii} &= (\mathbf{H})_{ii} = s_i w_i, & \left(\mathbf{D}_G \mathbf{D}_P^{-1} \mathbf{D}_G\right)_{ii} &= (\mathbf{H}\mathbf{D}_G)_{ii} = h_i^2, \\
\left(\mathbf{H}^2\right)_{ii} &= h_i^2 w_i, & \left(\mathbf{H} \mathbf{D}_P^{-1} \mathbf{H}\right)_{ii} &= h_i^2 w_i^2.
\end{aligned}$$

Substituting into Equation 111 yields

$$(\mathcal{I})_{ab} = \frac{1}{2} \text{tr}\left( (\mathbf{L}_0 + \mathbf{L}_1 + \mathbf{L}_2) (\boldsymbol{\Delta}_a + \mathbf{G}_a) (\mathbf{L}_0 + \mathbf{L}_1 + \mathbf{L}_2) (\boldsymbol{\Delta}_b + \mathbf{G}_b) \right).$$

Each term of the expanded product is the trace of a product of diagonal matrices and factors $\mathbf{B}$. We sort these terms by their number of factors $\mathbf{B}$:

- terms with one factor $\mathbf{B}$ can be rotated to the form $\text{tr}(\mathbf{C}\mathbf{B})$, and they disappear by Lemma 6;
- terms with two factors $\mathbf{B}$ can be rotated to the form $\text{tr}(\mathbf{C}_1 \mathbf{B} \mathbf{C}_2 \mathbf{B})$, which has expectation $Q\, \mathbb{E}(c_1)\, \mathbb{E}(c_2)$ by Lemma 6;
- terms with three or more factors $\mathbf{B}$ are neglected under (A3), as $\mathbf{B}^k \to 0$ for $k \geq 3$.

Below, we list each trace with its rotated form and its value.

*Order zero.* The only term without factors $\mathbf{B}$ is

$$\frac{1}{2}\mathrm{tr}\left(\mathbf{L}_0\boldsymbol{\Delta}_a\mathbf{L}_0\boldsymbol{\Delta}_b\right) = \frac{1}{2}\sum_i w_i^2\delta_{a,i}\delta_{b,i} = \frac{N}{2}\mathbb{E}\left(w^2\delta_a\delta_b\right).$$

*Order two, part 1: both factors from the pair parts*, i.e. $\mathrm{tr}\left(\mathbf{L}_0\mathbf{G}_a\mathbf{L}_0\mathbf{G}_b\right)$. Expanding $\mathbf{G}_a$ and $\mathbf{G}_b$ yields four traces:

$$\begin{aligned}
\mathrm{tr}\left(\mathbf{D}_P^{-1}\mathbf{F}_a\mathbf{B}\mathbf{D}_G\mathbf{D}_P^{-1}\mathbf{F}_b\mathbf{B}\mathbf{D}_G\right) &= \mathrm{tr}\left(\left(\mathbf{D}_G\mathbf{D}_P^{-1}\mathbf{F}_a\right)\mathbf{B}\left(\mathbf{D}_G\mathbf{D}_P^{-1}\mathbf{F}_b\right)\mathbf{B}\right) && \to Q\,\mathbb{E}\left(swf_a\right)\mathbb{E}\left(swf_b\right), \\
\mathrm{tr}\left(\mathbf{D}_P^{-1}\mathbf{F}_a\mathbf{B}\mathbf{D}_G\mathbf{D}_P^{-1}\mathbf{D}_G\mathbf{B}\mathbf{F}_b\right) &= \mathrm{tr}\left(\left(\mathbf{F}_b\mathbf{D}_P^{-1}\mathbf{F}_a\right)\mathbf{B}\mathbf{D}_h\mathbf{B}\right) && \to Q\,\mathbb{E}\left(wf_af_b\right)\mathbb{E}\left(h^2\right), \\
\mathrm{tr}\left(\mathbf{D}_P^{-1}\mathbf{D}_G\mathbf{B}\mathbf{F}_a\mathbf{D}_P^{-1}\mathbf{F}_b\mathbf{B}\mathbf{D}_G\right) &= \mathrm{tr}\left(\mathbf{D}_h\mathbf{B}\left(\mathbf{F}_a\mathbf{D}_P^{-1}\mathbf{F}_b\right)\mathbf{B}\right) && \to Q\,\mathbb{E}\left(h^2\right)\mathbb{E}\left(wf_af_b\right), \\
\mathrm{tr}\left(\mathbf{D}_P^{-1}\mathbf{D}_G\mathbf{B}\mathbf{F}_a\mathbf{D}_P^{-1}\mathbf{D}_G\mathbf{B}\mathbf{F}_b\right) &= \mathrm{tr}\left(\left(\mathbf{F}_b\mathbf{D}_P^{-1}\mathbf{D}_G\right)\mathbf{B}\left(\mathbf{F}_a\mathbf{D}_P^{-1}\mathbf{D}_G\right)\mathbf{B}\right) && \to Q\,\mathbb{E}\left(swf_b\right)\mathbb{E}\left(swf_a\right).
\end{aligned}$$

Hence, part 1 equals

$$Q\left(2\mathbb{E}\left(swf_a\right)\mathbb{E}\left(swf_b\right) + 2\mathbb{E}\left(h^2\right)\mathbb{E}\left(wf_af_b\right)\right).$$

*Order two, part 2: one factor from a pair part and one from an inverse.* There are four such products: $\mathrm{tr}\left(\mathbf{L}_1\mathbf{G}_a\mathbf{L}_0\boldsymbol{\Delta}_b\right)$, $\mathrm{tr}\left(\mathbf{L}_0\mathbf{G}_a\mathbf{L}_1\boldsymbol{\Delta}_b\right)$, $\mathrm{tr}\left(\mathbf{L}_1\boldsymbol{\Delta}_a\mathbf{L}_0\mathbf{G}_b\right)$, and $\mathrm{tr}\left(\mathbf{L}_0\boldsymbol{\Delta}_a\mathbf{L}_1\mathbf{G}_b\right)$. The first product expands to

$$\begin{aligned}
-\mathrm{tr}\left(\mathbf{H}\mathbf{B}\mathbf{H}\mathbf{F}_a\mathbf{B}\mathbf{D}_G\mathbf{D}_P^{-1}\boldsymbol{\Delta}_b\right) &= -\mathrm{tr}\left(\left(\mathbf{D}_G\mathbf{D}_P^{-1}\boldsymbol{\Delta}_b\mathbf{H}\right)\mathbf{B}\left(\mathbf{H}\mathbf{F}_a\right)\mathbf{B}\right) && \to -Q\,\mathbb{E}\left(h^2w\delta_b\right)\mathbb{E}\left(swf_a\right), \\
-\mathrm{tr}\left(\mathbf{H}\mathbf{B}\mathbf{H}\mathbf{D}_G\mathbf{B}\mathbf{F}_a\mathbf{D}_P^{-1}\boldsymbol{\Delta}_b\right) &= -\mathrm{tr}\left(\left(\mathbf{F}_a\mathbf{D}_P^{-1}\boldsymbol{\Delta}_b\mathbf{H}\right)\mathbf{B}\left(\mathbf{H}\mathbf{D}_G\right)\mathbf{B}\right) && \to -Q\,\mathbb{E}\left(sw^2f_a\delta_b\right)\mathbb{E}\left(h^2\right),
\end{aligned}$$

and the second product expands to

$$\begin{aligned}
-\mathrm{tr}\left(\mathbf{D}_P^{-1}\mathbf{F}_a\mathbf{B}\mathbf{D}_G\mathbf{H}\mathbf{B}\mathbf{H}\boldsymbol{\Delta}_b\right) &= -\mathrm{tr}\left(\left(\mathbf{H}\boldsymbol{\Delta}_b\mathbf{D}_P^{-1}\mathbf{F}_a\right)\mathbf{B}\left(\mathbf{D}_G\mathbf{H}\right)\mathbf{B}\right) && \to -Q\,\mathbb{E}\left(sw^2f_a\delta_b\right)\mathbb{E}\left(h^2\right), \\
-\mathrm{tr}\left(\mathbf{D}_P^{-1}\mathbf{D}_G\mathbf{B}\mathbf{F}_a\mathbf{H}\mathbf{B}\mathbf{H}\boldsymbol{\Delta}_b\right) &= -\mathrm{tr}\left(\left(\mathbf{H}\boldsymbol{\Delta}_b\mathbf{D}_P^{-1}\mathbf{D}_G\right)\mathbf{B}\left(\mathbf{F}_a\mathbf{H}\right)\mathbf{B}\right) && \to -Q\,\mathbb{E}\left(h^2w\delta_b\right)\mathbb{E}\left(swf_a\right).
\end{aligned}$$

The third and fourth products follow by interchanging $a$ and $b$. Hence, part 2 equals

$$-Q\left(2\mathbb{E}\left(h^2w\delta_b\right)\mathbb{E}\left(swf_a\right) + 2\mathbb{E}\left(h^2w\delta_a\right)\mathbb{E}\left(swf_b\right) + 2\mathbb{E}\left(h^2\right)\mathbb{E}\left(sw^2\left(f_a\delta_b + f_b\delta_a\right)\right)\right).$$

*Order two, part 3: both factors from the inverses.* In this case, both partial derivatives contribute their diagonal parts, and there are three products:

$$\begin{aligned}
\mathrm{tr}\left(\mathbf{L}_2\boldsymbol{\Delta}_a\mathbf{L}_0\boldsymbol{\Delta}_b\right) &= \mathrm{tr}\left(\left(\mathbf{H}\boldsymbol{\Delta}_a\mathbf{D}_P^{-1}\boldsymbol{\Delta}_b\mathbf{H}\right)\mathbf{B}\mathbf{D}_h\mathbf{B}\right) && \to Q\,\mathbb{E}\left(h^2w^2\delta_a\delta_b\right)\mathbb{E}\left(h^2\right), \\
\mathrm{tr}\left(\mathbf{L}_0\boldsymbol{\Delta}_a\mathbf{L}_2\boldsymbol{\Delta}_b\right) &= \mathrm{tr}\left(\left(\mathbf{H}\boldsymbol{\Delta}_b\mathbf{D}_P^{-1}\boldsymbol{\Delta}_a\mathbf{H}\right)\mathbf{B}\mathbf{D}_h\mathbf{B}\right) && \to Q\,\mathbb{E}\left(h^2w^2\delta_a\delta_b\right)\mathbb{E}\left(h^2\right), \\
\mathrm{tr}\left(\mathbf{L}_1\boldsymbol{\Delta}_a\mathbf{L}_1\boldsymbol{\Delta}_b\right) &= \mathrm{tr}\left(\left(\mathbf{H}\boldsymbol{\Delta}_b\mathbf{H}\right)\mathbf{B}\left(\mathbf{H}\boldsymbol{\Delta}_a\mathbf{H}\right)\mathbf{B}\right) && \to Q\,\mathbb{E}\left(h^2w\delta_b\right)\mathbb{E}\left(h^2w\delta_a\right),
\end{aligned}$$

where we used $\left(\mathbf{H}\boldsymbol{\Delta}_a\mathbf{D}_P^{-1}\boldsymbol{\Delta}_b\mathbf{H}\right)_{ii} = s_i^2w_i^3\delta_{a,i}\delta_{b,i} = h_i^2w_i^2\delta_{a,i}\delta_{b,i}$. Hence, part 3 equals

$$Q\left(2\mathbb{E}\left(h^2\right)\mathbb{E}\left(h^2w^2\delta_a\delta_b\right) + \mathbb{E}\left(h^2w\delta_a\right)\mathbb{E}\left(h^2w\delta_b\right)\right).$$

Adding the term of order zero to half the sum of parts 1-3 yields

$$
\begin{aligned}
(\mathcal{I})_{ab} \approx {} & \frac{N}{2}\mathbb{E}\left(w^2\delta_a\delta_b\right) \\
& + \frac{Q}{2}\Big(2\mathbb{E}\left(h^2\right)\left(\mathbb{E}\left(wf_af_b\right) - \mathbb{E}\left(sw^2\left(f_a\delta_b + f_b\delta_a\right)\right) + \mathbb{E}\left(h^2w^2\delta_a\delta_b\right)\right) \\
& \quad + 2\mathbb{E}\left(swf_a\right)\mathbb{E}\left(swf_b\right) - 2\mathbb{E}\left(h^2w\delta_a\right)\mathbb{E}\left(swf_b\right) \\
& \quad - 2\mathbb{E}\left(h^2w\delta_b\right)\mathbb{E}\left(swf_a\right) + \mathbb{E}\left(h^2w\delta_a\right)\mathbb{E}\left(h^2w\delta_b\right)\Big).
\end{aligned}
\tag{117}
$$

We will now simplify this expression from Equation 117.

*Simplification of the first line.* Since $h^2w^2 = s^2w^3$, the three terms that multiply $2\mathbb{E}\left(h^2\right)$ form a perfect square:

$$
\mathbb{E}\left(w\left(f_a - sw\delta_a\right)\left(f_b - sw\delta_b\right)\right) = \mathbb{E}\left(k_ak_b\right),
$$

where $k_{a,i} = w_i^{1/2}\left(f_{a,i} - s_iw_i\delta_{a,i}\right)$ is the $a$-th element of $\mathbf{k}_i$ in Equation 115. Hence, the first line within the brackets equals $2\mathbb{E}\left(h^2\right)\mathbb{E}\left(k_ak_b\right)$.

*Simplification of the second line.* Let $\alpha_a = \mathbb{E}\left(swf_a\right)$ and $\beta_a = \mathbb{E}\left(h^2w\delta_a\right)$. Then the second line within the brackets equals

$$
2\alpha_a\alpha_b - 2\beta_a\alpha_b - 2\alpha_a\beta_b + \beta_a\beta_b = 2\left(\alpha_a - \beta_a\right)\left(\alpha_b - \beta_b\right) - \beta_a\beta_b.
$$

Moreover, $\beta_a = \mathbb{E}\left(\left(s^2/v\right)\left(\delta_a/v\right)\right) = \mathbb{E}\left(h^2p_a\right)$, and

$$
\alpha_a - \beta_a = \mathbb{E}\left(sw\left(f_a - sw\delta_a\right)\right) = \mathbb{E}\left(\frac{s}{\sqrt{v}} \cdot \frac{f_a - sw\delta_a}{\sqrt{v}}\right) = \mathbb{E}\left(hk_a\right).
$$

Hence, the second line equals $2\mathbb{E}\left(hk_a\right)\mathbb{E}\left(hk_b\right) - \mathbb{E}\left(h^2p_a\right)\mathbb{E}\left(h^2p_b\right)$.

*Result.* Finally, since $w^2\delta_a\delta_b = p_ap_b$, we have that

$$
(\mathcal{I})_{ab} \approx \frac{N}{2}\mathbb{E}\left(p_ap_b\right) + Q\left(\mathbb{E}\left(h^2\right)\mathbb{E}\left(k_ak_b\right) + \mathbb{E}\left(hk_a\right)\mathbb{E}\left(hk_b\right) - \frac{1}{2}\mathbb{E}\left(h^2p_a\right)\mathbb{E}\left(h^2p_b\right)\right),
$$

which is element $a, b$ of Equation 116. $\square$

The two terms in Equation 116 have a clear interpretation. The first term is of the order $N$ and stems from the variances of individuals alone (i.e. from $y_i^2$). It is the information of a heteroskedastic regression, and it only identifies how the *phenotypic* variance $v_i$ depends on $\mathbf{z}_i$. The second term is of the order $N^2\sigma_A^2$ and stems from pairs of individuals. It is the only source of information that separates genetic from environmental variance. Consider the case without moderators, so that every individual has the same genetic variance $\sigma_G^2$, environmental variance $\sigma_E^2$, and phenotypic variance $v_i = \sigma_G^2 + \sigma_E^2$. Two kinds of changes to these parameters can be distinguished. First, increasing both $\sigma_G^2$ and $\sigma_E^2$ changes the phenotypic variance $v_i$. Such a change is visible in the variance of each individual, so that the corresponding information grows with $N$. Second, increasing $\sigma_G^2$ and decreasing $\sigma_E^2$ by the same amount leaves $v_i$ unchanged. Such a change is invisible in the variance of each individual and only affects the covariances between pairs of individuals, $\mathbb{C}\mathrm{ov}\left(y_i, y_j\right) = \sigma_G^2A_{ij}$. Applying Equation 116 to this second type of change, the terms of order $N$ cancel, and the information equals $Q/2$. Since separating $\sigma_G^2$ from $\sigma_E^2$ relies entirely on this second type of change, it follows that $\mathbb{V}\mathrm{ar}\left(\widehat{\sigma}_G^2\right) \approx 2/Q = 2/\left(N^2\sigma_A^2\right)$, which is

Equation 4 in Visscher et al. (2014).

##### B.7.5 Single Moderator

As in the simulation design described above, we now consider $M = 2$ with $\mathbf{z}_i = (1, z_{i1})^\top$, $\boldsymbol{\gamma} = (\gamma_0, \gamma_1)^\top$, and $\boldsymbol{\eta} = (\eta_0, \eta_1)^\top$. We assume that the moderator has mean zero and variance $\sigma_z^2$. Our main interest is in the test of $H_0\colon \gamma_1 = 0$ in Model 1 (i.e. with all four parameters free).

To do so, we evaluate Equation 116 at $\gamma_1 = 0$ and at the hypothesised values of the remaining parameters. Then $s_i = \gamma_0$ is constant, $t_i = \eta_0 + \eta_1 z_{i1}$, and $v_i = \gamma_0^2 + t_i^2$. With $\boldsymbol{\theta} = (\gamma_0, \gamma_1, \eta_0, \eta_1)^\top$, the vectors in Equation 114 and 115 are based on

$$\mathbf{f}_i = \begin{pmatrix} 1 \\ z_{i1} \\ 0 \\ 0 \end{pmatrix}, \quad \nabla v_i = 2 \begin{pmatrix} \gamma_0 \\ \gamma_0 z_{i1} \\ t_i \\ t_i z_{i1} \end{pmatrix}, \quad \text{and} \quad h_i^2 = \frac{\gamma_0^2}{v_i}.$$

**Theorem 9.** *Suppose, in addition, that $\eta_1 = 0$ (so no moderation on the environmental component), and normalise the phenotype such that $\gamma_0^2 = h^2$ and $\eta_0^2 = 1 - h^2$. Then $v_i = 1$ for all individuals, and*

$$\mathbb{V}ar(\widehat{\gamma}_1) \approx \frac{1}{\sigma_z^2} \left( \frac{1}{h^2 N^2 \sigma_A^2} + \frac{2h^2}{N} \right). \tag{118}$$

*Proof.* With $v_i = 1$, every cross term between an intercept and a slope contains a single factor $z_{i1}$ and, since $\mathbb{E}(z_1) = 0$, has expectation zero. Therefore, $\mathcal{I}$ becomes block diagonal, and hence the block corresponding to the slopes $(\gamma_1, \eta_1)$ can be inverted on its own. For the slopes, $\mathbf{p}_i = 2z_{i1}(\gamma_0, \eta_0)^\top$ and $\mathbf{k}_i = z_{i1}(1 - 2h^2, -2\gamma_0\eta_0)^\top$, while $\mathbb{E}(h\mathbf{k}) = \mathbb{E}(h^2\mathbf{p}) = \mathbf{0}$. Writing $c = 1 - 2h^2$, we have that

$$\mathcal{I}_{\text{slopes}} = \sigma_z^2 \begin{pmatrix} h^2(2N + c^2 Q) & \gamma_0\eta_0(2N - 2h^2 cQ) \\ \gamma_0\eta_0(2N - 2h^2 cQ) & (1 - h^2)(2N + 4h^4 Q) \end{pmatrix}.$$

In the determinant of this matrix, the terms in $N^2$ and in $Q^2$ cancel. Since $4h^4 + c^2 + 4h^2 c = 1$, the determinant equals $2\sigma_z^4 NQ\, h^2(1 - h^2)$. Then $\mathbb{V}\text{ar}(\widehat{\gamma}_1) = (\mathcal{I}_{\text{slopes}})_{22} / |\mathcal{I}_{\text{slopes}}|$ yields Equation 118. $\square$

The first term in Equation 118 stems from pairs of individuals and mirrors Visscher et al. (2014). The second term equals $\gamma_0^2$ times the variance of the estimated slope of the phenotypic variance in $z_{i1}$, and stems from the variances of individuals. The ratio of the second term to the first term equals $2h^4 N\sigma_A^2$, which, under (A3), is below $\frac{1}{2}h^4$. As a result, the first term typically dominates, such that $\mathbb{V}\text{ar}(\widehat{\gamma}_1) \approx 1/(\sigma_z^2 h^2 N^2 \sigma_A^2)$. Hence, the noncentrality parameter grows approximately with $N^2$ rather than with $N$, similar to the SNP-based heritability.

**Environmental Moderation.** If $\eta_1 \neq 0$, the phenotypic variance $v_i$ varies across individuals. Averages such as $\mathbb{E}(z_1/v)$ and $\mathbb{E}(tz_1/v^2)$ are then nonzero, such that the blocks corresponding to intercepts and slopes no longer decouple. In this case, $\mathbb{V}\text{ar}(\widehat{\gamma}_1) = (\mathcal{I}^{-1})_{22}$ is obtained by inverting the full $4 \times 4$ matrix in Equation 116.

The resulting variance is typically *smaller* than in Equation 118. To see why, notice that, close to $\gamma_1 = 0$, the term of order $N$ in Equation 116 only depends on the variance function

$$v\left(z_1\right) = \left(\gamma_0^2 + \eta_0^2\right) + 2\left(\gamma_0\gamma_1 + \eta_0\eta_1\right)z_1 + \eta_1^2 z_1^2.$$

- If $\eta_1 = 0$, the quadratic term is uninformative and $\mathbb{E}\left(\mathbf{p}\mathbf{p}^\top\right)$ has rank two. Separating $\gamma_1$ from $\eta_1$ then requires pairs of individuals, yielding the first term in Equation 118.

- If $\eta_1 \neq 0$, the quadratic term identifies $\eta_1$ from the variances of individuals alone, and the rank of $\mathbb{E}\left(\mathbf{p}\mathbf{p}^\top\right)$ increases to three. Given $\eta_1$, the linear term identifies $\gamma_0\gamma_1$ up to $\eta_0\eta_1$. The only remaining direction that cannot be identified from the variances of individuals is $\left(-\eta_0, -\eta_1, \gamma_0, 0\right)^\top$, which redistributes the variance at $z_1 = 0$ between the genetic and environmental components. Its element corresponding to $\gamma_1$ equals $-\eta_1$, so pairs of individuals are only needed to identify the baseline heritability.

For small moderation and $N\sigma_A^2 \to 0$, this yields $\mathbb{V}\text{ar}\left(\widehat{\gamma}_1\right) \approx \eta_1^2 / \left(2h^2\left(1 - h^2\right)Q\right)$. For symmetric moderators, this limit is only accurate if $N\sigma_A^2 \ll \eta_1^4 \mathbb{V}\text{ar}\left(z_1^2\right) / \left(1 - h^2\right)^2$, which rarely holds in practice, so power should be computed from Equation 116. The gain relies on $\left(\mathbf{D}_E\right)_{ii}$ being exactly linear in $z_{i1}$; if it is not, estimates of $\gamma_1$ may be biased (*cf.* Simulations C and D).

Two further caveats apply. First, the gain from curvature requires the moderator to take more than two values. For a binary moderator, $z_1^2$ is a linear function of $z_1$, so that $\eta_1 \neq 0$ affects precision only by changing $v_i$. Second, for skewed moderators, environmental moderation can also lower power, depending on whether it reduces or increases the environmental variance in the tail of the moderator distribution. We therefore recommend using the hypothesised value of $\eta_1$ and the empirical distribution of the moderator.

##### B.7.6 Power and Required Sample Size

**Power.** Under the alternative hypothesis, the Wald statistic $\widehat{\gamma}_1^2 / \mathbb{V}\text{ar}\left(\widehat{\gamma}_1\right)$ is asymptotically $\chi_1^2\left(\lambda\right)$ distributed, with noncentrality parameter

$$\lambda = \frac{\gamma_1^2}{\mathbb{V}\text{ar}\left(\widehat{\gamma}_1\right)}, \quad \text{where} \quad \mathbb{V}\text{ar}\left(\widehat{\gamma}_1\right) = \left(\mathcal{I}^{-1}\right)_{22}. \tag{119}$$

Hence, the power of a two-sided test at significance level $\alpha$ equals

$$1 - \beta = \Phi\left(\sqrt{\lambda} - \Phi^{-1}\left(1 - \alpha/2\right)\right) + \Phi\left(-\sqrt{\lambda} - \Phi^{-1}\left(1 - \alpha/2\right)\right). \tag{120}$$

The effect can be specified through the proportion of expected genetic variance due to moderation, $\pi_G = \gamma_1^2\sigma_z^2 / \left(\gamma_0^2 + \gamma_1^2\sigma_z^2\right)$, which implies $\gamma_1^2 = \gamma_0^2\pi_G / \left(\left(1 - \pi_G\right)\sigma_z^2\right)$. For instance, $\pi_G \approx 0.16$ in Simulations B–D.

**Likelihood-Ratio Tests.** Under local alternatives, the Wald test and the LRT are asymptotically equivalent (Davidson and MacKinnon, 1987). Hence, Equations 119 and 120 also give the power of the LRT that compares Model 2 against Model 1. More generally, for $R$ linear constraints $\mathbf{W}\boldsymbol{\theta} - \mathbf{v} = \mathbf{0}$ (e.g. Models 2–4), the LRT statistic is asymptotically $\chi_R^2\left(\lambda\right)$ distributed, where

$$\lambda = \left(\mathbf{W}\boldsymbol{\theta} - \mathbf{v}\right)^\top \left(\mathbf{W}\mathcal{I}^{-1}\mathbf{W}^\top\right)^{-1} \left(\mathbf{W}\boldsymbol{\theta} - \mathbf{v}\right),$$

and power equals the probability that a $\chi^2_R(\lambda)$ variate exceeds the $1 - \alpha$ quantile of the $\chi^2_R$ distribution. For the nonlinear constraint of Model 5, the constraint can be linearised at $\boldsymbol{\theta}$.

**Dependence on Sample Size.** By Theorem 8, the information matrix can be written as

$$
\begin{aligned}
\mathcal{I} &= N\mathcal{A}_0 + N^2\sigma_A^2\mathcal{A}_1, \quad \text{where} \quad \mathcal{A}_0 = \frac{1}{2}\mathbb{E}\left(\mathbf{p}\mathbf{p}^\top\right), \\
\mathcal{A}_1 &= \mathbb{E}\left(h^2\right)\mathbb{E}\left(\mathbf{k}\mathbf{k}^\top\right) + \mathbb{E}\left(h\mathbf{k}\right)\mathbb{E}\left(h\mathbf{k}\right)^\top - \frac{1}{2}\mathbb{E}\left(h^2\mathbf{p}\right)\mathbb{E}\left(h^2\mathbf{p}\right)^\top.
\end{aligned} \tag{121}
$$

The $P \times P$ matrices $\mathcal{A}_0$ and $\mathcal{A}_1$ depend only on $\boldsymbol{\theta}$ and on the distribution of the moderators, and not on $N$ or $\sigma_A^2$. Diagonalising both matrices simultaneously makes the dependence of $\mathbb{V}\text{ar}(\widehat{\gamma}_1)$ on $N$ explicit.

**Theorem 10.** *Suppose that $\mathcal{A} = \mathcal{A}_0 + \mathcal{A}_1$ is positive definite. Let $b_1, \ldots, b_P$ and $\boldsymbol{q}_1, \ldots, \boldsymbol{q}_P$ solve the generalised symmetric eigenproblem*

$$
\mathcal{A}_1\boldsymbol{q}_k = b_k\mathcal{A}\boldsymbol{q}_k,
$$

*normalised such that $\boldsymbol{q}_k^\top\mathcal{A}\boldsymbol{q}_k = 1$ (and, hence, $\boldsymbol{q}_k^\top\mathcal{A}\boldsymbol{q}_l = 0$ for $k \neq l$), and let $a_k = 1 - b_k$. Moreover, let $q_k$ denote the element of $\boldsymbol{q}_k$ corresponding to $\gamma_1$. Then*

$$
\mathbb{V}ar(\widehat{\gamma}_1) \approx \sum_{k=1}^{P} \frac{q_k^2}{Na_k + N^2\sigma_A^2 b_k}. \tag{122}
$$

*Proof.* Let $\mathbf{T} = (\mathbf{q}_1, \ldots, \mathbf{q}_P)$. By construction, $\mathbf{T}^\top\mathcal{A}\mathbf{T} = \mathbf{I}$ and $\mathbf{T}^\top\mathcal{A}_1\mathbf{T} = \text{diag}(b_1, \ldots, b_P)$, such that $\mathbf{T}^\top\mathcal{A}_0\mathbf{T} = \text{diag}(a_1, \ldots, a_P)$. Hence, $\mathbf{T}^\top\mathcal{I}\mathbf{T} = \text{diag}(Na_1 + N^2\sigma_A^2 b_1, \ldots, Na_P + N^2\sigma_A^2 b_P)$, and $\mathcal{I}^{-1} = \mathbf{T}\,\text{diag}\left(\left(Na_1 + N^2\sigma_A^2 b_1\right)^{-1}, \ldots, \left(Na_P + N^2\sigma_A^2 b_P\right)^{-1}\right)\mathbf{T}^\top$. The diagonal element of this matrix corresponding to $\gamma_1$ is given by Equation 122. $\square$

In this equation, each index $k$ corresponds to a direction $\mathbf{q}_k$ in the parameter space. In this direction, $a_k$ is the information contributed per individual and $\sigma_A^2 b_k$ the information contributed per pair of individuals, while $q_k^2$ quantifies how much of $\mathbb{V}\text{ar}(\widehat{\gamma}_1)$ loads on this direction. A direction with $a_k = 0$ cannot be identified from the variances of individuals and is learned from pairs of individuals only. Its contribution therefore decays with $1/N^2$, whereas a direction with $a_k > 0$ decays with $1/N$. In general, $\mathcal{A}_1$ is not positive semidefinite, such that one or more $b_k$ may be negative. However, within the range of validity of (A3), all denominators in Equation 122 are positive and increasing in $N$.

**Required Sample Size.** Let $\lambda^* = \left(\Phi^{-1}(1 - \alpha/2) + \Phi^{-1}(1 - \beta)\right)^2$, which equals approximately 7.85 for a power of 80% at $\alpha = 0.05$. The required sample size $N^*$ solves

$$
\sum_{k=1}^{P} \frac{q_k^2}{N^* a_k + \left(N^*\right)^2 \sigma_A^2 b_k} = \frac{\gamma_1^2}{\lambda^*}. \tag{123}
$$

Within the range of validity of (A3), the left-hand side is strictly decreasing in $N^*$, such that Equation 123 has at most one solution in this range. If it exists, it is readily found by bisection on the interval $(0, 1/(4\sigma_A^2))$, after computing $\mathcal{A}_0$, $\mathcal{A}_1$, and the generalised eigendecomposition only once.

In the setting of Theorem 9 (i.e. a single moderator, $\eta_1 = 0$, and a standardised phenotype), substituting $u = 1/N^*$ turns Equation 123 into a quadratic equation in $u$, whose positive root yields

$$N^* = \frac{2\lambda^*/(h^2\sigma_A^2)}{-2\lambda^* h^2 + \sqrt{4\lambda^{*2}h^4 + 4\lambda^*\sigma_z^2\gamma_1^2/(h^2\sigma_A^2)}}. \tag{124}$$

For $\eta_1 \neq 0$, multiplying Equation 123 by $N^*$ and clearing the denominators yields a polynomial of degree five in $N^*\sigma_A^2$, for which no general solution in closed form exists. Hence, we solve Equation 123 numerically.

##### B.7.7 Comparison of theoretical and empirical variance

To assess the accuracy of the theoretical results, we compare the theoretical variance of $\widehat{\gamma}_1$ in the fully moderated model (Model 1) with the empirical and reported variance across the 1,000 replicates of Scenario A-D (Tables S3 and S4). Since the aim is to compare precision at the simulated parameter values, we evaluate the theoretical variance at the true values of $\boldsymbol{\theta}$ in each scenario, rather than at $\gamma_1 = 0$. We compute the theoretical variance in two ways: (i) we use the approximation in Equation 116, with $N = 8{,}000$, $\sigma_A^2$ computed from a GRM generated according to the simulation design (yielding $N\sigma_A^2 \approx 1.00$), and averages taken over the corresponding moderator values. (ii) We evaluate the exact information in Equation 111 for the same GRM and moderator values, including the REML projection for the fixed effects. In Simulation A, the approximation coincides with Equation 118. Note that $N\sigma_A^2 \approx 1$ violates (A3), so that convergence of the expansion in Lemma 7 is not guaranteed and the neglected higher-order terms need not be small. The comparison between (i) and (ii) therefore shows how well the approximation performs outside the range for which it was derived. The exact information in (ii) does not rely on (A3).

Table S5 reports the results in terms of standard errors (the square roots of the variances), to facilitate comparison with the results from Tables S3 and S4. The exact information reproduces the mean reported standard errors in all scenarios, and the empirical standard errors in Simulations A, B, and D up to Monte Carlo error (approximately 2% for 1,000 replicates). In Simulation C, the empirical standard error is approximately 7% larger than the exact value, which suggests that the asymptotic variance slightly understates the sampling variability of $\widehat{\gamma}_1$ in this scenario. Although (A3) is violated, the approximation in Equation 116 is within 10% of the empirical standard error in all scenarios. It exceeds the exact value in Simulations A-C and equals it in Simulation D, so that power calculations based on it tend to be slightly conservative in these settings.

Table S5: Theoretical and empirical standard errors of $\widehat{\gamma}_1$ in the fully moderated model (Model 1) in Scenario A-D ($N = S = 8{,}000$, $z_{i1} \sim \mathcal{U}(-3, 3)$). The theoretical standard errors are evaluated at the true parameter values, using the approximation in Equation 116 and the exact information in Equation 111, respectively, for a GRM and moderator values generated according to the simulation design. The empirical standard error (SE) is the standard deviation of the estimates across 1,000 replicates, and the mean reported standard error is the average of the standard errors obtained from the inverse of the average information matrix (Tables S3 and S4).

| | | | Theoretical SE | | Simulation | |
|---|---:|---:|:---:|:---:|:---:|:---:|
| Scenario | $\gamma_1$ | $\eta_1$ | Approximation | Exact | Empirical SE | Mean reported SE |
| A | 0 | 0 | 0.0117 | 0.0107 | 0.0107 | 0.0108 |
| B | -0.1581 | 0 | 0.0105 | 0.0099 | 0.0101 | 0.0100 |
| C | -0.1581 | -0.1936 | 0.0094 | 0.0087 | 0.0093 | 0.0087 |
| D | -0.1581 | 0.1936 | 0.0086 | 0.0086 | 0.0088 | 0.0087 |

### C Supplementary Empirical Results

#### C.1 Descriptive Statistics

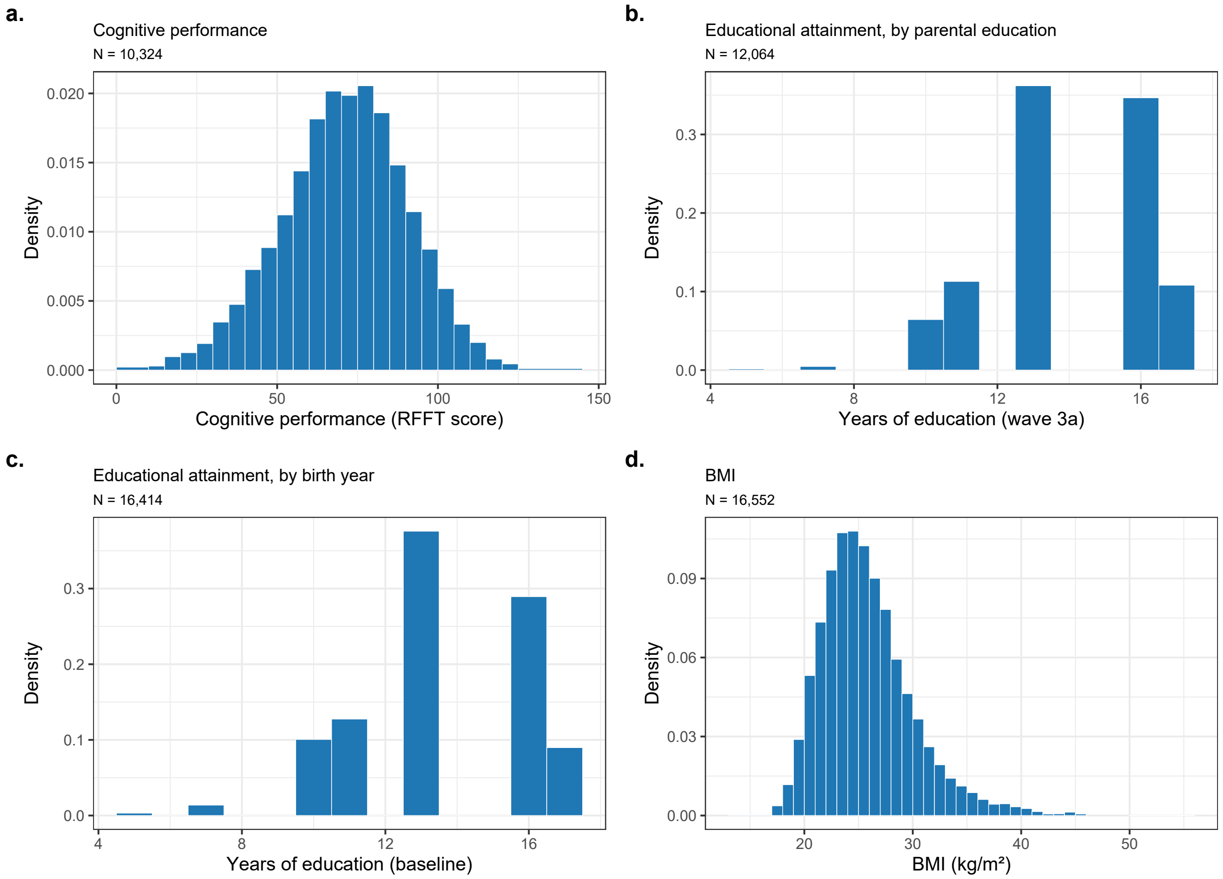



Figure S5: Distribution of the outcome in each application. In each estimation sample: **a**, cognitive performance (Ruff Figural Fluency Test, number of unique designs), **b**, years of education in the sample with parental education **c**, years of education in the sample with birth year, and **d**, body mass index (BMI)

.

Table S6: Descriptive statistics of the four estimation samples. Mean, standard deviation (in parentheses) and range (in brackets) of each variable; for binary variables, the percentage. Columns correspond to panels **a–d** of Figure 2 and Table 2 in the main text.

| | **a.**<br>Cognitive performance<br>by parental education | **b.**<br>EA by parental<br>education | **c.**<br>EA by<br>birth year | **d.**<br>BMI<br>by age |
| --- | --- | --- | --- | --- |
| $N$ | 10,324 | 12,064 | 16,414 | 16,552 |
| Cognitive performance (RFFT score) | 70.5 (19.8)<br>[0, 144] | – | – | – |
| Years of education | – | 14.0 (2.3)<br>[5, 17] | 13.6 (2.4)<br>[5, 17] | – |
| BMI ($kg/m^2$) | – | – | – | 25.8 (4.3)<br>[13.9, 55.9] |
| Parental years of education | 11.4 (2.5)<br>[5, 17] | 11.0 (2.6)<br>[5, 17] | – | – |
| Age (years) | 50.8 (9.3)<br>[24, 65] | 44.8 (11.9)<br>[17, 86] | – | 43.7 (12.7)<br>[18, 75] |
| Birth year | – | – | 1965.3 (11.9)<br>[1920, 1988] | – |
| Male (%) | 38.9 | 40.3 | 40.6 | 39.6 |
| Genotyped on the UGLI array (%) | 79.9 | 78.2 | 73.4 | 75.0 |

Notes: EA = educational attainment. Years of education is measured at wave 3a in **b** (other waves when missing) and at baseline in **c** (later waves when missing). Age is measured at the cognitive assessment (wave 3a) in **a** and at baseline in **b** and **d**. – = not part of that application.

#### C.2 Additional Results

Additional results in the order in which they are referred to or are discussed in the main text.

Table S7: Overall SNP heritability of the outcome in each empirical application. Estimates are obtained using the G×E-REML model with constant genetic and environmental variances (Model 4 in Table 1), using the same estimation sample, genomic relationship matrix, and covariates as in the corresponding fully moderated model reported in Table 2 in the main text.

| Application | $N$ | $h^2$ | SE |
| --- | --- | --- | --- |
| **a.** Cognitive performance | 10,324 | 0.148 | 0.034 |
| **b.** Educational attainment (by parental education) | 12,064 | 0.150 | 0.029 |
| **c.** Educational attainment (by birth year) | 16,414 | 0.191 | 0.022 |
| **d.** Body mass index | 16,552 | 0.246 | 0.022 |

Notes: $N$ = sample size; $h^2$ = SNP heritability; SE = standard error (delta method).

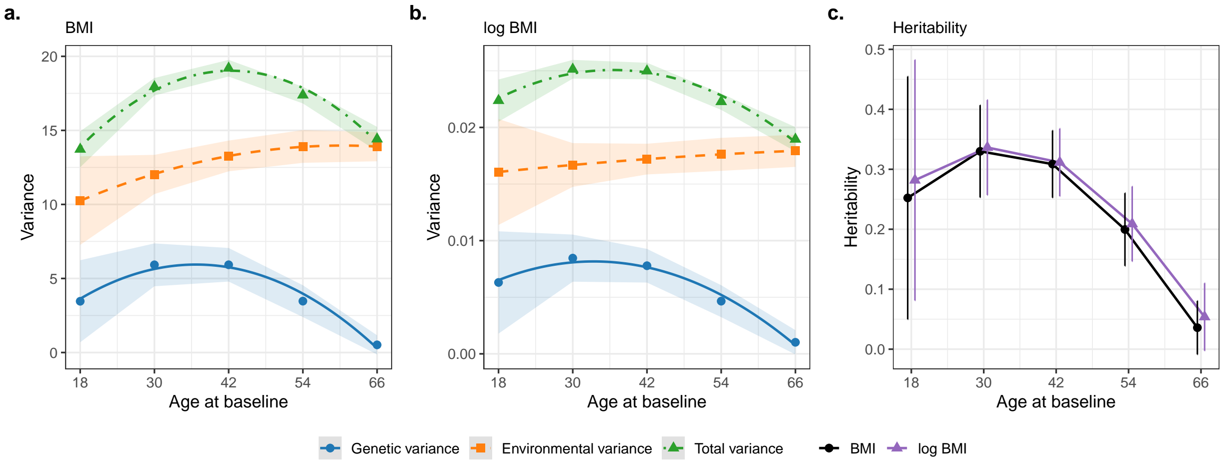



Figure S6: Results G×E-REML for BMI and the logarithm of BMI by age. Additive specification, with age and $(\text{age}-45)^2$ as moderators. **a**, Genetic, environmental and total phenotypic variance for BMI (Figure 2d of the main text). **b**, Genetic, environmental and total phenotypic variance for the logarithm of BMI. **c**, Heritability by age for BMI and log BMI, with 95% confidence intervals (delta method). $N = 16,552$.

.

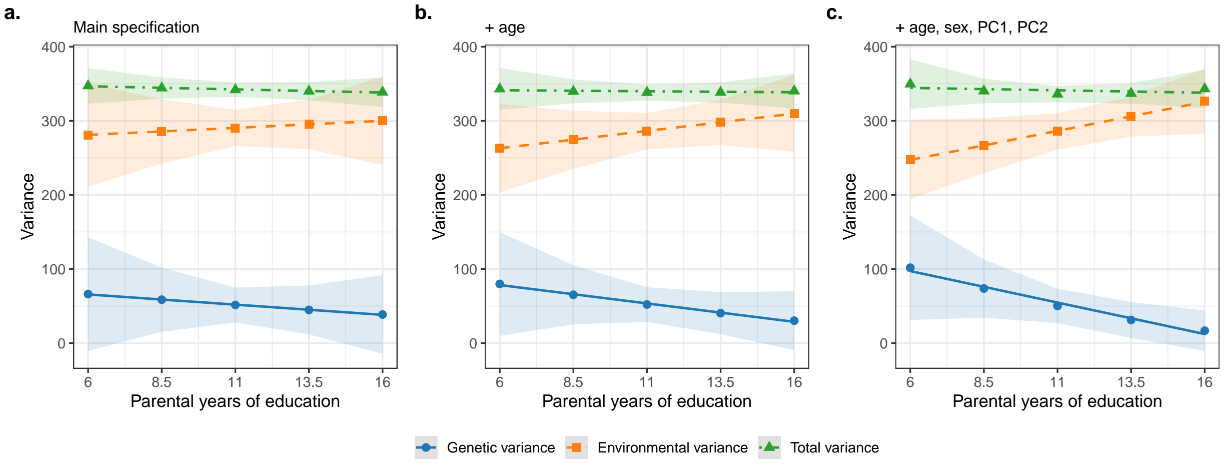


Figure S7: Cognitive performance by parental education: G×E-REML results with additional moderators. Genetic, environmental and total phenotypic variance across parental years of education under the additive specification. **a**, Main specification (Figure 2a of the main text), with parental education as the only moderator. **b**, Adding age at cognitive assessment as a moderator. **c**, Adding age, sex and the first two genetic principal components as moderators. Each additional moderator is held constant at its sample mean. $N = 10,324$ in all specifications.

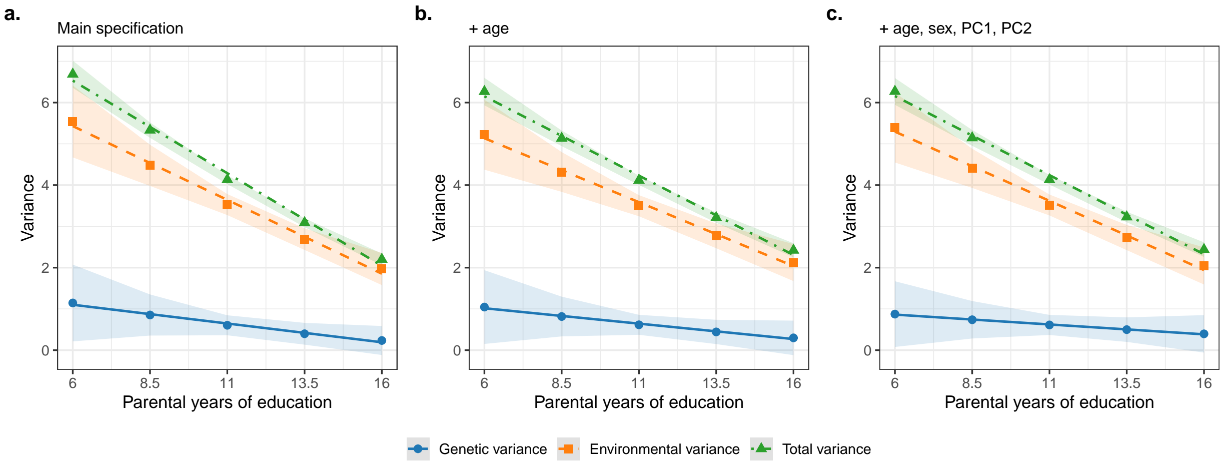


Figure S8: Educational attainment by parental education: G×E-REML results with additional moderators. Genetic, environmental and total phenotypic variance across parental years of education under the additive specification. **a**, Main specification (Figure 2b of the main text), with parental education as the only moderator. **b**, Adding age at cognitive assessment as a moderator. **c**, Adding age, sex and the first two genetic principal components as moderators. Each additional moderator is held constant at its sample mean. $N = 12,064$ in all specifications.

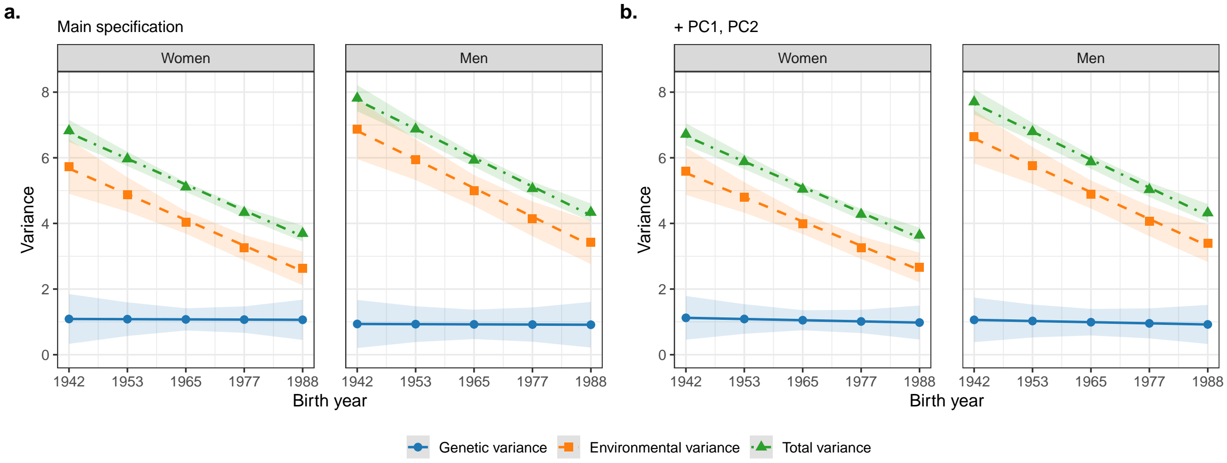


Figure S9: Educational attainment by birth year and sex: G×E-REML results with additional moderators. Genetic, environmental and total phenotypic variance across year of birth and sex under the additive specification. **a**, Main specification (Figure 2c of the main text), with year of birth and sex as the only moderators. **b**, Adding the first two genetic principal components as additional moderators. Each additional moderator is held constant at its sample mean. $N = 16{,}414$ in all specifications.

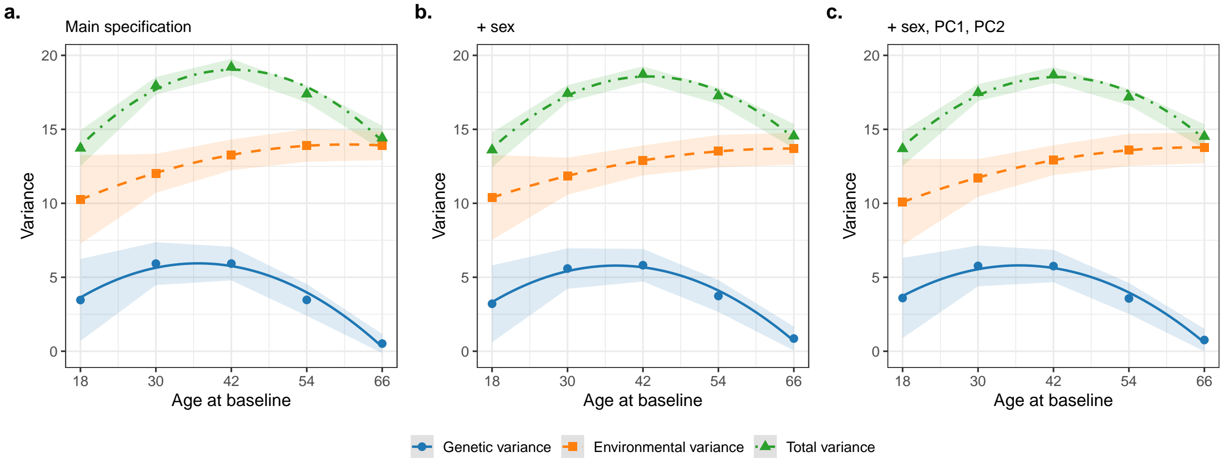


Figure S10: BMI by age: G×E-REML results with additional moderators. Genetic, environmental and total phenotypic variance across age under the additive specification. **a**, Main specification (Figure 2d of the main text), with age and $\text{age}^2$ as moderators. **b**, Adding sex as a moderator. **c**, Adding sex and the first two genetic principal components as moderators. Each additional moderator is held constant at its sample mean. $N = 16{,}552$ in all specifications.

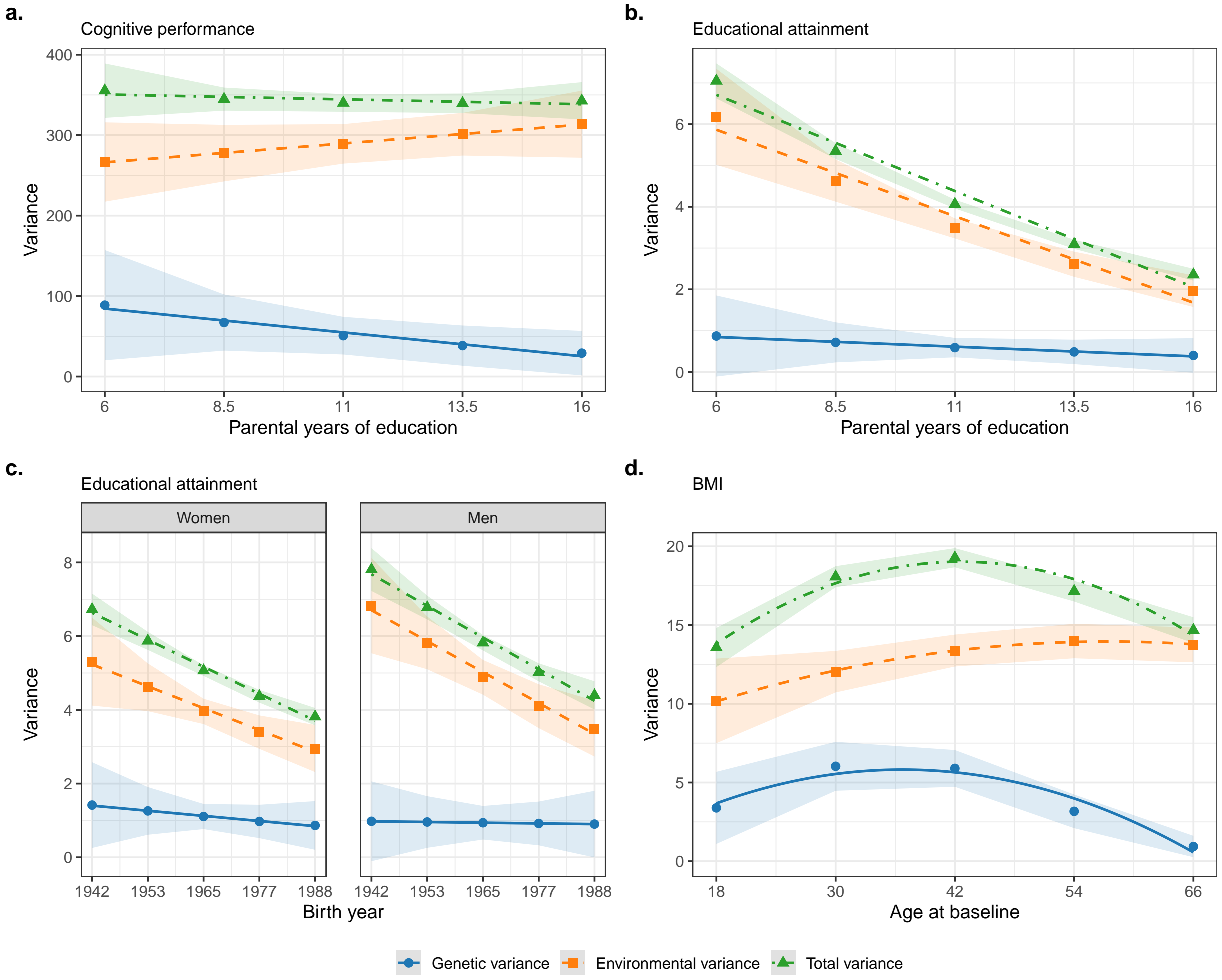


Figure S11: Genetic, environmental and total phenotypic variance across four applications of G×E-REML, multiplicative specification. **a**, cognitive performance by parental socioeconomic status (SES); **b**, educational attainment (EA) by parental SES; **c**, EA by year of birth and sex; and **d**, body mass index (BMI) by age, including both linear and quadratic age terms. Total phenotypic variance is the sum of the genetic and environmental variance components. Corresponding SNP-based heritability estimates are reported in Supplementary Table S8

.

Table S8: G×E-REML results for the four applications, multiplicative specification. Counterpart of Table 2 in the main text, with genetic and environmental variance modelled as $V_G = \exp(2\mathbf{z}'\boldsymbol{\gamma})$ and $V_E = \exp(2\mathbf{z}'\boldsymbol{\eta})$, so $\gamma$ and $\eta$ act on the logarithm of the genetic and environmental standard deviation. Panels correspond to those in Supplementary Figure S11. *Moderation*: coefficients of each standardized moderator, standard errors in parentheses. $h^2$ (SE): heritability at the stated moderator values (other moderators at their mean) with delta-method standard error. In **c**, heritability is shown for women and men separately. *LRT*: likelihood-ratio tests of the fully moderated model (Model 1 in Table 1) against constant genetic variance (Model 2), constant environmental variance (Model 3), no moderation (Model 4, standard GREML) and equal heritability (Model 5).

| **a.** Cognitive performance | | | **b.** Educational attainment | | |
|---|---|---|---|---|---|
| *Moderation* | $\gamma$ *(SE)* | $\eta$ *(SE)* | *Moderation* | $\gamma$ *(SE)* | $\eta$ *(SE)* |
| Parental education | −0.140 | 0.020 | Parental education | −0.102 | −0.150 |
| | (0.094) | (0.018) | | (0.135) | (0.024) |
| $h^2$ *(SE) by parental education* | | | $h^2$ *(SE) by parental education* | | |
| 6 | 0.250 (0.090) | | 6 | 0.123 (0.072) | |
| 8.5 | 0.195 (0.051) | | 8.5 | 0.134 (0.046) | |
| 11 | 0.149 (0.035) | | 11 | 0.145 (0.029) | |
| 13.5 | 0.113 (0.037) | | 13.5 | 0.157 (0.049) | |
| 16 | 0.085 (0.042) | | 16 | 0.169 (0.089) | |
| *LRT* | $\chi^2$ (df) | $P$ | *LRT* | $\chi^2$ (df) | $P$ |
| Constant $V_G$ | 0.36 (1) | 0.549 | Constant $V_G$ | 7.21 (1) | 0.007 |
| Constant $V_E$ | 0.33 (1) | 0.564 | Constant $V_E$ | 121.63 (1) | <0.001 |
| No moderation | 0.53 (2) | 0.768 | No moderation | 429.11 (2) | <0.001 |
| Equal $h^2$ | 0.36 (1) | 0.551 | Equal $h^2$ | −1.43 (1) | 1.000 |
| $N$ | 10,324 | | $N$ | 12,064 | |
| **c.** Educational attainment | | | **d.** BMI | | |
| *Moderation* | $\gamma$ *(SE)* | $\eta$ *(SE)* | *Moderation* | $\gamma$ *(SE)* | $\eta$ *(SE)* |
| Birth year | −0.064 | −0.076 | Age | 0.935 | 0.153 |
| | (0.096) | (0.027) | | (0.280) | (0.090) |
| Male | −0.041 | 0.052 | $Age^2$ | −1.188 | −0.122 |
| | (0.081) | (0.018) | | (0.292) | (0.081) |
| Birth year × male | 0.035 | −0.007 | | | |
| | (0.103) | (0.023) | | | |
| $h^2$ *(SE) by birth year* | | | $h^2$ *(SE) by age* | | |
| | *Women* | *Men* | 18 | 0.250 (0.088) | |
| 1942 | 0.211 (0.088) | 0.125 (0.072) | 30 | 0.334 (0.041) | |
| 1953 | 0.214 (0.056) | 0.141 (0.052) | 42 | 0.306 (0.029) | |
| 1965 | 0.218 (0.034) | 0.161 (0.040) | 54 | 0.185 (0.031) | |
| 1977 | 0.223 (0.052) | 0.183 (0.060) | 66 | 0.064 (0.024) | |
| 1988 | 0.227 (0.087) | 0.205 (0.100) | | | |
| *LRT* | $\chi^2$ (df) | $P$ | *LRT* | $\chi^2$ (df) | $P$ |
| Constant $V_G$ | 0.70 (3) | 0.872 | Constant $V_G$ | 21.59 (2) | <0.001 |
| Constant $V_E$ | 37.01 (3) | <0.001 | Constant $V_E$ | 6.49 (2) | 0.039 |
| No moderation | 237.27 (6) | <0.001 | No moderation | 86.50 (4) | <0.001 |
| Equal $h^2$ | 1.12 (3) | 0.771 | Equal $h^2$ | 17.52 (2) | <0.001 |
| $N$ | 16,414 | | $N$ | 16,552 | |

Notes: SE = standard error; LRT = likelihood-ratio test; df = degrees of freedom; $N$ = sample size.

Table S9: REML log-likelihood of the five G×E-REML models in each application, under the additive and the multiplicative specification. Main specification of each application (Table 2 of the main text and Supplementary Table S8); models numbered as in Table 1 of the main text.

| | | $\log(L)$ | |
|---|---|---|---|
| Model | $k$ | Additive | Multiplicative |
| **a.** Cognitive performance, by parental education | | | |
| Model 1: Fully moderated | 4 | −44,685.34 | −44,685.17 |
| Model 2: Constant $V_G$ | 3 | −44,685.35 | −44,685.35 |
| Model 3: Constant $V_E$ | 3 | −44,685.34 | −44,685.34 |
| Model 4: No moderation | 2 | −44,685.43 | −44,685.43 |
| Model 5: Equal heritability | 3 | −44,685.35 | −44,685.35 |
| $N$ | | 10,324 | |
| **b.** Educational attainment, by parental education | | | |
| Model 1: Fully moderated | 4 | −25,510.33 | −25,519.20 |
| Model 2: Constant $V_G$ | 3 | −25,513.40 | −25,522.80 |
| Model 3: Constant $V_E$ | 3 | −25,554.61 | −25,580.02 |
| Model 4: No moderation | 2 | −25,733.76 | −25,733.76 |
| Model 5: Equal heritability | 3 | −25,511.16 | −25,518.49[†] |
| $N$ | | 12,064 | |
| **c.** Educational attainment, by birth year and sex | | | |
| Model 1: Fully moderated | 8 | −36,944.88 | −36,945.14 |
| Model 2: Constant $V_G$ | 5 | −36,945.19 | −36,945.49 |
| Model 3: Constant $V_E$ | 5 | −36,958.75 | −36,963.64 |
| Model 4: No moderation | 2 | −37,063.77 | −37,063.77 |
| Model 5: Equal heritability | 5 | −36,945.51 | −36,945.70 |
| $N$ | | 16,414 | |
| **d.** Body mass index, by age | | | |
| Model 1: Fully moderated | 6 | −47,097.41 | −47,097.64 |
| Model 2: Constant $V_G$ | 4 | −47,108.89 | −47,108.44 |
| Model 3: Constant $V_E$ | 4 | −47,100.65 | −47,100.89 |
| Model 4: No moderation | 2 | −47,140.89 | −47,140.89 |
| Model 5: Equal heritability | 4 | −47,106.86 | −47,106.40 |
| $N$ | | 16,552 | |

Notes: $\log(L)$ = total restricted (REML) log-likelihood; $k$ = number of free variance parameters. Models 2 and 5 are nested within Model 1 and should therefore yield likelihood values no greater than that of Model 1. Exceptions to this ordering ([†]) may arise from the numerical optimization procedure.
